# Heartbeat-evoked activity in primary and higher-order thalamic nuclei in awake macaques

**DOI:** 10.64898/2026.12.14.773259

**Authors:** Shamim Sasani Ghamsari, Lukas Schneider, Kristin Kaduk, Liubov N. Vasileva, Mathias Bähr, Igor Kagan, Melanie Wilke

## Abstract

Heartbeat-evoked potentials (HEPs) and heartbeat-locked single-neuron responses have been proposed to link cardiac activity to cognitive, perceptual and emotional processing. In humans, HEPs have been reported across cortical and subcortical regions of the central autonomic network (CAN), including insula, cingulate, medial prefrontal cortex and amygdala. In the thalamus, heartbeat-related responses have been described in the primary somatosensory ventral posterior nucleus (VP) and motor thalamus, whereas the higher-order dorsal pulvinar (dPul) and mediodorsal thalamus (MD) remain little studied despite strong CAN connections. Using MRI-targeted multielectrode recordings, we measured multiunit activity (MUA) and local field potentials (LFPs) in VP, dPul and MD of two awake macaques during task and rest. HEPs were prevalent in all three nuclei and most often biphasic: an LFP negativity peaking ∼90–100 ms after the R-peak was followed by a positivity at ∼170–190 ms. Heartbeat-evoked MUA, typically an increase 100–200 ms after the R-peak, was present in all nuclei but was more prevalent in VP than in dPul and MD in one animal. VP did not consistently precede the higher-order nuclei. Heartbeat-locked power changes spanned theta to high-gamma frequencies, and LFP phase locking was strongest at lower frequencies. In dPul and MD, sites with stronger phase locking often showed larger power increases. The relative timing and frequency profile of these effects largely match human EEG and intracranial recordings. Heartbeat-evoked activity in all three nuclei shows that cardiac signals are present at multiple thalamic levels and suggests a contribution of higher-order thalamic nuclei to heart–brain interactions.

## Introduction

The brain continuously monitors signals arising from the body, including the heart. These interoceptive processes are important for survival: they support the anticipation and regulation of bodily needs and thereby shape attention, perception and behaviour (Engelen *et al*., 2023). Dysregulated heart–brain coupling is clinically relevant and has been linked to cardiovascular, neurocognitive and psychiatric disorders, pointing to a shared neuro-cardiac axis (Buckley & Shivkumar, 2016; Scheitz *et al*., 2018; Winbo & Paterson, 2020; Villringer *et al*., 2025), and biomarkers derived from this coupling could support diagnosis and development of treatments for autonomic and affective disorders (Villringer *et al*., 2025). However, it remains unclear how cardiac signals propagate through neural circuits and how heart–brain coupling is expressed in local neuronal activity and population rhythms, particularly in higher-order thalamic nuclei such as mediodorsal thalamus or pulvinar (but see (Simor *et al*., 2025) for anterior thalamus). Heart and brain communicate through neural, mechanical and biochemical pathways (Valenza *et al*., 2025). Electrophysiologically, heart–brain coupling is commonly probed by time-locking neural signals to the electrocardiogram R-peak to derive heartbeat-evoked potentials (HEPs) (Park *et al*., 2018). In humans, HEPs are typically measured with scalp EEG or MEG (Schandry *et al*., 1986; Gray *et al*., 2007; Babo-Rebelo *et al*., 2016; Coll *et al*., 2021). HEP amplitudes typically increase during interoceptive tasks such as heartbeat counting (Montoya *et al*., 1993; Petzschner *et al*., 2019; Coll *et al*., 2021) and have been shown to predict detection of weak visual (Park *et al*., 2014) and somatosensory stimuli (Al *et al*., 2020). HEP amplitudes are also modulated by individual traits and sleep states (Giusti *et al*., 2024; Simor *et al*., 2025). HEPs have also been shown to be altered in atrial fibrillation and several psychiatric disorders such as depression and anxiety disorders (Terhaar *et al*., 2012; Coll *et al*., 2021; Kumral *et al*., 2022).

Intracranial recordings in epilepsy patients showed heartbeat-evoked activity in somatosensory cortex (Kern *et al*., 2013), insula/operculum and amygdala (Park *et al*., 2018), and across insula, amygdala, anterior cingulate cortex and thalamus (Wang *et al*., 2025). Inter-trial phase coherence (ITPC) increased in the θ band (4–7 Hz) 100–250 ms after the R-peak without a detectable increase in spectral power, which was interpreted as phase resetting of ongoing activity by the heartbeat (Park *et al*., 2018). Many of these regions belong to the central autonomic network (CAN), a distributed brainstem, limbic and cortical network that regulates sympathetic and parasympathetic function (Palma & Benarroch, 2014; Engelen *et al*., 2023; Valenza *et al*., 2025).

Definitions of the CAN vary, but insula and cingulate cortex are consistently considered core regions. Broader definitions further include the medial prefrontal cortex, amygdala, hypothalamus, periaqueductal grey, parabrachial complex, nucleus of the tractus solitarius (NTS), ventrolateral medulla and thalamus (Benarroch, 1993; Palma & Benarroch, 2014). fMRI meta-analyses defining the CAN by responses to autonomic challenges extend it to the ventromedial prefrontal cortex, mediodorsal thalamus and hippocampal formation, whereas a conservative meta-analysis converged only on the anterior insula and midcingulate cortex (Ferraro et al., 2022).

The thalamus has rarely been a focus of heart–brain research with electrophysiological recordings, yet it processes interoceptive and cardiovascular information from ascending pathways and relays it to insular cortex (Saper, 2002; Craig, 2002), and fMRI studies show thalamic activation during autonomic challenges (Critchley *et al*., 2000; Napadow *et al*., 2008; Beissner *et al*., 2013). The ventral posterior nucleus (VP), a primary thalamic somatosensory relay, is a well-studied thalamic nucleus in the heart–brain context. Its parvicellular part (VPLpc) receives visceral input via the parabrachial nucleus and projects to the insular cortex in rats (Cechetto & Saper, 1987). Some VP neurons fire in synchrony with the vascular pulse in humans (Oppenheimer *et al*., 1998), encode RR-interval variability in cats (Massimini *et al*., 2000), and in recent human microelectrode recordings ∼17% of neurons in the ventrocaudal nucleus (Vc, the human homologue of VP) were modulated by the cardiac cycle (De Falco *et al*., 2024). In addition, Vc stimulation in humans can evoke visceral and cardiac-related sensations (Lenz *et al*., 1995).

Apart from VP, two higher-order thalamic nuclei, the mediodorsal thalamus (MD) and the dorsal pulvinar (dPul), are strongly interconnected with several CAN regions including the insula and cingulate cortex (Mufson & Mesulam, 1984; Giguere & Goldman-Rakic, 1988; Pergola *et al*., 2018). MD supports working memory, cognitive flexibility, emotional regulation and value-based decision-making (Mitchell, 2015; Pergola *et al*., 2018). Perturbation studies in animals strongly implicate MD in cardiac control: disinhibition raises heart rate and blood pressure in rats (Stotz-Potter & Benarroch, 1998), and cytotoxic lesions or microstimulation of MD altered heart rate and blood pressure in macaques (Méndez *et al*., 2023). The dorsal pulvinar, in particular its medial portion, has dense reciprocal connections with the amygdala, insula, cingulate and medial prefrontal cortex (Mufson & Mesulam, 1984; Romanski *et al*., 1997; Homman-Ludiye *et al*., 2020; Kagan *et al*., 2021). Lesion studies in humans and monkeys have shown that the dorsal pulvinar is critical for emotional processing (Arend *et al*., 2015), visual attention (Petersen *et al*., 1987; Halassa & Kastner, 2017), spatial decision-making (Wilke *et al*., 2013; Dominguez-Vargas *et al*., 2017; Kaduk *et al*., 2024) and visuomotor behaviour (Wilke *et al*., 2010, 2018; Schneider *et al*., 2023). fMRI studies in humans have shown that pulvinar activation accompanies autonomic arousal (Beissner *et al*., 2013; Barber *et al*., 2020). Yet cardiac-locked neuronal activity has not been reported in the pulvinar or MD in either humans or non-human primates.

Macaque monkeys are well suited to address this gap: their autonomic, sensory and cognitive systems closely resemble those of humans, and they have interoceptive access to their heartbeat (Charbonneau *et al*., 2022). In addition, primate interoceptive circuitry, including the insula and higher-order thalamic nuclei such as the dorsal pulvinar, differs substantially from that of rodents (Craig, 2002; Charbonneau *et al*., 2026). Human intracranial thalamic data are constrained by clinical electrode placement and rarely permit rest–task comparisons (Oppenheimer *et al*., 1998; De Falco *et al*., 2024). Recordings of local field potentials (LFPs) and spiking activity from MD and the dorsal pulvinar, a comparison between rest and task, and a combined analysis of heartbeat-evoked spiking and LFPs are therefore lacking. Here we analysed high-frequency multiunit activity (MUA), reflecting local population spiking (Stark & Abeles, 2007; Belitski *et al*., 2008; Burns *et al*., 2010), together with LFPs, using targeted multielectrode recordings in awake macaques. We compared heartbeat-evoked activity in three thalamic nuclei (VP, MD and dPul) during rest and task to assess (1) the prevalence of heartbeat-evoked activity, (2) the dominant frequency bands and temporal dynamics, and (3) potential differences between task and rest.

## Methods

### Ethical approval

All experimental procedures complied with the ARRIVE guidelines (https://arriveguidelines.org) and were conducted in accordance with the European Directive 2010/63/EU, the corresponding German law governing animal welfare, and German Primate Center institutional guidelines. The procedures were approved by the responsible government agency (“Niedersaechsisches Landesamt fuer Verbraucherschutz und Lebensmittelsicherheit” (LAVES), Oldenburg, Germany; permit 3392-42502-04-13/1100). The animals were pair- or group-housed in facilities of the German Primate Center in accordance with all applicable German and European regulations. The facility provides the animals with an enriched environment, including a multitude of toys and wooden structures, natural as well as artificial light and access to outdoor space, exceeding the size requirements of European regulations, and a rich diet including primate biscuits, fruit, and vegetables. On training and recording days, a fluid regulation schedule was implemented.

### Animal preparation

Two adult male rhesus monkeys (*Macaca mulatta*), weighing 9.5 and 10.6 kg, were used (monkeys Bacchus, B, and Magnus, M). In an initial surgery, monkeys were implanted with a magnetic resonance imaging (MRI) compatible polyetheretherketone (PEEK) headpost embedded in a bone cement headcap (Palacos with Gentamicin, BioMet, USA) anchored by ceramic screws (Rogue Research, Canada), under general anaesthesia and aseptic conditions. MR-visible markers were embedded in the headcap to aid the planning of the chamber in stereotaxic space with the MR-guided stereotaxic navigation software Planner (https://github.com/shayo/Planner) (Ohayon & Tsao, 2012). A separate surgery was performed to implant PEEK MRI-compatible chambers (inside diameter 22 mm) allowing access to the dorsal pulvinar (dPul), the mediodorsal thalamus (MD) and the ventral posterior nucleus (VP), in both hemispheres. After confirming the chamber positioning with a post-surgical MRI, a partial craniotomy was made inside the chamber. The exposed dura was covered with a silicone elastomer (Kwik-sil, World Precision Instruments, USA) to reduce granulation tissue growth and dura thickening.

### Magnetic resonance imaging

Monkeys were scanned in a 3T MRI scanner (Siemens Magnetom Prisma). Full-head T1-weighted scans (3D magnetization-prepared rapid gradient-echo, MPRAGE, 0.5 mm isotropic) were acquired before and after chamber implantation during anaesthesia. We either used a built-in gradient body transmit coil and custom single loop receive coil, or a custom single loop transmit and 4-channel receive coil (Windmiller Kolster Scientific, USA).

In addition to pre- and post-implantation scans, similar T1-weighted scans as well as T2-weighted (rapid acquisition with relaxation enhancement, RARE, 0.25 mm in plane, 1 mm slice thickness) scans were periodically acquired during the course of experiments. T1- and T2-weighted scans were co-registered and transformed into “chamber normal” (aligned to the chamber vertical axis) and to anterior commissure – posterior commissure (AC-PC) space for electrode targeting and visualization. These images were acquired with the chamber and the grid filled with gadolinium (Magnevist, Bayer, Germany)/saline solution (proportion 1:200), with tungsten rods inserted in predefined grid locations, for alignment purposes. The trajectory of the electrode penetration and the recording depth were visualized utilizing platinum-iridium electrodes (FHC Inc., USA, 100 mm length, 125 μm thick platinum-iridium core, with an initial 2 cm glass coating, a total thickness of 230 μm including the polyimide tubing coating, UEPLEFSS (UEIK1), (Kagan *et al*., 2021)). These electrodes were advanced through the corresponding grid hole using an MRI-compatible, custom-made plastic XYZ manipulator drive (see (Schneider *et al*., 2020, 2023) for details).

### Behavioural paradigms

Monkeys were seated in individually adjustable primate chairs (**Figure 1A**), in a darkened room, head-fixed 30 cm from a 27” LED screen (60 Hz refresh rate, model HN274H, Acer Inc. USA). Eye position was tracked at 220 Hz using an infrared eye tracker (MCU02 ViewPoint, Arrington Research Inc. USA). A MATLAB-based task controller (https://github.com/dagdpz/monkeypsych, MATLAB version R2012b, The MathWorks, Inc., USA) and the Psychophysics Toolbox were used to control the task and the stimulus presentation.

**Figure 1.**
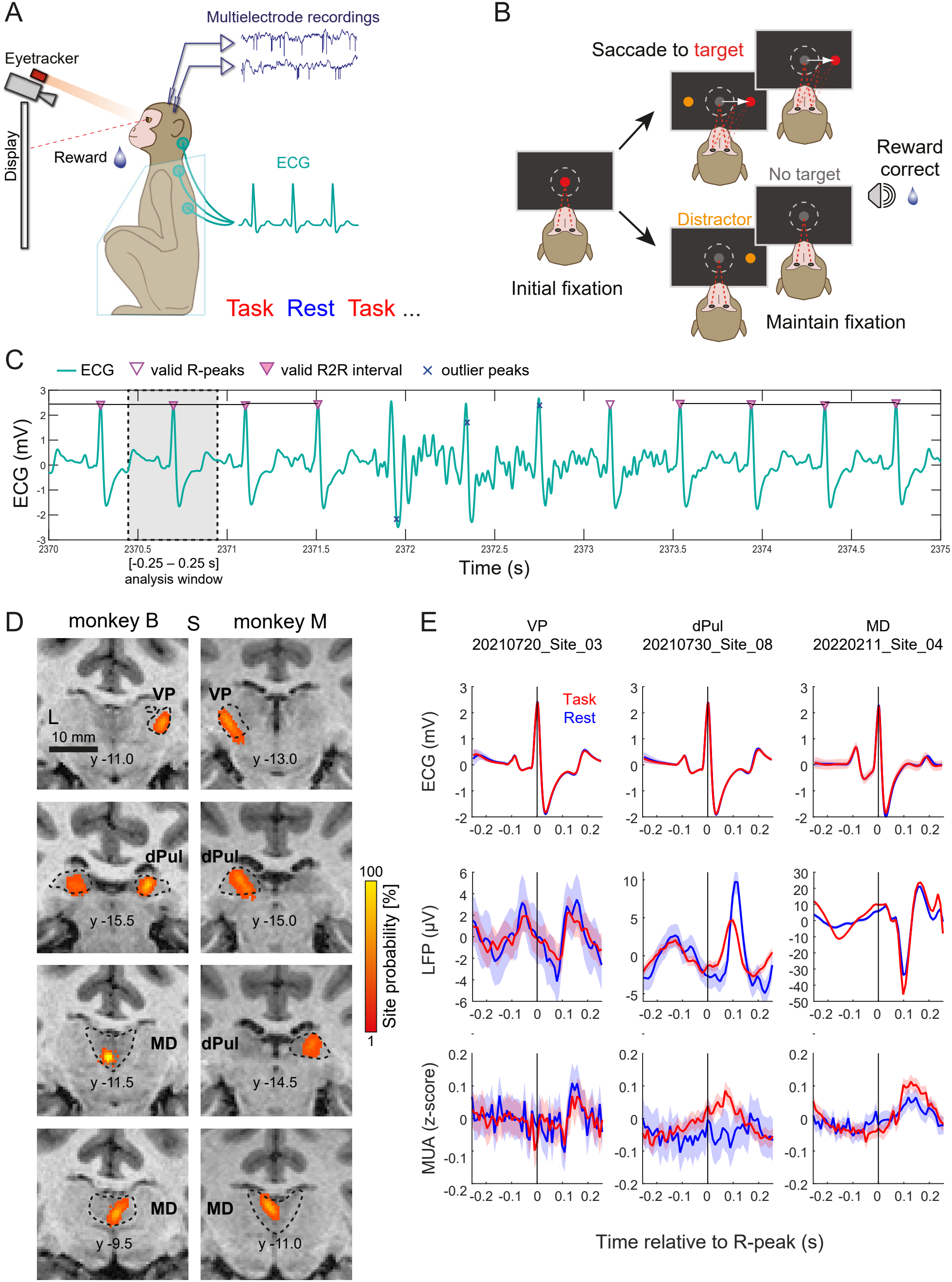
Experimental design. (A) Monkeys were seated in a primate chair in front of a display. A session consisted of interleaved Task and idle Rest condition blocks. Neurophysiological data were recorded simultaneously with ECG and behavioural data. (B) Behavioural paradigms. (C) R-peak detection procedure from the ECG signal in one example session. The shaded box shows the 0.5 s analysis window around R-peaks. (D) Recording site density in example coronal MRI sections through the centre of VP, dPul and MD recording regions in monkey B (left column) and monkey M (right column), in the anterior commissure – posterior commissure (AC-PC) space. Colour shows the percentage of that nucleus’s recording sites at each location (100% = all sites); dashed lines outline the nuclei borders (Methods). Each section is labelled with its anterior–posterior position (*y*, mm) relative to the anterior commissure. L, left hemisphere; S, superior. Scale bar, 10 mm. See **Figure A1** for all recording sites, in chamber-normal coordinates. (E) Example average ECG and single site LFP and MUA for each nucleus in monkey B. Shaded areas depict 95% confidence intervals across R-peaks and correspondingly triggered signals. The ECG was very similar in the two conditions, so the curves largely overlap.

Each recording session consisted of several, mostly interleaved, blocks with different levels of behavioural engagement. In the “Task” blocks, monkeys performed oculomotor tasks; in the “Rest” blocks, they rested in the chair without any task or stimulus presentation. Task blocks lasted 15–70 minutes, depending on the animal’s performance and motivation, while Rest blocks lasted ∼10 minutes each.

All tasks started with a central eye fixation (**Figure 1B**). Monkey B performed a perceptual decision task that involved discrimination of a red target from yellow (easy) or orange (difficult) distractors. The monkey was rewarded for making a saccade to the target and for ignoring the distractors by staying at the central fixation point. Task details are provided in a previous publication (Kaduk *et al*., 2024). Monkey M performed a simpler version of a target detection task where he was rewarded for making a saccade to a target when it was present (50% of trials) or for staying at the fixation when the target was not shown (50% of trials), or an instructed visually guided saccade task with a similar timing (Dominguez-Vargas *et al*., 2017).

Apart from a control analysis of responses to the onset of the peripheral visual stimulus (“cue”; Figures A13 and A14), task details were disregarded. The relevant comparison is between two behavioural states: task engagement (“Task”) and idling (“Rest”).

### Electrocardiogram recording

The electrocardiogram (ECG) was recorded in all sessions. Monkeys were accustomed to the placing of surface electrodes (Ag/AgCl Technomed, Germany) with positive reinforcement training. Skin areas of the subsequent electrode placement were shaved and wiped dry before three electrodes were attached to the monkey’s back below the scapula on both sides (active leads) and on the back of the head below the headcap implant on the right side (reference). The exact position of these electrodes was individually adjusted for each monkey to record a stable signal with a full QRS-complex of the ECG activity (**Figure 1C**). ECG was amplified (×2000 gain) and hardware filtered (2.2 Hz high-pass and anti-aliasing 1^st^ order 7.5 kHz low-pass filter; 3 dB corner) using a RA4 PA Medusa preamplifier (×100 gain) and RA4LI headstage (×20 gain; Tucker-Davis Technologies, USA) and stored on the hard drive (16-bit resolution at 2034.5 Hz, later resampled to 1017.25 Hz), together with the behavioural and timing data streams.

### Neuronal recordings

For monkey B, neuronal activity was recorded in 34 sessions with up to five individually movable single platinum-tungsten (95%-5%) quartz glass-insulated electrodes with impedance in the range 1–3 MΩ, using a chamber-mounted 5-channel Mini-Matrix microdrive (Thomas Recording, Germany). Single custom-made stainless steel guide tubes (27 gauge), made from Spinocan spinal needle (B. Braun Melsungen AG, Germany) filled with silicone oil (Thomas Recording), with a metal funnel attached to the microdrive nozzle were used to protect electrodes during grid insertion and dura penetration. A reference tungsten rod or a silver wire was placed in the chamber filled with saline, and was connected to the chassis of the drive.

For monkey M, for 3 sessions (28 sites), the same recording configuration was used. In the remaining 22 sessions (744 sites), 16-channel or 32-channel linear V/S-probes (Plexon, USA) were used, mounted on a Motorized Electrode Manipulator (MEM, Thomas Recording). Single stainless steel guide tubes (27-gauge thin wall, Thomas Recording), filled with silicone oil (Thomas Recording), were used to protect the probes during grid insertion and dura penetration. The probes were connected to the preamp using ZCA-OMN adapters and ZC32 ZIF-clip headstages (Tucker-Davis Technologies).

Neuronal signals were amplified (PZ2 preamp, Tucker-Davis Technologies), digitized at 24.414 kHz and 16-bit resolution, and sent via fibre optics to an RZ2 BioAmp Processor (Tucker-Davis Technologies) for display and storage on a hard drive as broadband data together with behavioural and timing data streams.

### Reconstruction of recording site locations

In monkey B, 224 recording sites were analysed: 144 in dPul, 62 in MD, and 18 in VP. In monkey M, 772 recording sites were analysed: 438 in dPul, 154 in MD, and 180 in VP (**Table 1**, **Figure 1D**, **Figure A1**). In monkey B, the distance between recorded sites in a session varied up to 2.5 mm; in monkey M with the linear probe recordings, the distance between adjacent sites was 0.1 or 0.2 mm, and the maximum distance between sites in a session was 6.2 mm.

**Table 1.** Recording sessions and sites. In many sessions, two nuclei were recorded simultaneously; the sum of sessions per nucleus therefore exceeds the total of 34 sessions in monkey B and 25 in monkey M. L, left hemisphere; R, right hemisphere.

| **Monkey** | **Nucleus** | **N sessions per nucleus** | **Total number of sites** |
|---|---|---|---|
| B | VP_R | 6 | 18 |
|  | dPul_L | 22 | 116 |
|  | dPul_R | 8 | 28 |
|  | MD_L | 1 | 6 |
|  | MD_R | 9 | 56 |
| M | VP_L | 11 | 180 |
|  | dPul_L | 6 | 127 |
|  | dPul_R | 17 | 311 |
|  | MD_L | 5 | 154 |

For nuclei outlines we utilized the SARM atlas in NMT v2 template space (Hartig *et al*., 2021; Jung *et al*., 2021). As compared to the AC-PC space with the anterior commissure (AC) as an origin, NMT v2 is in a stereotaxic space, with the origin at the intersection of the midsagittal plane and the interaural line. We used the approach described in AFNI’s MACAQUE_DEMO that uses @animal_warper to nonlinearly coregister each animal’s skull-stripped T1-weighted volume (0.5 mm resolution) in the individual AC-PC space to the symmetric NMT template. Using resulting forward and inverse warps, the SARM atlas was transformed to the individual AC-PC space and exported to BrainVoyager VOI format (volume-of-interest) for visualization (Kagan *et al*., 2021). For each recording site, a sphere (radius 0.5 mm) was created around the estimated 3D position and a probability map across all recording sites for this nucleus (separately for the left and the right hemisphere, when both were recorded) was created by transforming the VOI format into BrainVoyager VMP format (0.5 mm resolution volume maps). The resulting probability maps were then transformed into individual AC-PC space and overlaid onto the high-resolution, full-brain T1-weighted anatomical image of each monkey, together with SARM atlas outlines. The VP encompasses VPL-VPM, VPI and VPMpc. The anterior pulvinar, the medial pulvinar and the dorsal part of the lateral pulvinar constitute the dorsal pulvinar (dPul); the majority of our recording sites in the dPul were in the anterior and the medial pulvinar. The MD encompasses the single MD label in the SARM atlas.

### Data processing

#### ECG preprocessing and R-peak detection

Custom scripts for automatic ECG preprocessing and ECG R-peak detection were written in MATLAB. Parameters for ECG preprocessing and outlier rejection were adjusted individually for each monkey to allow optimal detection of R-peaks and removal of outliers due to motion-induced artefacts. The hardware filtered ECG signal (see section Electrocardiogram recording) was decomposed within 1–12 Hz with the continuous wavelet transform to obtain the signal energy profile. R-peaks were detected taking into account thresholds for inter-peak time and peak height in the signal energy profile. Events with outlier peak amplitudes reflecting excessive noise due to motion were removed. Furthermore, inter-beat (R–R) intervals that deviated strongly from the modal R–R interval of a block, identified with a Hampel filter (threshold on the median absolute deviation, MAD), were excluded from the analysis (**Figure 1C**).

#### Multiunit activity (MUA)

To extract multiunit activity (MUA) from the broadband electrophysiological recordings, we followed a signal processing pipeline adapted from standard approaches to high-frequency spiking-related signal estimation (Stark & Abeles, 2007). First, the broadband signal was zero-phase bandpass filtered between 300 and 6000 Hz using a 3rd order Butterworth filter via forward and reverse filtering. This step isolates high-frequency components typically associated with population spiking activity. To reduce the influence of extreme amplitude artefacts, the signal was clipped at the channel-wise mean ±2 standard deviations. Then we computed the root-mean-square (RMS) of the filtered and clipped signal to estimate its instantaneous effective amplitude. The alternating signal was squared, smoothed using a zero-phase low-pass filter with cutoff frequency at 100 Hz, and downsampled from the original sampling rate (24.414 kHz) by segmenting the signal into non-overlapping windows of 48 samples and computing the mean within each window. Only after averaging, the square root of the downsampled signal was taken to complete the RMS transformation. Finally, each site’s MUA was z-scored to its own mean and standard deviation for better comparability between sites.

#### Local field potential (LFP)

To extract local field potential (LFP), the electrophysiological broadband signal (24.414 kHz) was first bandstop filtered to reduce the impact of power line hum (2^nd^ order 49.9-50.1 Hz and 99.9-100.1 Hz Butterworth bandstop filter), then high-pass filtered at 1 Hz (zero-phase 4^th^ order Butterworth) and median-filtered with a centred 97-sample (≈4 ms) running window which gives an effective low-pass attenuation cut-off (−3 dB) of ≈150 Hz. It was then downsampled to 1017.25 Hz (averaging every 24 samples). For evoked LFP analysis, the signal was additionally high-pass filtered at 4 Hz (zero-phase 3rd-order Butterworth); the cutoff was raised relative to human studies because the higher monkey heart rate places pulse-related low-frequency contamination at higher frequencies.

Time–frequency decomposition was performed on the continuous LFP stream in MATLAB, using convolution with complex Morlet wavelets across 60 logarithmically spaced frequencies ranging from 4 to 120 Hz. Each complex Morlet wavelet was the product of a complex sinusoid at centre frequency *f* and a Gaussian envelope with standard deviation σ_t = *n*/(2π*f*), with *n* = 5 cycles. Convolutions were performed in the frequency domain (after fast Fourier transform). The complex convolved data were transformed back into the time domain and downsampled to 10 ms bins. Finally, instantaneous phase (the angle in the complex plane) and power (the squared amplitude) were extracted from the complex time series. Band-limited power and phase were derived analogously from the band-pass filtered (zero-phase 3^rd^ order Butterworth) and Hilbert-transformed LFP. Epochs around events (R-peaks or cue onsets) were then extracted from these continuous time series and averaged across events.

#### Referencing and normalization

We used monopolar (referential) recordings throughout and did not apply bipolar re-referencing. Bipolar derivation attenuates volume-conducted cardiac field and common-mode artefacts, but can also cancel genuine deep-source signals from structures such as the thalamus; it was also not uniformly applicable across the two animals, which were recorded with different probe geometries (5-channel Mini-Matrix in monkey B; mainly 16- or 32-channel linear V/S-probes in monkey M). We therefore preserved monopolar LFPs, keeping the referencing scheme identical across all conditions and both animals.

We did not apply conventional baseline correction (subtraction of, or division by, activity in a pre-event window) in the time–frequency analyses. Because the inter-beat interval in monkeys is short (<500 ms; see Results), no pre-R-peak window is free of adjacent cardiac activity, so no neutral baseline exists. Instead, we normalized evoked LFP, MUA, ITPC, and power against surrogate distributions (see Surrogate construction). This procedure removes effects of heart rate and slow drifts while preserving the dynamics of the cardiac cycle.

#### Event segmentation

Data were organized per recording site and condition (Rest and Task). For each event of interest (R-peak or visual cue onset for control analyses), MUA, evoked LFP, time–frequency ITPC and power were extracted in an epoch around that event: −250 to +250 ms relative to each valid R-peak, and −100 to +400 ms relative to cue onset.

#### Inter-trial phase coherence (ITPC) and power analysis

ITPC and power were analysed at frequencies of 4 Hz and above, to exclude the range dominated by the cardiac rhythm and potential pulse-related contamination (see above). ITPC measures how consistently the phase of the LFP at a given time and frequency aligns across repeated events (here, R-peaks), independent of signal amplitude. To evaluate whether LFP activity exhibited phase locking to cardiac events, the phase of the LFP signal at each frequency and time point within the desired epoch was extracted across all events, and ITPC was calculated as:

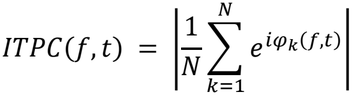

where N is the number of events, and *φ_k_*(*f*, *t*) the phase angle of the k-th event for a given frequency f at a time point t relative to the event. *φ_k_*(*f*, *t*) is the angle in the complex plane of the filtered signal (after convolution with a complex wavelet of frequency f, at the time sample t). ITPC was calculated for each time–frequency bin and ranges from 0 (phases uniformly distributed across events) to 1 (identical phases across events).

Power was calculated as the squared amplitude of the complex wavelet-convolved signal at each frequency and time point and then averaged across events; it therefore includes both phase-locked and non-phase-locked activity.

### Statistical analysis

Inference was performed at three levels, separately in each monkey. 1) At each recording site, R-peak-triggered responses were tested against surrogate data. 2) Surrogate-normalized maps were then tested for consistency across sites within each nucleus and condition. 3) Site-level summaries (modulation labels, pre-R versus post-R measures, and latencies) were compared across nuclei, conditions, epochs, and frequency bands as described below. The unit of analysis for those across-site tests was the recording site (monkey B, *n* = 224; monkey M, *n* = 772). Unless noted, tests were two-sided with α = .05.

#### Surrogate construction

To assess statistical significance of heart-related modulations for each site, taking into account potential inter-beat-interval (IBI) dependent variability, surrogate data were generated using uniformly dithered event timestamps, randomly jittering R-peaks within half of the preceding and subsequent inter-beat interval (Park *et al*., 2016; Steinfath *et al*., 2025). Only R-peaks flanked by valid R–R intervals were used as triggers, and surrogate triggers that fell in invalid cardiac segments were discarded. This process was repeated 100 times, creating a surrogate estimate of the specific analysis in each iteration. The distribution of surrogates was used for statistical comparison with the observed data, and the mean and standard deviation (SD) across surrogates were used to normalize the observed data at each site (z-score: observed value minus surrogate mean, divided by surrogate SD). This bin-wise standardization is reliable at the single-site level because each site contributes thousands of R-peaks, giving a stable surrogate reference at every time or time–frequency bin. These normalized values were used for visualization and across-site analyses. Because each surrogate is an average over the N events of a site, the surrogate SD decreases with √N, and the z-score increases with √N for a response of a given size. For population averages of the R-peak and cue-evoked LFP and MUA (Figures A4 and A14), z-scores were therefore divided by √N. This expresses the response amplitude in units of the single-event standard deviation and makes sites, conditions and event types with different numbers of events comparable.

#### Single site level significance

To assess the significance of R-peak-related effects (evoked LFP, power, ITPC, and MUA) at the single-site level, we employed a cluster-based surrogate test (a cluster-corrected non-parametric permutation test) comparing observed responses against a distribution of 100 surrogate datasets. First, bin-level significance was determined by positioning the observed data within the distribution of all generated surrogates. A 10-ms time (or time–frequency) bin was deemed significant if the observed value fell in the extreme tails of the surrogate distribution (p < .05; i.e., the z-scored value was above 1.96 or below −1.96). Adjacent significant bins were grouped to form candidate positive and negative clusters. Clusters comprising fewer than three consecutive bins (30 ms) were discarded. For each remaining observed cluster, we computed a cluster mass defined as the sum of Z-values within that cluster, and ordered clusters by decreasing (for positive) or increasing (for negative) cluster mass.

To obtain a null distribution for these cluster masses, we repeated the same Z-map and cluster-forming procedure on each of the 100 surrogate datasets, using a leave-one-out standardization, i.e. by subtracting the mean and dividing by the standard deviation estimated from the other 99 surrogates. The same cluster-forming threshold and connectivity criteria were applied. Positive and negative clusters were identified, their cluster masses were computed, and these masses were sorted so that, across surrogates, we obtained rank-specific null distributions (largest, second largest cluster, etc.). Each observed cluster, in rank order, was then assigned a cluster-level p-value by comparing its mass to the corresponding rank-specific surrogate distribution (positive clusters to positive nulls, negative to negative). Testing proceeded hierarchically from the largest to smaller clusters, and once a cluster failed to reach significance (cluster-level p > .05), all smaller clusters of the same sign were treated as non-significant.

For band-limited power and ITPC, the cluster-based surrogate test was applied independently within each frequency band. For each site, signal, and condition, the response was then summarized by a signed modulation label taken from the significant post-R-peak cluster (time ≥ 0) with the largest absolute cluster mass (+1, −1, or 0 when no significant cluster was present). For prevalence and association analyses this label was binarized (modulated if non-zero, sign ignored); the same clusters provided the significant-bin counts and latencies used in the across-site tests below.

Cue-locked responses during Task were analysed with the same procedures as R-peak-locked responses, including the surrogate-based single-site test described above; a site was classified as modulated by the cue if a significant cluster occurred within 0–400 ms after cue onset.

#### Nucleus-level sign-flip cluster tests across sites in each condition

To determine statistically significant increases or decreases in evoked LFP, MUA, LFP power, or ITPC across all sites within each nucleus, we identified significant time or time–frequency bins by testing surrogate-normalized values against 0 (one-sample t-test, two-sided p < .01). This asks whether surrogate-normalized effects were consistent across sites, rather than whether the pooled response exceeded the surrogate null; a bin-wise surrogate test was not used at this level because the number of sites per nucleus (tens) is far smaller than the number of R-peaks per site (thousands). To control for multiple comparisons, we applied a cluster-based permutation test. We first identified candidate clusters in the observed data by grouping adjacent bins that exceeded the uncorrected threshold (p < .01) and summing their t-values (*t_sum_*). To build a null distribution, we performed 1000 permutations. In each iteration, the sign of the entire map was randomly flipped (+1 or −1) for each site. We then re-computed the t-values and identified clusters on this permuted data. To correct for two tails, we constructed separate null distributions for the largest positive cluster *t_sum_* and the smallest negative cluster *t_sum_*. Observed positive (or negative) clusters were considered significant if their *t_sum_* exceeded the 99th percentile (corresponding to p < .01) of the permutation-based distribution.

#### Across-site tests of modulation, timing, and pre-R versus post-R effects

Comparisons across nuclei, conditions, epochs, and frequency bands were made on site-level summaries derived from the single-site test (modulation labels, significant-bin counts, band-limited z-scores, and latencies) rather than on whole time or time–frequency maps. They were stratified by monkey, nucleus (VP, dPul, MD) and behavioural condition (Rest, Task) unless stated. Generalized estimating equations (GEE; Liang & Zeger, 1986) were used when the same site contributed multiple observations (epochs, conditions, and/or frequency bands). Models treated site as the clustering factor with an exchangeable working correlation; inference used cluster-robust Wald tests. Permutation tests (10,000 permutations; *p* = (*b* + 1)/(*m* + 1), where *b* is the number of permutations at least as extreme as the observed statistic and *m* = 10,000) used a shuffle specific to each effect: for the epoch effect, pre-R and post-R values were swapped within Rest and within Task; for the condition effect, the Rest pair was swapped with the Task pair; for the interaction, the pre/post swap was used (Phipson & Smyth, 2010). Multiple-comparison control used the Benjamini–Hochberg false-discovery-rate (FDR) procedure (Benjamini & Hochberg, 1995), with the family of tests specified for each analysis. Analyses used Python 3.10 (SciPy, statsmodels).

##### Association of LFP and MUA modulation

For each monkey, condition, and nucleus, sites were cross-classified by whether LFP and MUA were modulated. Tables pooled across nuclei within monkey and condition reuse the same sites and were treated as descriptive. The primary test of association was Fisher’s exact test, required in strata with small *n* (monkey B VP, *n* = 18). Pearson’s χ² test without continuity correction was reported on the same tables when all marginal totals were non-zero. Strength of association was summarized by the odds ratio, OR = (both × neither)/(LFP-only × MUA-only), and by φ = √(χ² / *n*). When any cell in the OR denominator was zero, the Haldane–Anscombe estimator (adding 0.5 to all four cells) was also reported (Anscombe, 1956; Haldane, 1956). Overlap among modulated sites was described with the Jaccard index; chance-corrected agreement on the binary labels with Cohen’s κ (Cohen, 1960). McNemar’s exact test of discordant pairs was reported as a complementary test of whether LFP-only and MUA-only counts differed; it does not test association. Benjamini–Hochberg FDR was applied separately to Fisher and χ² *p*-values across the 12 nucleus-specific tables. Pooled-nucleus tables were excluded from FDR.

##### Nucleus differences in modulation prevalence

Using the same binary labels, the proportion of modulated sites was compared among VP, dPul, and MD, separately for each monkey, condition, and signal (LFP, MUA). Pearson’s χ² test on the 3 × 2 table (nucleus × modulated / not) provided an omnibus test of unequal prevalence (eight strata; not FDR-corrected). Planned pairwise tests compared VP with dPul and VP with MD using two-sided Fisher’s exact tests, with OR > 1 indicating higher prevalence in VP. FDR was applied across the 16 pairwise tests.

##### Latency of LFP and MUA modulation

For each significantly modulated site, latency was the time, relative to the R-peak, of the maximum absolute Z*-*statistic within the largest significant cluster, within the 0–250 ms post-R analysis window. Sites without a significant cluster were excluded. Within each monkey, latencies were modelled as a function of nucleus, condition, and signal. The primary parametric omnibus was an ordinary-least-squares Type II ANOVA, appropriate because cell sizes are unbalanced across nuclei. A Gaussian GEE with site as cluster supplied cluster-robust Wald tests of the equal-weight average of each factor across the observed cells of the other factors (the nucleus test averages Rest/Task and LFP/MUA; the condition test averages nuclei and signals; the signal test averages nuclei and conditions). A permutation Type II ANOVA (10,000 reassignments of the observed latencies across rows) supplied nonparametric *p*-values. Pairwise nucleus, condition, or signal contrasts were not performed.

##### Pre-R versus post-R significant time bins in evoked LFP and MUA

This analysis tested whether heartbeat-evoked responses were more prevalent after the R-peak than immediately before it, using the single-site significance time courses of the evoked LFP and MUA. For each site, condition, and signal we counted the number of 10-ms time bins that belonged to a significant cluster in two equal-duration windows: pre-R (−100 to 0 ms) and post-R (100 to 200 ms). Each window contains at most 10 bins. The 0–100 ms interval after R-peak was not included in either count.

Because the counts are discrete, non-negative, and overdispersed, the within-site design (condition × epoch) was modelled with a negative-binomial GEE. The epoch Wald test is the average of the post-R versus pre-R log differences in Rest and in Task. The condition Wald test is the average of the Task versus Rest log differences in the pre-R and post-R windows. The interaction tests whether those two epoch effects differ. The incidence-rate ratio (IRR) is the exponent of that average epoch effect, with a Wald 95% confidence interval. If the negative-binomial fit was not estimable, a Poisson GEE with the same mean structure was attempted; strata that remained non-estimable were omitted from GEE inference. Permutation tests used the shuffles described above. An epoch effect was treated as present when the GEE Wald test (if estimable) or the permutation test of the epoch term was significant at *p* < .05. Planned paired Wilcoxon signed-rank tests compared pre-R and post-R counts separately for Rest and Task in each monkey × nucleus × signal combination (24 tests). Zero-difference pairs were omitted; the matched-pairs effect size was *r* = *Z* / √*n*_nonzero_ (Rosenthal, 1991). FDR was applied across the 24 tests.

##### Pre-R versus post-R band-limited power and ITPC

Band-limited LFP power and ITPC were analysed with the same hierarchy in the same pre-R and post-R windows, separately for Rest and Task, in six bands: θ (4–8 Hz), α (8–14 Hz), β (14–30 Hz), low-γ (30–50 Hz), mid-γ (50–70 Hz), and high-γ (70–120 Hz). Analyses were stratified by monkey, nucleus, and band. The within-site design was modelled with a Gaussian GEE; the epoch coefficient is the average of the Rest and Task post-R − pre-R differences, in *z*-scored units. Permutation tests used the shuffles described above. An epoch effect was treated as present when the GEE Wald test or the permutation test of the epoch term was significant at *p* < .05. FDR *q*-values for the GEE epoch tests across the 36 monkey × nucleus × band combinations are also reported in the tables. Planned paired Wilcoxon tests compared post-R with pre-R in every monkey × nucleus × condition × band combination (72 tests per measure). FDR was applied separately within each band (12 tests per band). Within-band FDR matches the planned six-band structure and avoids mixing tests that address different frequencies. For FDR-significant contrasts, the percentage of sites with post-R > pre-R was tested against 50% with a two-sided one-sample Wilcoxon signed-rank test. Power and ITPC were analysed independently.

##### Latency of band-limited power and ITPC

Band-limited power and ITPC latencies were defined in the same way, in the 0–250 ms post-R window. Within each monkey and band, latencies were modelled as a function of nucleus and condition. The primary test was a Type II ANOVA. A Gaussian GEE tested the equal-weight average nucleus effect across Rest and Task and the equal-weight average condition effect across nuclei observed in both conditions. A permutation Type II ANOVA reassigned the observed latencies across rows. Pairwise follow-up contrasts were not performed. Omnibus models were fitted only when the monkey × band table contained at least 12 latencies, at least two nuclei, both conditions, and at least four occupied nucleus × condition cells. Power and ITPC latencies were analysed independently.

##### ITPC latency as a function of frequency

To test whether ITPC modulation latency decreased from θ through low-γ, site-level ITPC latencies were analysed as a function of frequency. Each observation was one significantly modulated site × condition × band. The primary frequency range was θ–low-γ (4–8, 8–14, 14–30, and 30–50 Hz). Mid-γ and high-γ were excluded from the primary models *a priori* because they jointly comprise 5.8% of ITPC latencies (mid-γ *n* = 126; high-γ *n* = 75; monkey B high-γ *n* = 16) and cannot support a stable six-band slope. Within each monkey, a Gaussian GEE modelled latency as a function of band rank (1–4 for θ, α, β, low-γ), with condition and nucleus as covariates. A negative coefficient indicates earlier latency at higher frequency. A parallel model replaced band rank with log_10_ of the band-centre frequency (6, 11, 22, and 40 Hz). Cluster-robust Wald tests of the slope were the primary inference. A nonparametric confirmation shuffled band rank within site (10,000 permutations) and referred the ordinary-least-squares *t* statistic for band rank to that null. As a sensitivity analysis, the GEE slope was also estimated across all six bands. As a within-site test that does not assume a linear latency–frequency relationship, Spearman’s rank correlation between band-centre frequency and latency was computed for each site × condition that contributed at least three of the four primary bands. Negative ρ indicates earlier latency at higher frequency within that site. The distribution of ρ was tested against zero with a one-sided Wilcoxon signed-rank test (alternative: ρ < 0). A permutation test of the mean ρ shuffled latency ranks within each site × condition (10,000 permutations; lower-tailed).

#### ITPC–power correlation across sites

To test whether sites with stronger phase locking to the heartbeat also showed larger heartbeat-locked power changes, we correlated ITPC and power across recording sites, separately for each monkey, condition (Rest, Task), nucleus (VP, dPul, MD), and frequency band (θ, 4–8 Hz; α, 8– 14 Hz; β, 14–30 Hz), yielding 36 tests. For each site, both measures were averaged over 100– 200 ms after the R-peak.

Both measures were referenced to the surrogate mean rather than expressed as surrogate-normalized z-scores. ITPC was the observed value minus its surrogate mean. ITPC is dimensionless and independent of signal amplitude, so subtraction suffices; it also removes the positive bias of ITPC, which depends on the number of R-peaks. Power was the observed value divided by its surrogate mean. Because surrogate triggers were distributed uniformly over the cardiac cycle, the surrogate mean estimates the site’s average power across the cycle. The ratio therefore expresses the heartbeat-locked change relative to each site’s own power level and removes differences in absolute power between sites, which arise from electrode impedance, electrode type, and distance to the source. Unlike the surrogate z-scores used for single-site statistics, whose magnitude grows with the square root of the number of R-peaks, neither measure depends on the number of R-peaks, which would otherwise induce a correlation across sites.

Because sites were nested within recording sessions, we computed a within-session correlation, equivalent to a repeated-measures correlation (Bakdash & Marusich, 2017) with session as the grouping factor. Within each session, the mean across the sites of a given nucleus was subtracted from ITPC and from the power ratio, and the Pearson correlation was computed on these residuals, pooled across sessions. Only sessions contributing at least two sites to a given test were included. This removes differences between sessions, so that the correlation reflects only covariation among sites recorded in the same session.

Significance was assessed with a permutation test that preserved the session structure: power ratios were shuffled across sites within each session while ITPC values remained in place (10,000 permutations). The two-sided p-value was p = (b + 1)/(m + 1), where b is the number of permutations with an absolute correlation at least as large as the observed one and m = 10,000 (Phipson & Smyth, 2010). P-values were corrected across the 36 tests with the Benjamini–Hochberg FDR procedure (Benjamini & Hochberg, 1995).

#### Session-level analyses

We repeated the prevalence and significantly-modulated bin count analyses with the recording session (recording day) as the unit of analysis. Within each session, we averaged across all sites of a given nucleus, so that each session carried equal weight. For modulation prevalence, we computed the percentage of significantly modulated sites per session in Rest and Task and compared the two conditions with a two-sided paired *t*-test. For significant-bin counts, we computed the mean number of significant bins per site, including zeros. We used the same pre-R (−0.1 to 0 s) and post-R (0.1 to 0.2 s) windows as in the site-level analysis, separately for Rest and Task. Paired *t*-tests tested the post-R minus pre-R difference within each condition. To test whether this difference depended on condition, we subtracted the Rest difference from the Task difference within each session and tested the result against zero with a one-sample *t*-test. This is equivalent to the Condition (Rest, Task) × Epoch (pre-R, post-R) interaction in a two-way repeated-measures ANOVA with session as the repeated-measures unit. Benjamini–Hochberg FDR was applied separately across the 12 Task–Rest prevalence tests and across the 24 within-condition pre–post tests.

#### Heart rate comparison between Task and Rest

To assess differences in heart rate (HR) between Task and Rest conditions across experimental sessions, we analysed mean HR (beats per minute, bpm) data extracted from ECG recordings per session, separately for Task and Rest conditions. Because the HR differences between conditions were not normally distributed in monkey B (Lilliefors test), we used a paired non-parametric test (Wilcoxon signed-rank test) to compare HRs between Task and Rest conditions across sessions, in both monkeys.

## Results

We conducted intracranial electrophysiological recordings in two macaque monkeys (monkey B and monkey M) to investigate the processing of cardiac signals in three thalamic nuclei: the primary somatosensory ventral posterior nucleus (VP), and two higher-order nuclei, the dorsal pulvinar (dPul) and the mediodorsal thalamus (MD) (**Table 1**). ECG and neuronal data were recorded in two interleaved behavioural conditions: performance of a visually guided oculomotor task (Task condition) and without any task (Rest condition) (**Figure 1**). In both monkeys, heart rates were slightly but significantly lower during Rest than during Task (Wilcoxon Z-values monkey B: 3.41, monkey M: 2.87; p < .01; **Figure A3**). The median inter-beat interval in both monkeys was <500 ms (monkey B: 458 ms at 131 bpm, monkey M: 435 ms at 138 bpm). For the neural analyses, we therefore used a window from −250 to +250 ms around each R-peak, which spans the full cardiac cycle, including systole and diastole.

**Figure 1E** shows heartbeat-evoked local field potential (LFP) and multiunit activity (MUA) from three example sites in the three nuclei, aligned to the R-peak. All three sites showed modulation predominantly after the R-peak, in both Task and Rest: a biphasic deflection in the LFP and an increase in MUA. Because the cardiac cycle is periodic and short, no interval free of cardiac modulation could serve as a baseline. We therefore created a set of surrogates using an R-to-R interval dithering procedure. This surrogate distribution provided both the significance test for heart-related modulation and the reference for normalizing the activity at each site (Methods, **Figure 2**).

**Figure 2.**
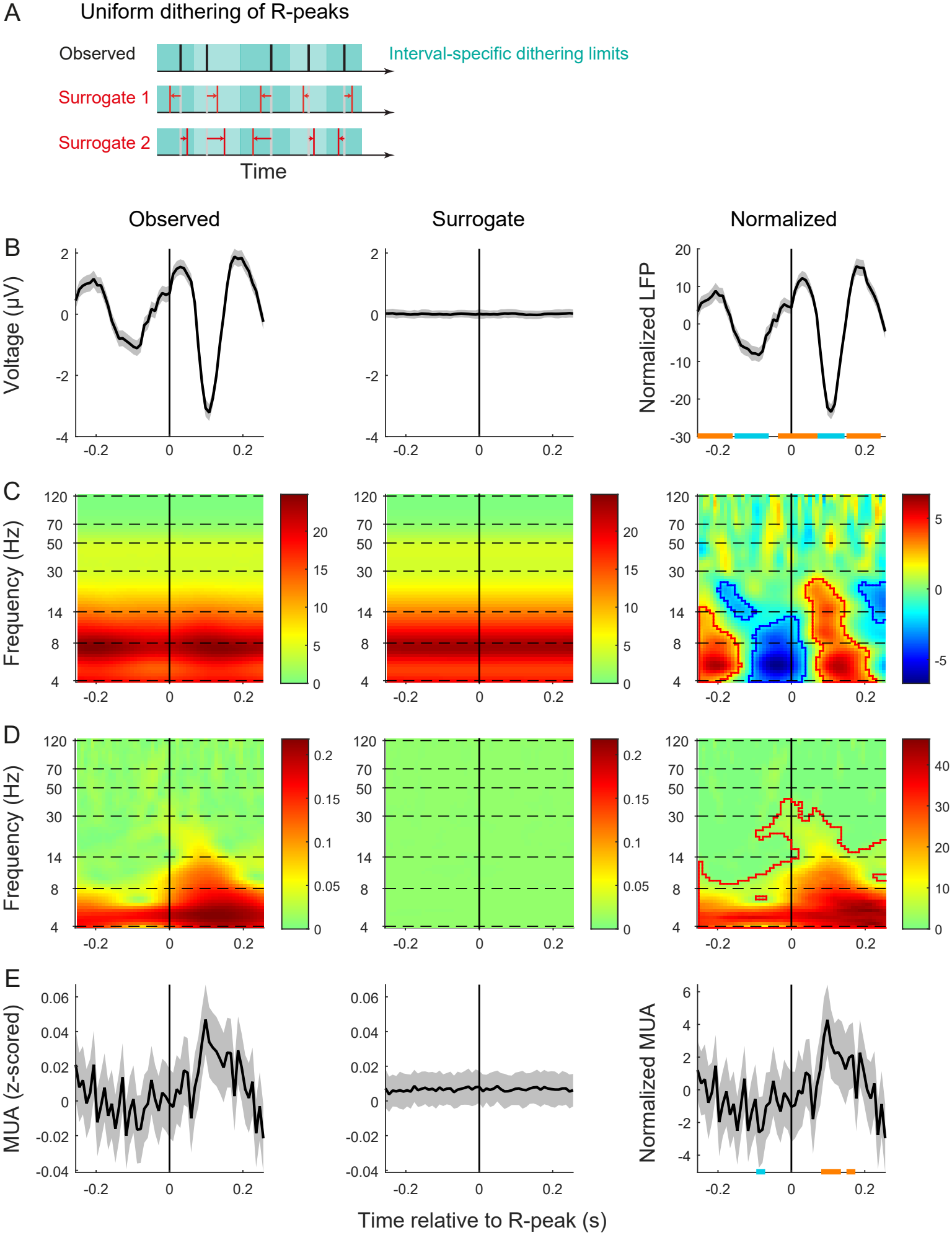
Surrogate correction and normalization steps. (A) To derive surrogate triggers, observed R-peak timestamps were dithered uniformly within limits spanning halfway into the intervals between preceding and following observed R-peak (see Surrogate construction). This process was repeated 100 times to get mean and standard deviation (SD) of surrogates for each time or time–frequency bin. (B–E) To derive evoked LFP (B), power (C), ITPC (D) and MUA (E), 500 ms epochs around each detected R-peak were extracted from the continuous signals to calculate means and 95% confidence intervals (shaded areas in B and E; left column). The mean and SD across surrogates (middle column) were used to normalize the observed data (right column), and to identify significant clusters (orange and cyan bars at the bottom of the time course plots, and red and blue contours in the time–frequency plots, show positive and negative clusters, respectively). See **Figure A2** for the panels B–D with the data including frequencies 2 to 4 Hz.

### Heartbeat-evoked LFP and MUA responses in the thalamus

**Figure 3** shows surrogate-normalized heartbeat-evoked LFP and MUA responses in three example sessions, one from each nucleus, in monkey B. The amplitude of heartbeat-evoked responses often differed between Task and Rest conditions (Task > Rest in these examples). In these examples, most sites showed a significant heartbeat-related modulation, but the amplitude and even the sign of the modulation often varied between sites, even when they were recorded within 1–3 mm of each other. Therefore, we performed all subsequent analyses across all sites in each nucleus, regardless of whether sites were recorded simultaneously or in different sessions.

**Figure 3.**
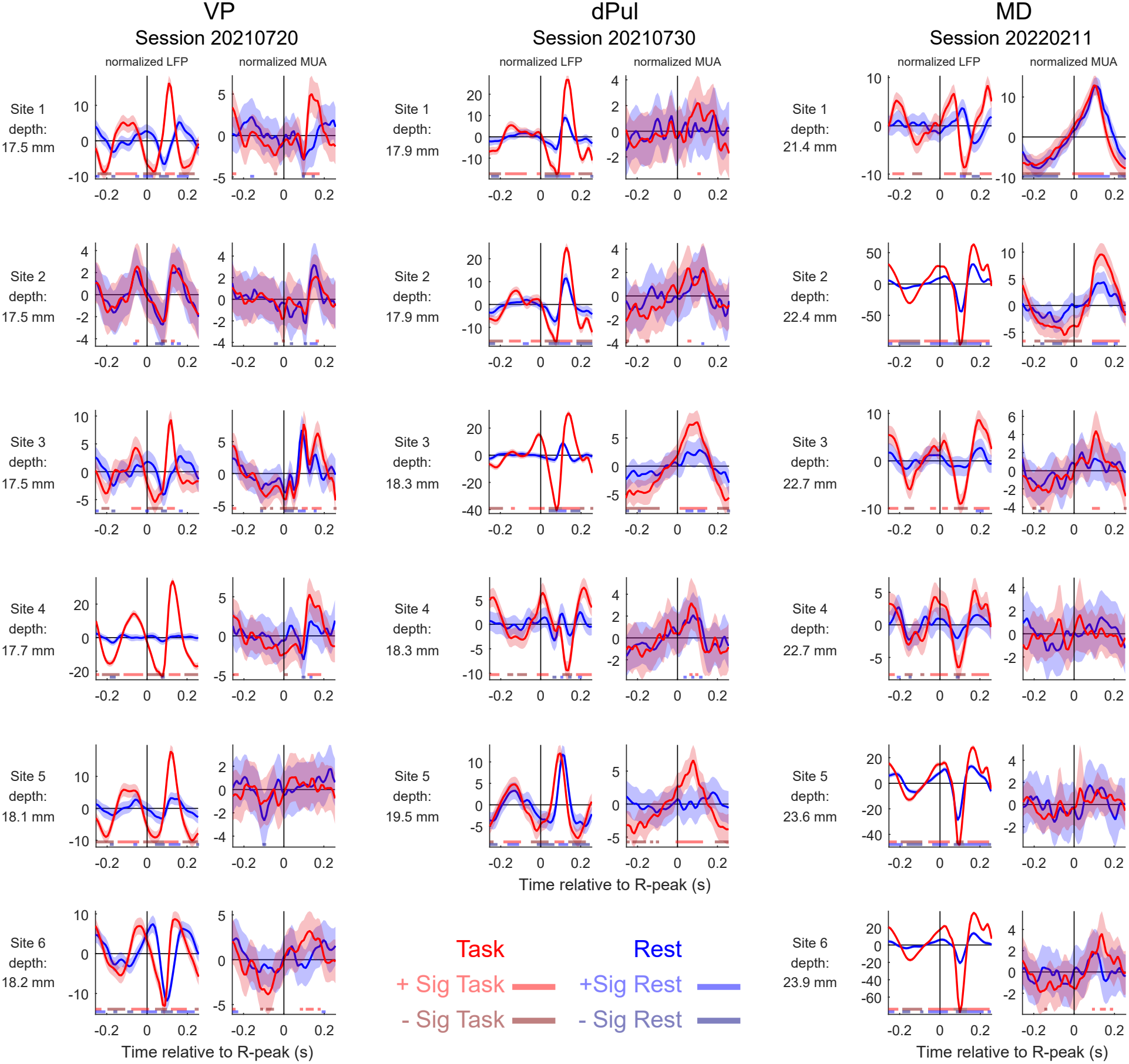
Variability of heartbeat-evoked responses in nearby sites. Each column shows surrogate-normalized evoked LFP (left) and MUA (right) of several sites in the same nucleus (from left to right: VP, dPul, MD). As an indicator of spatial proximity, the depth of the electrode (from chamber bottom reference) is shown for each site. Red curves indicate the Task and blue curves indicate the Rest responses; shaded areas show the 95% confidence intervals across R-peak cycles. Horizontal bars on the time axis show significantly positive (+, brighter colours) or negative (−, darker colours) clusters.

We first asked whether sites showing cluster-corrected heartbeat-evoked modulation in LFP (Methods) were more likely to show modulation in MUA, and vice versa. For each monkey, condition (Rest, Task), and nucleus (VP, dPul, MD), we classified each site as modulated or not in each signal, irrespective of the sign of the modulation and the time within the post-R-peak analysis window (Methods), and tested the association with Fisher’s exact test on the 2×2 contingency table (both modulated, LFP-only, MUA-only, neither; Benjamini–Hochberg FDR correction across the 12 condition × nucleus × monkey tests). Overlap counts are shown in **Figure A5**; statistics are in **Table A1**. Significant LFP–MUA association (FDR q < .05) was confined to monkey M (3 of 6 nuclei × condition tests: Rest VP, Rest dPul, and Task VP) and absent in monkey B (0 of 6). This difference did not reflect less overlap in monkey B, where more sites were modulated in both signals (e.g., Task, all nuclei: 127/224 sites, 56.7%) than in monkey M (28/772 sites, 3.6%). Instead, because nearly all sites in monkey B showed LFP modulation (96% in Task, 82% in Rest), there was little room to detect an association between the signals. McNemar’s exact tests were significant in 11 of 12 tests (p ≤ .02), reflecting an excess of LFP-only over MUA-only sites; the only exception was monkey B VP during Rest (p = .29; 6 LFP-only vs. 2 MUA-only).

We next asked if there was a consistent difference in modulation between the nuclei. In LFP, monkey B showed no difference in modulation prevalence among nuclei during Rest (VP 83.3%, dPul 78.5%, MD 90.3%; χ² omnibus p = .12) or Task (VP 100.0%, dPul 95.1%, MD 98.4%; p = .36). In monkey M, LFP modulation rates differed among nuclei during Rest (p = .003), reflecting lower MD prevalence (53/154, 34.4%) than VP (89/180, 49.4%; q = .02), with VP ≈ dPul (50.0%), whereas Task LFP rates did not differ by nucleus (p = .59). For MUA, during Rest the proportion of modulated sites differed among nuclei in monkey M (omnibus, p < .001) but not in monkey B (p = .07). During Rest in monkey M, MUA modulation was detected at 63/180 VP sites (35.0%), versus 11/438 dPul (2.5%) and 2/154 MD (1.3%); pairwise Fisher tests confirmed higher Rest prevalence in VP than in dPul or MD (q < .001). During Rest in monkey B, MUA rates were higher in VP (11/18, 61.1%) than in dPul (48/144, 33.3%) or MD (22/62, 35.5%), but neither pairwise contrast survived FDR correction. During Task MUA, the same VP advantage held in monkey M (VP 18.3% vs dPul 1.4% and MD 1.9%; q < .001), whereas in monkey B Task MUA rates were similar across nuclei (omnibus p = .94). Thus, the only difference between nuclei that pointed in the same direction in both monkeys was a higher prevalence of MUA modulation in VP during Rest, which was robust in monkey M and did not survive correction in monkey B (**Table A2**). Modulation was more prevalent during Task than during Rest in monkey B (LFP: 216/224 vs 184/224 sites; MUA: 129/224 vs 81/224), whereas in monkey M it was similar or less prevalent during Task (LFP: 342/772 vs 361/772; MUA: 42/772 vs 76/772).

To demonstrate that heartbeat-evoked modulation was present across multiple recording sessions, we conducted the session-level analysis. Across nuclei, at least one significantly modulated LFP site was detected during Rest and Task in 32/34 and 34/34 sessions, respectively, in monkey B, and in 22/25 and 23/25 sessions in monkey M; the corresponding MUA counts were 24/34 and 29/34 in monkey B and 16/25 and 10/25 in monkey M (**Figure A6**). When significant, the prevalence was higher in Task than in Rest in monkey B (dPul LFP and MUA, and MD MUA); in monkey M, prevalence was lower in Task than in Rest for VP MUA.

#### Heartbeat-evoked modulation time course

We next turned to the analysis of heartbeat-evoked modulation time course. As in the examples in **Figure 3**, the R-peak-locked LFP was often biphasic: a decrease within the first 100 ms after the R-peak followed by an increase, with some variability across sites. In contrast, MUA mainly showed stronger post-R-peak increases. To account for both positive and negative modulations, **Figure 4A** shows the time course of the percentage of significantly modulated sites across all sites in each condition/nucleus/monkey. This measure is independent of the sign of the modulation, thus positive and negative modulations do not cancel. This time-resolved analysis confirmed that heartbeat-locked responses were more prevalent in the LFP than in the MUA in both monkeys: per time bin, a larger proportion of sites was modulated in the evoked LFP (up to ∼85% in monkey B and ∼35% in monkey M) than in the MUA (up to ∼50% in monkey B, ∼25% in monkey M VP, and <2% in monkey M dPul and MD).

**Figure 4.**
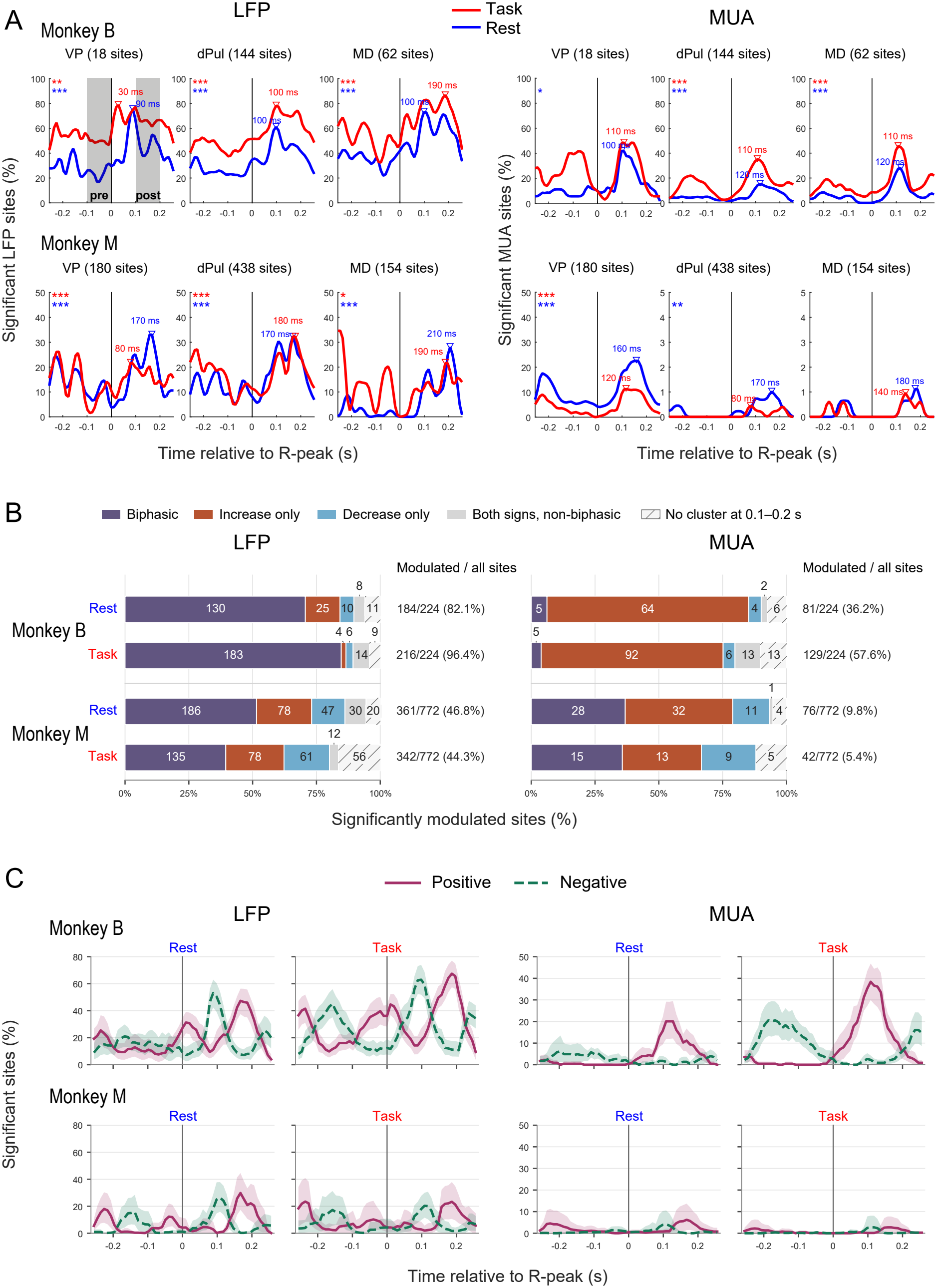
Timing of heartbeat-evoked modulation. (A) Proportion of recording sites with significant heartbeat-evoked LFP (6 left panels) and MUA (6 right panels) responses across the full analysis window, in each nucleus (VP, dPul, MD), for monkey B (top) and monkey M (bottom), and for Task (red) and Rest (blue) conditions. Significance was determined at the single-site level using cluster-corrected surrogate testing; a bin was considered significant if it belonged to a significant cluster of either sign. Stars show uncorrected p-values (* p < .05, ** p < .01, *** p < .001) from paired comparisons across sites of the number of significant bins in the pre-R (−0.1 to 0 s) and post-R (0.1–0.2 s) windows, separately for Task and Rest (Wilcoxon signed-rank test). All starred contrasts also survived Benjamini–Hochberg correction across the 24 tests (**Table A4**). The two windows are shown as grey shaded areas in the upper-left subplot. Triangles indicate the time of the maximum proportion of modulated sites after the R-peak. **Figure A4** shows the grand averages of the evoked LFP and MUA across sites, for each nucleus and condition. (B) Response patterns among significantly modulated LFP and MUA sites, pooled across nuclei and shown separately by monkey and condition. A site was classified as biphasic if it had a significant decrease in (0, 0.1] s and a significant increase in (0.1, 0.2] s. The remaining modulated sites were classified by the presence of positive clusters only, negative clusters only, clusters of both signs, or no significant cluster (hatched) in (0.1, 0.2] s. Numbers on the bars give site counts; labels to the right give the number and percentage of all recorded sites that were significantly modulated. (C) Percentage of all recorded sites, pooled across nuclei, at which each time bin belonged to a significant positive cluster (solid magenta) or negative cluster (dashed green). Cluster sign indicates whether the observed response was above or below the mean of the R-peak-dithered surrogates at that site and time bin. Shading shows 95% confidence intervals computed separately at each bin from 10,000 bootstrap resamples that kept sites recorded on the same date together.

We asked whether the latency of the heartbeat-evoked modulation (the time of the maximum absolute test statistic within the largest significant cluster, after the R-peak) differed among nuclei, between Rest and Task, or between signals (LFP vs MUA; **Table A3**). Median latencies ranged from 100 to 140 ms in monkey B and from 100 to 220 ms in monkey M. For each monkey, latencies were entered into a Type II ANOVA with nucleus (VP, dPul, MD), condition (Rest, Task) and signal (LFP, MUA) as factors, including interactions. Because a site could contribute up to four latencies, the ANOVA was complemented by a permutation test and by a GEE with site as cluster (Methods). The nucleus effect was absent in monkey B (Type II ANOVA F(2, 598) = 0.27, p = .77; permutation p = .77; GEE χ²(2) = 0.01, p = .99) and present in monkey M (Type II ANOVA F(2, 809) = 48.72, p < .001; permutation p < .001; GEE χ²(2) = 27.33, p < .001). The signal effect was absent in both (monkey B, Type II ANOVA F(1, 598) = 2.73, p = .10; permutation p = .10; GEE χ²(1) = 1.26, p = .26; monkey M, Type II ANOVA F(1, 809) = 0.18, p = .67; permutation p = .67; GEE χ²(1) = 0.37, p = .54). Rest versus Task was significant by Type II ANOVA only in monkey B (F(1, 598) = 4.29, p = .04; permutation p = .04), with a marginal condition × signal interaction (F(1, 598) = 3.54, p = .06; permutation p = .06) and earlier Task than Rest latencies, most clearly in MUA. The GEE Rest versus Task test was not significant in monkey B (χ²(1) = 1.13, p = .29) or in monkey M (χ²(1) = 0.12, p = .73). In monkey M the Type II ANOVA Rest versus Task term was not significant (F(1, 809) = 1.07, p = .30; permutation p = .31), but nucleus interacted with condition (F(2, 809) = 16.98, p < .001; permutation p < .001): LFP Task medians were earlier in VP than in dPul or MD, whereas Rest medians were similar in VP and dPul and later in MD. The remaining interactions were not significant (monkey B, all p ≥ .24; monkey M, all p ≥ .14) (**Table A3; Figure A7**). Taken together, latencies did not differ between nuclei in monkey B, which showed only a modest shortening during Task. In monkey M, LFP latencies were shorter in VP than in dPul and MD during Task (medians 100 vs 180 and 200 ms) and longer in MD than in VP and dPul during Rest (220 vs 160 ms).

Modulation in the earlier part of the analysis window likely reflects the preceding heartbeat. Therefore, to compare modulation before and after the R-peak, we contrasted two 100 ms epochs: a pre epoch (−100 to 0 ms) and a post epoch (100 to 200 ms), comparing the number of cluster-corrected significantly modulated bins in each epoch across sites (**Figure 4A; Figure A8**). Omnibus negative-binomial GEE models detected a significant epoch effect — more significant bins post-R than pre-R — in nearly every nucleus-by-signal combination in both monkeys. The permutation tests agreed, except for monkey M MD MUA. Nine of 11 estimable GEE epoch effects had p < .001; the exceptions were monkey B VP MUA (GEE p = .029; permutation p = .022) and monkey M MD MUA (GEE p = .004; permutation p = .064). Monkey M dPul MUA was not estimable due to very few significant sites (**Table A4**). Where estimable, post-R counts were higher than pre-R counts on average across Rest and Task (incidence rate ratios 1.6–5.7 depending on nucleus and signal), indicating that R-peak-locked evoked LFP/MUA activity was not confined to a single nucleus or to one signal type.

The post-R-peak increase was clearest for LFP. In monkey B, median bin counts rose in every LFP contrast, and a majority of sites showed higher post-R than pre-R counts (61–86% across nuclei and conditions). In monkey M effects were equally robust statistically but distributed across fewer modulated sites: medians often remained at zero because most recordings had no significant bins in either epoch, yet 26–42% of sites had more significant bins post-R (e.g., dPul Rest, 42% of 438 sites; VP Rest, 41% of 180 sites), yielding large paired increases in mean bin count and effect sizes ranging from r = .27 to r = .85. MUA showed the same directional bias — post-R ≥ pre-R in nearly every stratum — but more sparsely. In monkey B, MUA increases were significant in five of six nucleus-by-condition panels, with medians shifting from zero to 1.5 or 2 bins at VP Rest, dPul Task, and MD Task. In monkey M, MUA modulation was significant at VP (Rest and Task) and, more weakly, in dPul during Rest; elsewhere MUA bin counts stayed near zero at most sites, and the population-level epoch effect for dPul MUA did not survive planned follow-up testing in Task.

Follow-up Wilcoxon signed-rank comparisons (see **Figure 4A**, stars) confirmed post-R > pre-R in 20 of 24 contrasts, significant after Benjamini–Hochberg FDR correction across panels (q < .05). The four exceptions were all MUA and largely reflected very sparse modulation: monkey B VP MUA Task (p = .28; 33% of sites increasing but only 18 sites), monkey M dPul MUA Task (p = .11; 1% of sites increasing), monkey M MD MUA Task (p = .14; 2% of sites increasing), monkey M MD MUA Rest (p = .18; 1% of sites increasing). Together, these results show that R-peak-locked evoked LFP and MUA modulations predominantly follow the R-peak rather than precede it, are expressed most widely in LFP across all nuclei, and are present but more sparsely in MUA (**Table A4**). Similar results were obtained in session-level analysis. The mean within-session change in significant bins was positive (post-R > pre-R) in all 12 monkey × nucleus × signal combinations in both Rest and Task. The increase was significant after Benjamini–Hochberg correction in 8 of 12 combinations during Rest and 6 of 12 during Task (**Figure A9**).

Across thalamic nuclei, the most frequent LFP pattern among significantly modulated sites was biphasic: bins belonging to a significant negative cluster within the first 100 ms after the R-peak and to a significant positive cluster at 100–200 ms (**Figure 4B**). This pattern accounted for 71% and 85% of modulated LFP sites in monkey B during Rest and Task, respectively, and 52% and 39% in monkey M. Among modulated MUA sites, the non-biphasic pattern with positive but no negative cluster bins at 100–200 ms was more frequent in monkey B (79% in Rest, 71% in Task) than in monkey M (42% in Rest, 31% in Task), where biphasic responses were about as frequent (37% in Rest, 36% in Task). To quantify the full time course of positive and negative modulations, **Figure 4C** shows the percentage of all recorded sites whose bin belonged to a significant positive or negative cluster. Across monkeys and conditions, the percentage of sites with significant negative LFP cluster bins reached 18–63% at approximately 90–100 ms, whereas the percentage with significant positive bins reached 23–67% at 167–187 ms. For MUA in monkey B, the percentage of sites with significant positive cluster bins peaked at 108 ms (20% in Rest, 38% in Task). In monkey M, significant negative MUA cluster bins were most prevalent around 108 ms within the first 200 ms, whereas positive cluster bins peaked later, around 157–167 ms.

### Frequency-specific LFP spectral power modulation

To capture heartbeat-locked LFP changes irrespective of polarity and to resolve their frequency content, we next analysed spectral power. **Figure 5** displays grand average (across sites) time–frequency plots of heartbeat-locked surrogate-normalized LFP power. These plots show a largely consistent pattern: power decrease before the R-peak and increase after the R-peak, across frequency bands. To quantify this pattern, we compared band-limited power after the R-peak with the interval immediately preceding R-peak.

**Figure 5.**
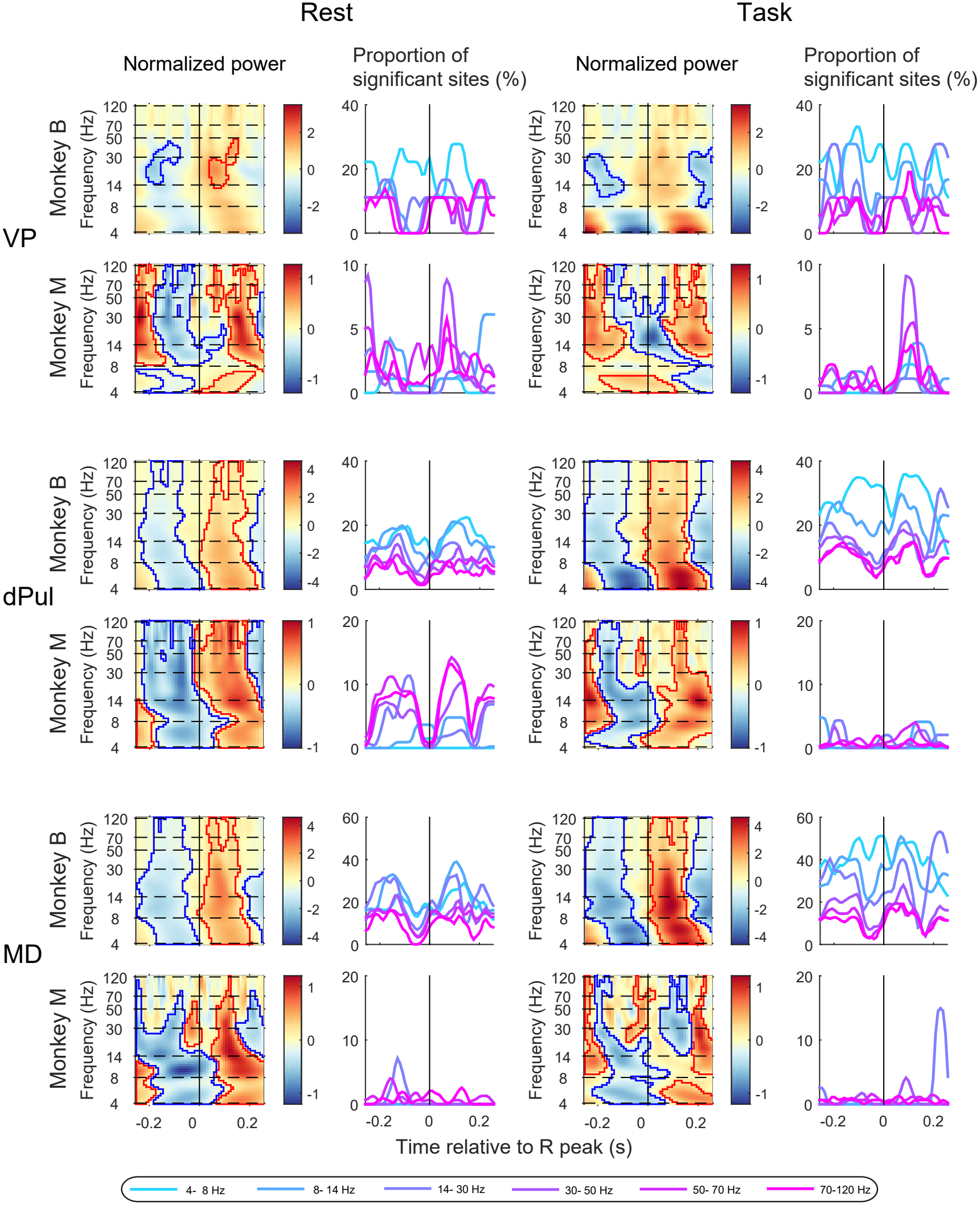
LFP power. Within each nucleus (top to bottom: VP, dPul, MD), monkey B is shown above monkey M. The plots show time–frequency representations of normalized LFP power for Rest (left) and Task (right) and the proportion of sites showing a significant difference from surrogate data in each frequency band (θ, 4–8 Hz; α, 8–14 Hz; β, 14–30 Hz; low-γ, 30–50 Hz; mid-γ, 50–70 Hz; high-γ, 70–120 Hz). Warmer colours in the time–frequency plots indicate power increases relative to surrogate power, while cooler colours reflect decreases. Red and blue contours show significant clusters (positive and negative, respectively).

For each site, we extracted surrogate-normalized band-limited power in the pre-R window (−100 to 0 ms) and the post-R window (100 to 200 ms), separately during Rest and Task, in six frequency bands (θ 4–8 Hz through high-γ 70–120 Hz). The Gaussian GEE and the permutation tests fully agreed: the average epoch effect was significant in 29 of 36 monkey × nucleus × band combinations (**Table A5**). Wilcoxon signed-rank follow-up tests compared pre-R vs post-R band-limited power in each monkey × nucleus × Rest/Task × band contrast (72 tests; **Figure A10**). Differences were significant in 55 of 72 tests after Benjamini–Hochberg FDR within each band (12 tests per band; θ 11/12, α 9/12, β 5/12, low-γ 9/12, mid-γ 11/12, high-γ 10/12; **Table A5**). The epoch effect was not uniform across bands. FDR-significant contrasts were most frequent in θ and mid-γ (11/12 each) and least frequent in β (5/12). In 52 of those 55 FDR-significant contrasts, more than half of the sites had higher post-R than pre-R power (mean 68% of sites, SD = 10, range 31–85; one-sample Wilcoxon signed-rank of these percentages vs 50%, Z = 6.13, p < .001, r = .83, N = 55). Rest and Task did not differ systematically in how often the contrast survived FDR. These results show that R-peak-locked band-limited power is higher in the post-R than in the pre-R epoch across VP, dPul, and MD in both monkeys, from θ through high-γ, with the least consistent effect in β.

In monkey B, band-limited power modulation typically peaked 90–125 ms after the R-peak (medians pooled across nuclei), with only weak and directionally inconsistent Rest/Task effects and a nucleus effect only in α and low-γ. In monkey M, latencies were nucleus-dependent from α through mid-γ, with late β peaks in dPul, earlier β peaks in VP, and mid-γ and high-γ peaks earlier than β across nuclei (**Table A6**).

### Inter-trial phase coherence (ITPC) modulation

Because phase resetting has been proposed as a mechanism underlying the HEP in humans (Park *et al*., 2018), we quantified inter-trial phase coherence (ITPC), a measure of phase consistency across cardiac cycles (**Figure 6**). In both monkeys, ITPC increased after the R-peak in the low-frequency bands, most prominently in θ. As for power, surrogate-normalized band-limited ITPC was compared between the pre-R and post-R epochs, in six frequency bands and separately during Rest and Task. The Gaussian GEE and the permutation tests agreed: the average epoch effect was significant in 23 of 36 monkey × nucleus × band combinations (**Table A7**). Wilcoxon signed-rank follow-up tests comparing pre-R vs post-R band-limited ITPC were significant in 41 of 72 tests (monkey × nucleus × Rest/Task × band) after Benjamini–Hochberg FDR within each band (12 tests per band; **Table A7; Figure A11**).

**Figure 6.**
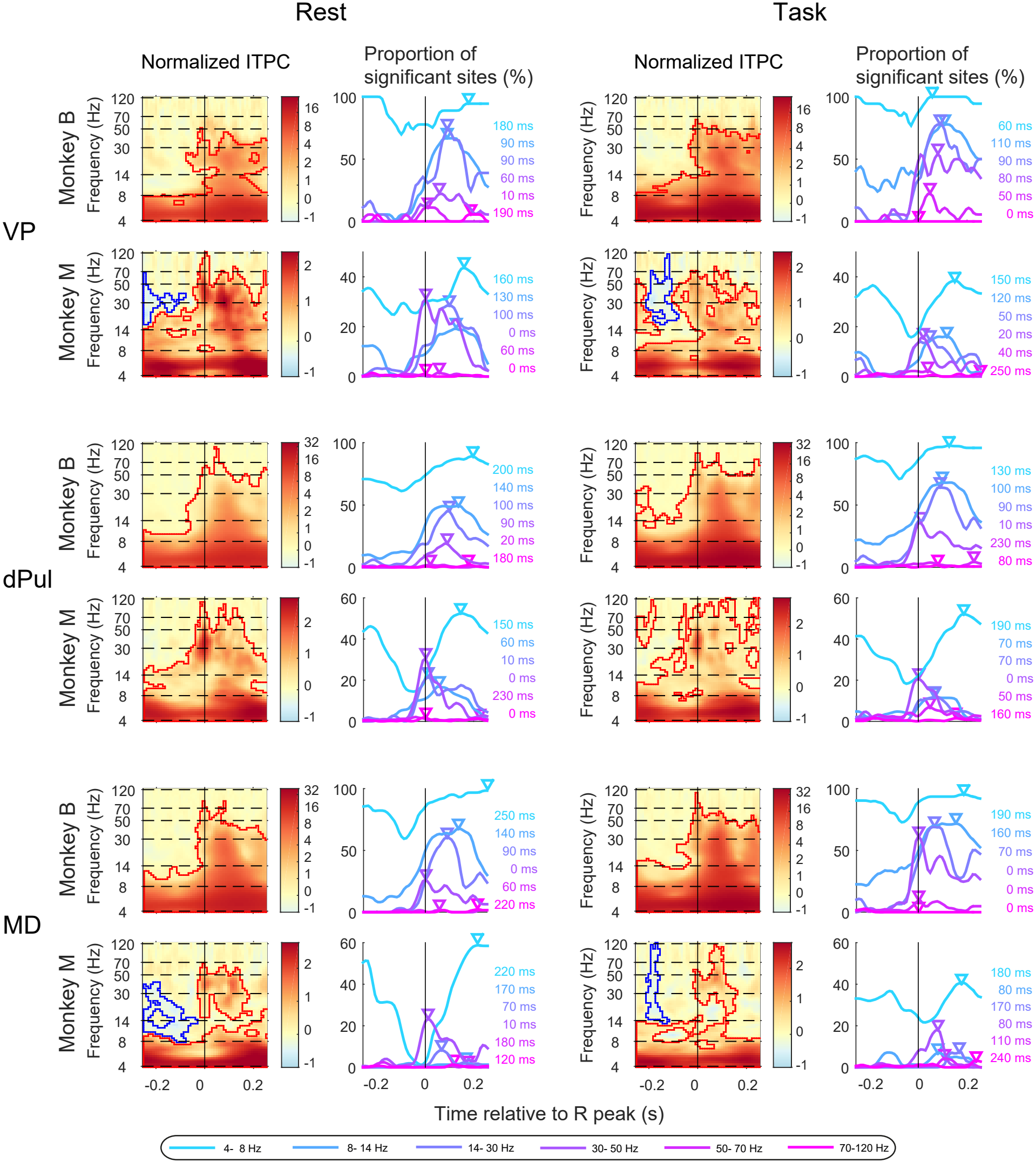
LFP ITPC. Within each nucleus (top to bottom: VP, dPul, MD), monkey B is shown above monkey M. The plots show time–frequency representations of normalized ITPC for Rest (left) and Task (right) and the proportion of sites showing significant difference from surrogate data in each frequency band (θ, 4–8 Hz; α, 8–14 Hz; β, 14–30 Hz; low-γ, 30–50 Hz; mid-γ, 50–70 Hz; high-γ, 70–120 Hz). Warmer colours indicate ITPC increases relative to surrogate ITPC, while cooler colours indicate decreases. Red and blue contours show significant clusters (positive and negative, respectively). Triangles indicate the time of the maximum proportion of modulated sites (after the R-peak) for each frequency band.

FDR-significant contrasts were densest in θ and sparsest in mid-γ and high-γ (θ 12/12, α 9/12, β 11/12, low-γ 7/12, mid-γ 1/12, high-γ 1/12). In 37 of those 41 FDR-significant contrasts, more than half of the sites had higher post-R than pre-R ITPC. Across all 41 contrasts, a mean of 72% of sites were higher post-R (SD = 16, range 34–100; one-sample Wilcoxon signed-rank of these percentages vs 50%, Z = 5.23, p < .001, r = .82, N = 41). Together, these results show that R-peak-locked band-limited ITPC is higher in the post-R than in the pre-R epoch in θ–β across VP, dPul, and MD, with little consistent effect in mid-γ and high-γ (**Table A7**).

Effects of nucleus and condition on band-limited ITPC latency were modest or inconsistent across monkeys (**Table A8**). However, the time course of the percentage of significantly modulated sites suggested that the peak modulation occurred earlier at higher frequencies (**Figure 6**). We tested this statistically at the site level, for significantly modulated sites. Mid-γ and high-γ were excluded a priori from this analysis due to sparseness: they contributed only 201 of 3453 latencies (5.8%; mid-γ n = 126, high-γ n = 75, with only 16 high-γ observations in monkey B). Gaussian GEE models (accounting for repeated observations within recording sites; Rest/Task and nucleus as covariates) showed that the latency decreased with frequency in both monkeys (band rank 1–4: monkey B, β = −23.2 ms/band, χ²(1) = 164.86, p < .001, permutation t(1232) = −15.59, p < .001; monkey M, β = −34.3 ms/band, χ²(1) = 763.52, p < .001, permutation t(2010) = −30.61, p < .001; log_10_-frequency models were concordant, β = −83.0 and −123.6 ms per decade). A sensitivity GEE across all six bands still yielded a negative slope (monkey B β = −17.9, χ²(1) = 99.36, p < .001; monkey M β = −24.8, χ²(1) = 368.79, p < .001), but high-γ medians reversed the θ–low-γ decline (**Figure A12; Table A9**).

In intracranial recordings from human cortex, heartbeat-locked ITPC increased without a corresponding increase in spectral power, and ITPC and power changes were not correlated across sites; this dissociation was taken as evidence for phase resetting of ongoing activity by the heartbeat (Park *et al*., 2018). We therefore asked whether sites with stronger phase locking to the heartbeat also showed a larger heartbeat-locked power change. We restricted this analysis to θ (4–8 Hz), α (8–14 Hz), and β (14–30 Hz), the bands in which post-R ITPC increases were consistent across nuclei (**Table A7**). For each site, ITPC (observed minus surrogate mean) and power (observed divided by surrogate mean) were averaged over the post-R window (100–200 ms) and correlated across sites within sessions (Methods). A positive correlation would indicate that the post-R power increase is at least partly phase-locked to the R-peak; the absence of a correlation would not distinguish non-phase-locked power changes from phase resetting.

Ten of 36 correlations (monkey × condition × nucleus × band) survived FDR correction; nine were positive, and all ten were in dPul or MD and in θ or α (**Table A10**). In monkey B dPul (142 sites, 28 sessions), ITPC and power were positively associated in Rest θ (r = .54, q < .001), Task θ (r = .50, q < .001), and Task α (r = .28, q < .001). In monkey B MD (62 sites, 10 sessions), the association was positive in Rest α (r = .41, q = .006), Task θ (r = .61, q < .001), and Task α (r = .64, q = .002). In monkey M, the positive associations were confined to Task: dPul θ (r = .41, q < .001; 438 sites, 19 sessions), MD θ (r = .49, q < .001), and MD α (r = .60, q < .001; 154 sites, 5 sessions). The one negative association was small (monkey M dPul Task α, r = −.16, q = .04). No correlation survived in VP or in β, in either monkey or condition.

Thus, positive associations were found in 9 of 36 tests, and they were consistently confined to the higher-order nuclei and to the θ and α bands; in monkey M, they occurred only during Task. In dPul and MD, sites with stronger θ and α phase locking showed larger power increases, the pattern expected when a heartbeat-evoked response is added to ongoing activity, rather than the dissociation between phase locking and power reported for human cortex (Park *et al*., 2018).

### Comparison with cue-related responses

Heartbeat-locked modulation was more prevalent and larger in monkey B than in monkey M, especially in MUA. Because in monkey B electrodes were positioned individually to record spiking activity, whereas linear probes with fixed contact spacing sampled sites without such selection in monkey M, this difference could reflect recording technique. To test this, and to compare heartbeat-locked modulation with responses to an external event, we analysed activity aligned to the onset of the visual cue during Task, using the same procedures and the same scaling of population averages (surrogate-normalized response divided by √N, in units of the single-event SD; Methods). The cue appeared during fixation, and in a large fraction of trials the monkey made a visually guided saccade after the reaction time. Cue-aligned activity therefore contains an early visual and a later saccade-related component.

Cue onset evoked LFP responses in all three nuclei in both monkeys. Significant cue-evoked LFP modulation was found at 209/224 sites in monkey B and 574/772 in monkey M (**Figure A13; Figure A14**, first column), compared with 216/224 and 342/772 for heartbeat-evoked LFP during Task (**Table A2**). The response consisted of an early component within about 60–180 ms after cue onset and a later component at about 200–350 ms, consistent with saccade timing. Peak-to-peak amplitudes of the grand-average LFP were ∼0.7–0.9 single-trial SD in monkey B and ∼0.3–0.55 SD in monkey M, about 3–11 times the heartbeat-evoked LFP during Task (∼0.1–0.25 and ∼0.05–0.07 SD; *cf.* **Figure A4**). Significant cue-evoked MUA modulation was found at 159/224 sites in monkey B and 131/772 in monkey M, compared with 129/224 and 42/772 for heartbeat-evoked MUA during Task. In monkey M, cue-evoked MUA modulation was largely confined to VP (51% of sites, vs 9% in dPul and 1% in MD), as was heartbeat-evoked MUA. Task-related MUA increased within about 100–150 ms of cue onset and rose again after about 250 ms, most strongly in VP. Peak MUA responses were ∼0.05–0.15 SD in the nuclei with prevalent modulation, about 1.5–3 times the heartbeat-locked MUA modulation in monkey B and about 4–7 times in VP of monkey M. Cue-locked power changes differed between the animals: in monkey B, θ–α power increased within the first 200 ms and α–β power then decreased, whereas in monkey M power increased from about 130 ms across α to γ frequencies, peaking in the β band at about 200 ms. In both monkeys, ITPC increased at low frequencies throughout the analysis window and extended to about 30–70 Hz between about 50 and 250 ms.

To summarize, in monkey M, cue-related MUA modulation showed a similar pattern as heartbeat-locked MUA modulation: it was present in VP (51% of sites) but nearly absent in dPul (9%) and MD (1%), although both nuclei respond to visual cues and saccades (Watanabe & Funahashi, 2004; Schneider *et al*., 2023). In monkey B, cue-related MUA modulation was prevalent in all three nuclei, as was heartbeat-locked MUA. The sparse MUA modulation in dPul and MD of monkey M therefore most likely reflects the absence of spiking activity at most probe contacts, not an absence of cardiac signals in these nuclei. LFP modulation, which does not depend on spiking activity near the contact, was present in all nuclei of both monkeys for both events. Per event, heartbeat-locked responses were several times smaller than cue-related responses: about 3–11 times in the LFP and about 1.5–7 times in MUA.

## Discussion

### Summary of results

Using multielectrode recordings in awake macaques, we characterized heartbeat-locked local field potentials (heartbeat-evoked potentials, HEPs) and multiunit activity (MUA) in three thalamic nuclei with connections to the central autonomic network: the higher-order dorsal pulvinar (dPul) and mediodorsal thalamus (MD), together with the primary somatosensory ventral posterior nucleus (VP) as a comparison site. Heartbeat-locked LFP responses were prevalent in all three nuclei during both Rest and Task; heartbeat-locked MUA was also present in all three nuclei but infrequent in dPul and MD in one of the monkeys. Responses occurred predominantly after the R-peak, with median latencies of 100–220 ms, and were accompanied by changes in spectral power from θ to high-γ frequencies. Inter-trial phase coherence (ITPC) revealed phase locking to the heartbeat that was strongest in the θ band and weakened towards higher frequencies. In dPul and MD, sites with stronger phase locking often showed larger power increases. Differences between Rest and Task were present but inconsistent across the two animals. The relative timing and frequency profile of these effects largely match human scalp-EEG and intracranial findings. These data show that cardiac signals are present at multiple thalamic levels, including higher-order thalamus with strong connections to classical central autonomic network nodes.

### Heartbeat-locked activity across thalamic nuclei

Heartbeat-locked responses were more prevalent in the LFP than in the MUA in both animals; the R-peak-locked LFP was typically biphasic, whereas the MUA showed post-R-peak increases. For VP, cardiac-related activity has been described previously: VP neurons encode RR-interval variability in cats (Massimini *et al*., 2000); and activity modulated by the cardiac cycle has been reported in 26 of 4481 thalamic cells (0.6%) in humans (Oppenheimer *et al*., 1998). These cells clustered around the ventrocaudal nucleus (Vc, the human homologue of VP). Because the patients were undergoing surgery for tremor or chronic pain, the thalamus was sampled according to clinical needs, and thus MD and pulvinar were not recorded. Most of these neurons were active within 50 ms of peak systolic pressure, and a minority (9/26) earlier or about 150 ms later. These latencies are not directly comparable to ours, because activity was aligned to a pulse signal recorded at the toe rather than to the ECG R-peak and therefore includes the pulse transit time. A recent study in patients with Parkinson’s disease or essential tremor found that ∼17% of Vc neurons increased or decreased their firing with the cardiac cycle (De Falco *et al*., 2024). As in our study, activity was aligned to the ECG R-peak; the mean peak latency was ∼313 ms. In our data, MUA modulation during Rest was most prevalent in VP (61% of sites in monkey B and 35% in monkey M), with median latencies of 120–140 ms. The higher proportion in our study may reflect the larger number of cardiac cycles per site, which increases statistical sensitivity, and the use of multiunit rather than single-unit activity.

Perturbation studies support an interoceptive relay role of VP to insula: in anaesthetized rats, roughly half of 159 VP units responded to combined baroreceptor and noxious somatic input, and reversible blockade of VP abolished more than 70% of the insular baroreceptor response, establishing VP as a functional relay of baroreceptor signals to the insula (Zhang & Oppenheimer, 2000). These results are consistent with tracing studies that identified the parvicellular ventroposterolateral nucleus as an entry point for cardiovascular input to the insular viscerosensory map (Cechetto & Saper, 1987).

For MD, heartbeat-locked neuronal activity has not been reported, yet inactivation, stimulation and lesion studies across rodents and primates implicate it in autonomic control. In rabbits, ∼35% of MD neurons increased firing during Pavlovian heart-rate conditioning, with discharge correlating negatively with conditioned bradycardia and closely mirroring medial prefrontal cortex activity, indicating tight MD–mPFC coupling to the cardiac conditioned response (Chachich *et al*., 1997), and electrical MD stimulation evoked short-latency bradycardia that was abolished by vagotomy or atropine, while surviving prefrontal ablation, implying a subcortical, vagally mediated efferent route (West & Benjamin, 1983). In contrast, in a study in rats, pharmacological disinhibition of MD produced dose-dependent increases in heart rate and blood pressure, suggesting that MD neurons are held under tonic GABAergic restraint (Stotz-Potter & Benarroch, 1998), whereas MD inactivation did not attenuate the cardiac sympathetic afferent reflex, arguing against a direct control of sympathetic efferents (Xu *et al*., 2013). In macaques, MD microstimulation raised heart rate and blood pressure while cytotoxic lesions lowered the heart rate, positioning MD as a limbic–autonomic interface in primates (Méndez *et al*., 2023). Our finding of heartbeat-locked LFP and MUA in MD, at Rest and during a Task, provides direct electrophysiological evidence of heartbeat-locked activity in this nucleus.

The medial pulvinar, the part of the dPul from which most pulvinar sites were recorded, is densely and reciprocally connected with multiple cortical CAN regions including the insula, amygdala, cingulate and prefrontal cortex (Mufson & Mesulam, 1984; Kagan *et al*., 2021). Yet, cardiac-related neural recordings have been lacking in both animals and humans. The indirect evidence is nonetheless suggestive: reduced pulvinar volume has been reported post-mortem and in patients at high risk of sudden death in epilepsy (Wandschneider *et al*., 2015; Allen *et al*., 2019). In addition, fMRI meta-analysis of autonomic challenges implicates the pulvinar (Beissner *et al*., 2013), although such activation could also reflect the pulvinar’s well-documented role in arousal (Coull *et al*., 2004; Setzer *et al*., 2022). Our finding of heartbeat-locked modulation in dPul, comparable in prevalence to that in MD, shows that heartbeat-locked activity is also present in this higher-order thalamic nucleus, not previously implicated electrophysiologically in cardiac signalling.

### Response latencies across nuclei and candidate pathways

VP is a first-order viscerosensory relay driven directly by ascending cardiac/baroreceptor inputs through a short synaptic chain (receptors → NTS → parabrachial nucleus → VP → posterior insula) (Cechetto & Saper, 1987; Oppenheimer & Cechetto, 2016). In contrast, MD and the dorsal pulvinar are higher-order nuclei whose driving inputs arrive mainly from cortex rather than from subcortical afferents, so cardiac signals could reach them from cortical regions such as the insula and prefrontal cortex (Mufson & Mesulam, 1984). We therefore hypothesized that VP would show the earliest and most tightly locked heartbeat-evoked responses, and MD and dPul later and more temporally dispersed responses.

This hypothesis was only partly supported. In monkey B, median latencies of LFP and MUA modulation ranged from 100 to 140 ms and did not differ between nuclei. In monkey M, LFP latencies were shorter in VP than in dPul and MD during Task (medians 100 vs 180 and 200 ms) and longer in MD than in VP and dPul during Rest (220 vs 160 ms). Direct latency comparisons across regions are largely absent from the human literature: intracranial and scalp studies report HEP timing in the ∼100–250 and ∼350–550 ms ranges but do not compare sites (Montoya *et al*., 1993; Park *et al*., 2018). A recent single-neuron study in humans found a mean peak latency of ∼313 ms pooled across thalamic nuclei with no significant difference across the subthalamic nucleus, Vim and Vc (De Falco *et al*., 2024).

Several non-exclusive routes could explain why VP did not consistently lead the higher-order nuclei in terms of latencies. Baroreceptor signals could reach the thalamus via the NTS, which shows structural connectivity to all three nuclei in humans (Forstenpointner *et al*., 2022). Based on these tractography-based connections, cardiac signals could arrive in the three nuclei at comparable times; additional routes through tactile and proprioceptive receptors sensing vascular pulsatility may also contribute (Macefield, 2003). Alternatively, heartbeat-locked corticothalamic feedback, particularly from the insula, which is reciprocally connected with VP, MD and pulvinar (Mufson & Mesulam, 1984; Yeterian & Pandya, 1988), could reach the nuclei nearly synchronously.

A further possibility is the direct, non-synaptic mechanosensitive detection of heartbeat-induced cerebrovascular pressure pulsations by central neurons via mechanosensitive, most likely Piezo2, channels. This was established for olfactory bulb mitral cells (in a rat semi-intact preparation and awake mice), with comparable heartbeat entrainment of firing additionally observed in mouse hippocampus and prefrontal cortex, where a Piezo2 contribution is inferred from channel expression rather than directly demonstrated (Jammal Salameh *et al*., 2024). The peak entrainment latency reported in their paper (∼20 ms past the ECG R-peak, in the olfactory bulb) is, however, far earlier than the median latencies of 100–220 ms observed here, suggesting that fast mechanosensitive sensing might be at most a minor contributor at these thalamic sites, while the slower multisynaptic ascending baroreceptor route matches the timings in our study better.

Our latencies were generally shorter than the late HEP components typically reported in humans. This is expected from the shorter conduction distances in the macaque brain and its roughly twice-faster heart rate, which together compress the cardiac cycle. The higher heart rate additionally required a shorter analysis window than the longer windows used in human studies, to avoid contamination by the adjacent heartbeat.

### Phase locking: evoked responses and phase resetting

A consistent feature across nuclei was a post-R-peak increase in the ITPC that was strongest in the θ band and weakened towards higher frequencies. Low-frequency phase locking is thus a consistent signature of thalamic heartbeat-locked activity, in agreement with intracranial cortical recordings (Park *et al*., 2018) and with LFP recordings from the human anterior thalamus, which showed 7–20 Hz phase alignment lasting ∼400 ms after the R-peak (Simor *et al*., 2025). Our results extend these observations to three functionally distinct thalamic nuclei, during Rest and task performance. At shorter latencies, the ITPC increase extended into the range above 40 Hz, which these earlier studies did not examine.

Phase locking alone does not identify the underlying mechanism. It arises both when the heartbeat resets the phase of ongoing oscillations without changing their amplitude, and equally when an evoked response is added to ongoing activity. The two accounts differ in their prediction for power: phase resetting leaves total power unchanged, whereas an added response increases it. Park and colleagues (Park *et al*., 2018) inferred phase resetting because ITPC increased without a detectable power increase. This condition was not met in our data. Band-limited power was higher after than before the R-peak in most contrasts, from θ through high-γ. Moreover, in dPul and MD, sites with stronger θ and α phase locking showed larger power increases, in both monkeys (in monkey M during Task only). This is the pattern expected when the post-R power increase is at least partly phase-locked. Thalamic heartbeat-locked responses therefore include an evoked component and cannot be attributed to phase resetting alone. The absence of ITPC–power correlations in VP and in the β band is not evidence for phase resetting alone, since no correlation is equally expected when power changes are not phase-locked or when response strength varies little across sites.

Several factors may explain why we observed power increases whereas Park and colleagues did not. Our site-level surrogate tests, based on thousands of cardiac cycles per site, are more sensitive than a test on the grand average across sites. We also recorded monopolar LFPs, whereas bipolar derivations attenuate signals common to neighbouring contacts, whether volume-conducted or neural. The higher heart rate of macaques also places the second and third harmonics of the cardiac rhythm (∼4.5 and ∼6.8 Hz) within the θ band, thus θ power and phase may partly reflect the periodicity of the cardiac cycle itself. Finally, thalamic and cortical responses may genuinely differ. Our analyses do not separate these possibilities, and they do not quantify what fraction of the power increase is phase-locked. A phase-resetting contribution alongside the evoked component therefore remains possible; resolving this will require separating phase-locked from non-phase-locked power at each site.

### Task- and state-dependent effects

Differences between Task and Rest were present but were not consistent across the two monkeys: heartbeat-locked modulation was more prevalent during Task in monkey B, and similar or less prevalent during Task in monkey M compared to Rest. In the human literature, task and attention effects on the HEP are also inconsistent. Higher HEP amplitudes were reported during interoceptive attention and successful perceptual detection (Montoya *et al*., 1993; Park *et al*., 2014; Petzschner *et al*., 2019; Al *et al*., 2020), while a recent study showed that such effects can disappear once heartbeat-unrelated EEG activity is properly controlled with surrogate procedures (Steinfath *et al*., 2025). A clearer state dependence has been reported in the human anterior thalamus, where HEP and β–low-γ power were significantly different during phasic REM relative to tonic REM and wakefulness (Simor *et al*., 2025). The weaker and less consistent task-related modulation we observed might reflect the more subtle contrast between cognitive engagement and idling compared with these pronounced physiological shifts between sleep states.

Unlike instructed rest in humans, our rest condition was task-free but otherwise uncontrolled. Thus, the two animals may have adopted different strategies. For example, one could have eagerly waited to resume the task while the other rested more fully. Both animals showed only a slight heart-rate increase during the Task (∼1–2 bpm), suggesting that task-related arousal did not differ dramatically, but since we did not record pupil size or respiration, we could not index arousal directly or account for respiratory modulation of cardiac and neural activity (Zelano *et al*., 2016; De Falco *et al*., 2024; Kingir *et al*., 2026). Since HEP amplitude is known to depend on factors such as cortisol, arousal and motivation (Schulz *et al*., 2013; Petzschner *et al*., 2019), differences in arousal or engagement between the animals are a plausible source of the divergent Task–Rest effects.

### Neural origin of the signals

A central concern in HEP research is whether heartbeat-locked signals reflect neural activity or cardiac field and pulsation artefacts. Several observations in our study argue for a neural contribution. First, heartbeat-locked modulation was present in MUA, a measure of local population spiking in the 300–6000 Hz range, and its latency (medians 110–170 ms) is not that of a volume-conducted cardiac field, which coincides with the R-peak. Second, the amplitude and even the polarity of the evoked LFP differed between sites recorded within 1–3 mm of each other, whereas a volume-conducted field or a common pulsation artefact should affect neighbouring sites similarly. Third, the prevalence of MUA modulation differed between nuclei, and the relationship between phase locking and power was specific to nucleus and frequency band.

At the same time, the surrogate procedure we used controls for chance alignment and slow drifts, but not for artefacts that are themselves locked to the heartbeat. The demonstration that cardiac pulsations can directly drive neuronal responses (Jammal Salameh *et al*., 2024) indicates that pulsation-related signals can themselves be neural, including at sites not classically assigned to the CAN (Benarroch, 1993; Ferraro *et al*., 2022). Furthermore, pulsation artefacts follow the R-peak with a delay and, like evoked neural responses, are phase-locked and add power (Kern *et al*., 2013). The power changes and the positive ITPC–power correlations reported here are therefore compatible with a neural evoked response but do not by themselves exclude an artefact contribution to the LFP, particularly because our recordings were monopolar. The heartbeat-locked MUA remains the strongest evidence for a neural origin.

### Limitations and future directions

Several limitations should be considered. The proportion of sites with heartbeat-related MUA modulation was higher in monkey B than in monkey M, most likely because of the recording technique: electrodes were positioned individually to isolate spiking activity in monkey B, whereas multi-site linear probes with fixed contact spacing were used in monkey M. Proportions should therefore be compared between nuclei within an animal rather than between animals. The LFP was recorded monopolarly, thus a contribution of volume-conducted or pulsation-related signals cannot be entirely excluded, and total power was not separated into phase-locked and non-phase-locked components. This leaves the relative contributions of evoked responses and phase resetting open. As noted above, the absence of pupil and respiration measures limited our ability to separate arousal- and breathing-related contributions.

Several extensions would clarify the underlying circuitry. Aligning responses to the cerebral pulse-pressure wave, measured for example with transcranial Doppler or an arterial pressure line, rather than to the ECG R-peak would help distinguish direct mechanosensitive from ascending neural pathways. Simultaneous thalamic, insular and NTS recordings with directionality analysis would test whether thalamic cardiac-locked activity leads or lags cortex, and adding respiratory and pupillometric measures would disentangle cardiac, respiratory and arousal influences (Kluger *et al*., 2021; Menuet *et al*., 2025; Kingir *et al*., 2026). Finally, trial-by-trial analysis linking cardiac phase to behaviour, together with targeted perturbations of these nuclei, would help establish their functional contribution to interoceptive processing.

## Additional Information

### Data availability statement

All code used for the analyses as well as the preprocessed data will be available at https://github.com/dagdpz/Sasani_et_al_heart_MUA_LFP_paper and https://doi.org/10.5281/zenodo.24287448.

### Author contributions

**SSG:** Formal analysis, Software, Visualization, Writing – original draft, Writing – review & editing.

**LS:** Data curation, Formal analysis, Software, Visualization, Writing – original draft, Writing – review & editing.

**KK:** Conceptualization, Data curation, Formal analysis, Investigation, Methodology, Writing – review & editing.

**LNV:** Conceptualization, Data curation, Investigation, Formal analysis, Writing – review & editing.

**MB:** Conceptualization, Funding acquisition, Writing – review & editing.

**IK:** Conceptualization, Formal analysis, Methodology, Project administration, Software, Supervision, Visualization, Writing – original draft, Writing – review & editing.

**MW:** Conceptualization, Formal analysis, Funding acquisition, Project administration, Writing – original draft, Writing – review & editing.

## Acknowledgements

We thank Daniela Lazzarini, Sina Plümer, and Klaus Heisig for technical support. We also thank Catherine Tallon-Baudry, Henry Evrard, Stefan Treue, Alexander Gail, the Cognitive Neurology Group members, the Decision and Awareness Group members, and the Cognitive Neuroscience Laboratory for helpful discussions. This work was supported by the German Research Foundation DFG – RTG 2824 (M.B. and M.W.) and the Else Kröner-Fresenius Foundation (M.B. and M.W.).

