## Appendix for "Heartbeat-evoked activity in primary and higher-order thalamic nuclei in awake macaques"

#### List of Appendix Figures


Figure A1. Recording sites in coronal chamber-normal MRI sections.

Figure A2. Surrogate normalization steps for data including 2–4 Hz.

Figure A3. Mean heart rate per session.

Figure A4. Population average time courses of R-peak-related modulation in evoked LFP and MUA.

Figure A5. Site-level overlap of heartbeat-evoked LFP and MUA modulation.

Figure A6. Heartbeat-locked modulation prevalence by recording session.

Figure A7. Heartbeat-evoked modulation latency by nucleus and signal.

Figure A8. Site-level change in cluster-corrected significant time-bin counts of evoked LFP and MUA around R-peak.

Figure A9. Pre–post changes in the number of significant bins by recording session.

Figure A10. Pre-R versus post-R band-limited power across frequency bands.

Figure A11. Pre-R versus post-R band-limited ITPC across frequency bands.

Figure A12. ITPC modulation latency as a function of frequency band.

Figure A13. Prevalence of cue-locked modulation.

Figure A14. Cue-locked responses during Task.


#### List of Appendix Tables


Table A1. LFP–MUA co-modulation association statistics.

Table A2. Between-nucleus differences in modulation prevalence.

Table A3. Heartbeat-evoked modulation latency (LFP and MUA).

Table A4. Pre-R versus post-R significant time-bin counts in evoked LFP and MUA.

Table A5. Pre-R versus post-R band-limited LFP power.

Table A6. Band-limited LFP power modulation latency.

Table A7. Pre-R versus post-R band-limited LFP inter-trial phase coherence (ITPC).

Table A8. Band-limited LFP ITPC modulation latency.

Table A9. ITPC modulation latency as a function of frequency.

Table A10. Within-session association of band-limited ITPC and power.

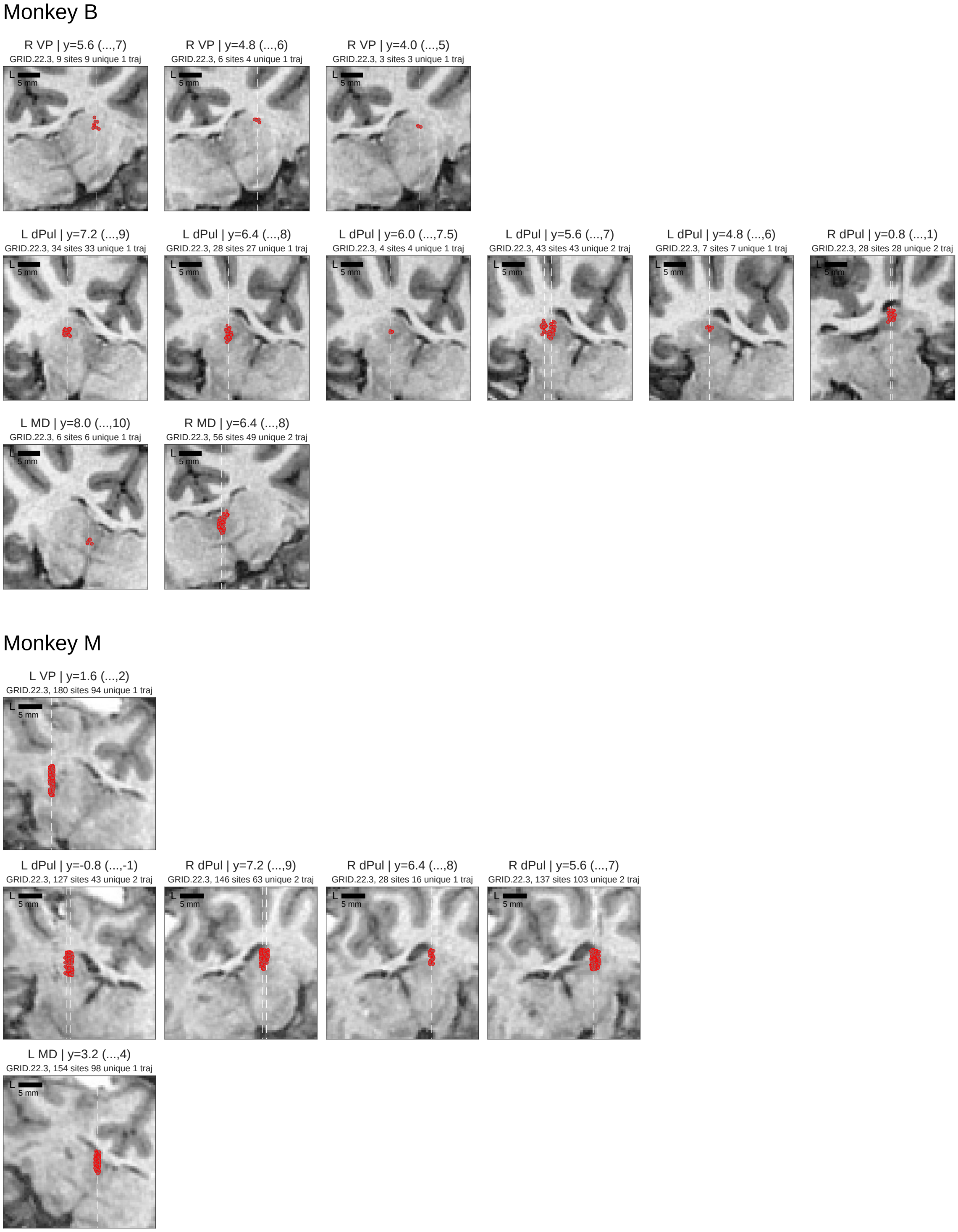


**Figure A1. Recording sites in coronal chamber-normal MRI sections.** Monkey B is shown above and monkey M below. Each panel is one coronal section, labelled with hemisphere (L or R), nucleus (VP, dPul or MD) and the section's y coordinate: its anterior–posterior position relative to the chamber center. The number in parentheses is the y coordinate of the grid hole. Within each nucleus, sections are ordered from anterior to posterior. Panel titles also give the number of recording sites and of trajectories (traj; one or more penetrations through the grid hole at a given x coordinate in that y coordinate). Red circles are recording sites. Scale bar, 5 mm.

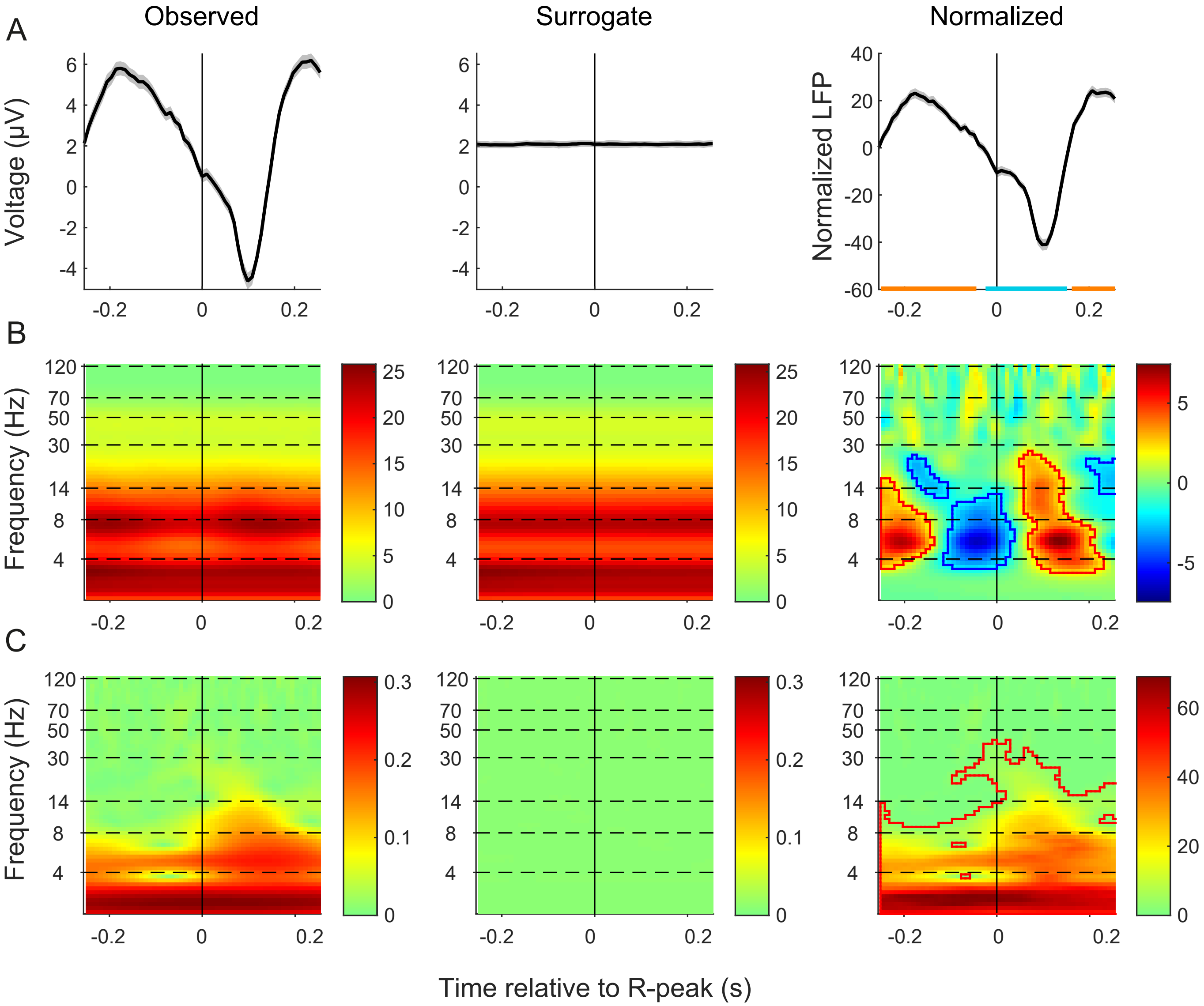


**Figure A2. Surrogate normalization steps for data including 2–4 Hz.** (A–C) Evoked LFP (A), power (B), ITPC (C). Conventions as in Figure 2B–D.

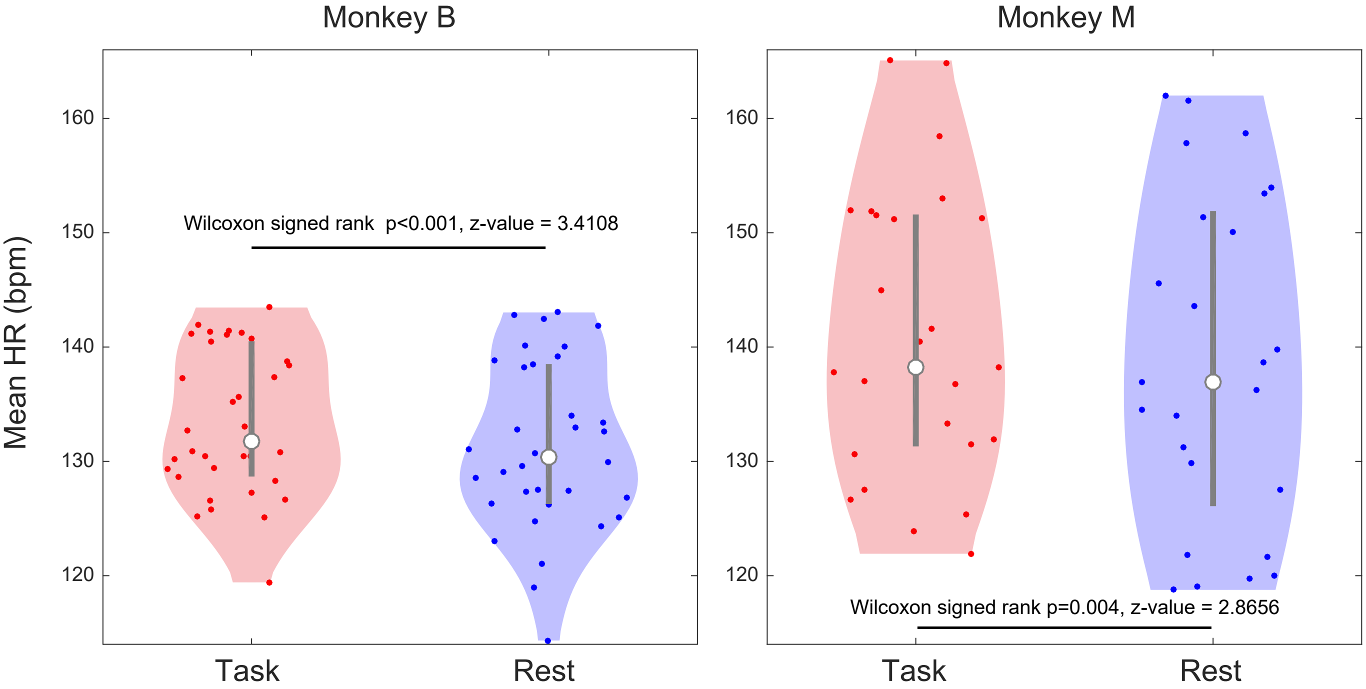


**Figure A3. Mean heart rate per session.** Mean heart rate (HR) per session, in beats per minute (bpm), for Task and Rest in monkey B (left) and monkey M (right). Red dots are Task sessions (monkey B: median 132 bpm, 2.5th–97.5th percentiles 121–143; monkey M: median 138 bpm, 2.5th–97.5th percentiles 122–165) and blue dots are Rest sessions (monkey B: median 130 bpm, 2.5th–97.5th percentiles 116–143; monkey M: median 137 bpm, 2.5th–97.5th percentiles 119–162). White dots are medians; bars are the 25th–75th percentiles. Monkey B, 34 sessions; monkey M, 25 sessions.

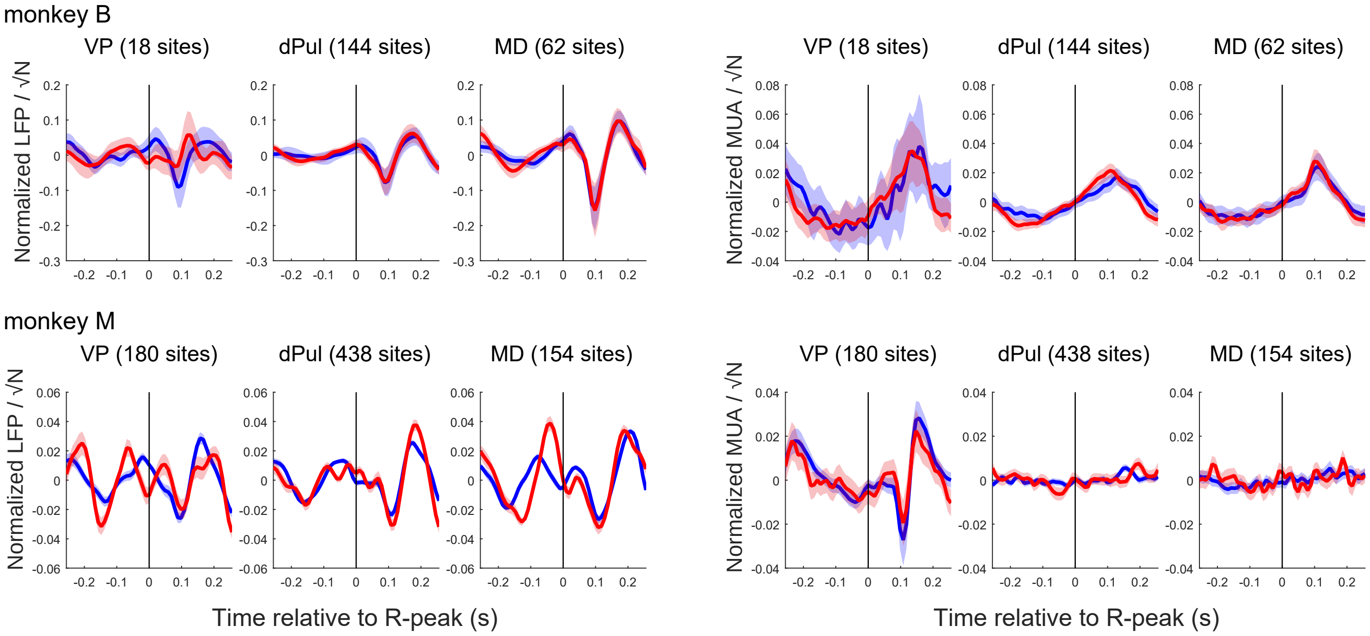


**Figure A4. Population average time courses of R-peak-related modulation in evoked LFP and MUA.** Grand averages across sites in each nucleus (columns) for monkey B (top) and monkey M (bottom); left, evoked LFP; right, MUA. Red, Task; blue, Rest; shaded areas, 95% confidence intervals across sites. Y-axis: surrogate-normalized response divided by $\sqrt{N}$, where N is the number of valid R-peaks contributing to each site’s average, counted separately for Rest and Task. Because each surrogate is an average over N R-peaks, the surrogate SD decreases with $\sqrt{N}$, and the surrogate-normalized response increases with the number of R-peaks for a response of a given size. Dividing by $\sqrt{N}$ removes this dependence and expresses the response in units of the single-event standard deviation, so that sites and conditions with different numbers of R-peaks are comparable (Methods).

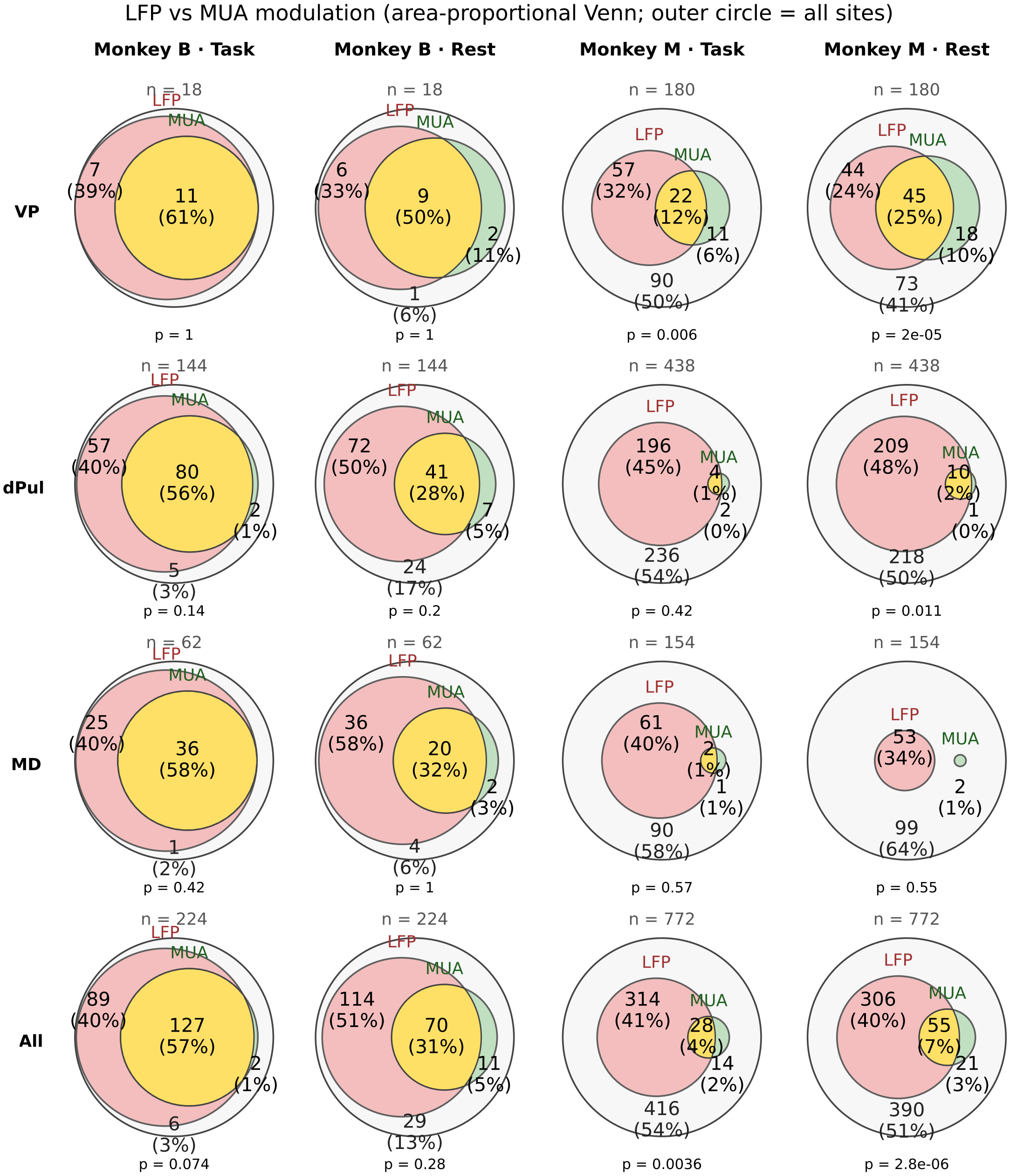


**Figure A5. Site-level overlap of heartbeat-evoked LFP and MUA modulation.** Area-proportional Venn diagrams of cluster-corrected heartbeat-evoked modulation in local field potential (LFP) versus multiunit activity (MUA). Each recording site was classified as modulated or not in each signal, irrespective of the sign of the modulation. Columns are monkey × condition (B · Task, B · Rest, M · Task, M · Rest). Rows are thalamic target (ventral posterior, VP; dorsal pulvinar, dPul; mediodorsal, MD) and a pooled-nucleus row (All). The grey outer circle represents all sites in that stratum (n given above each diagram). Pink = LFP modulated, green = MUA modulated, yellow = both modulated; the unfilled remainder of the outer circle is neither. Region labels are site counts with the corresponding percentage of n. Circle areas are proportional to these counts. The p-value under each diagram is the uncorrected two-sided Fisher exact test of LFP–MUA association. Benjamini–Hochberg FDR was applied across the 12 nucleus-specific tests (VP, dPul, MD × 2 monkeys × 2 conditions); the All row reuses the same sites and was not entered into FDR. Site counts: B, VP 18, dPul 144, MD 62, All 224; M, VP 180, dPul 438, MD 154, All 772. Full cell counts and statistics are in Table A1.

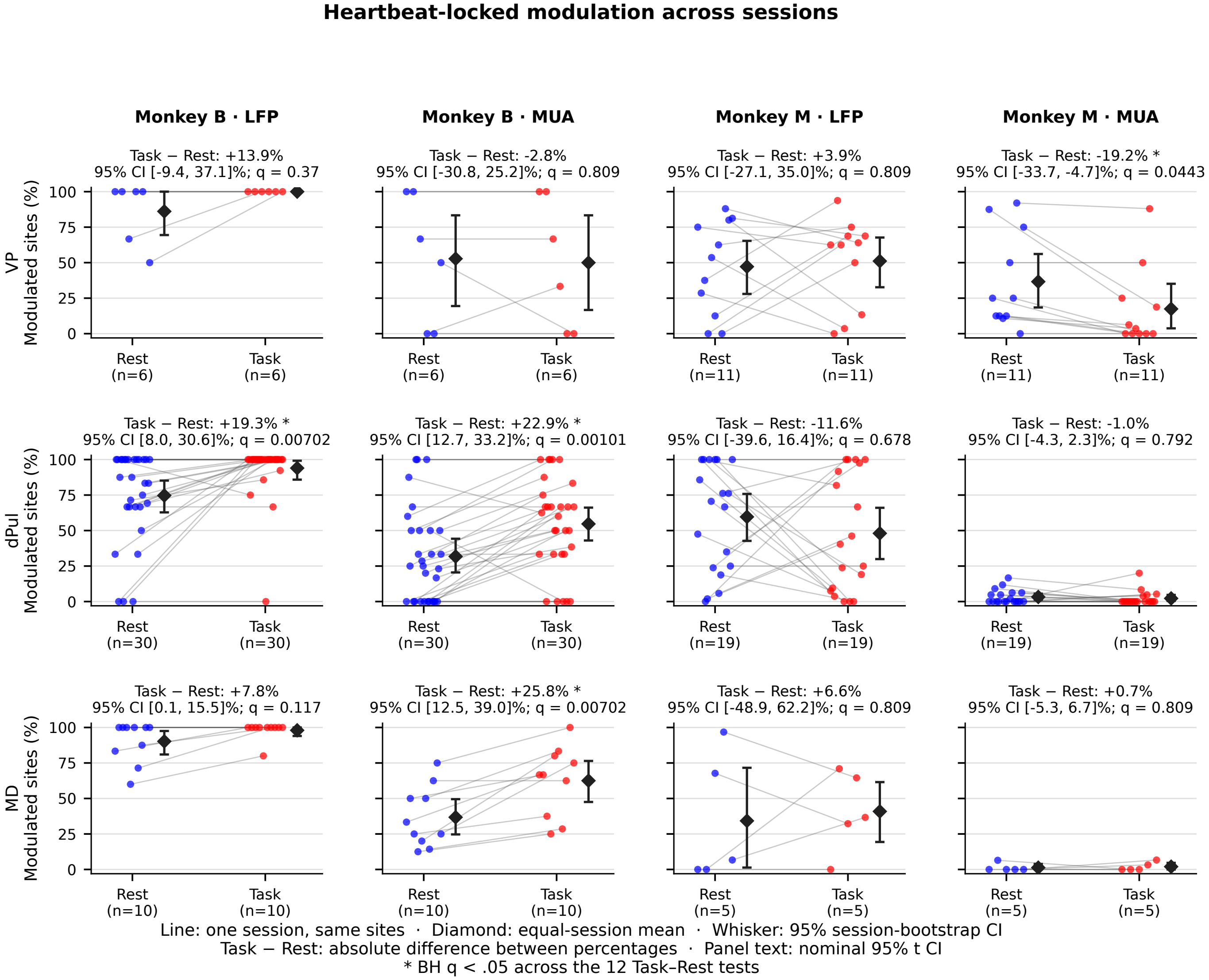


**Figure A6. Heartbeat-locked modulation prevalence by recording session.** Each line connects Rest and Task prevalence among the same sites in one session, with separate panels for each monkey (B, Bacchus; M, Magnus), nucleus, and signal. Prevalence is the percentage of sites classified as significantly modulated in each condition (Figure A5 criterion). Diamonds show equal-session means; whiskers show 95% percentile bootstrap confidence intervals from 10,000 resamples of recording sessions. Panel annotations give the mean paired Task-minus-Rest difference and its unadjusted 95% t confidence interval in percentage points (displayed as %), and the Benjamini–Hochberg q-value. Stars mark two-sided paired t-tests with Benjamini–Hochberg $q < .05$ across the 12 Task–Rest comparisons. Values below the x-axis give the number of paired sessions.

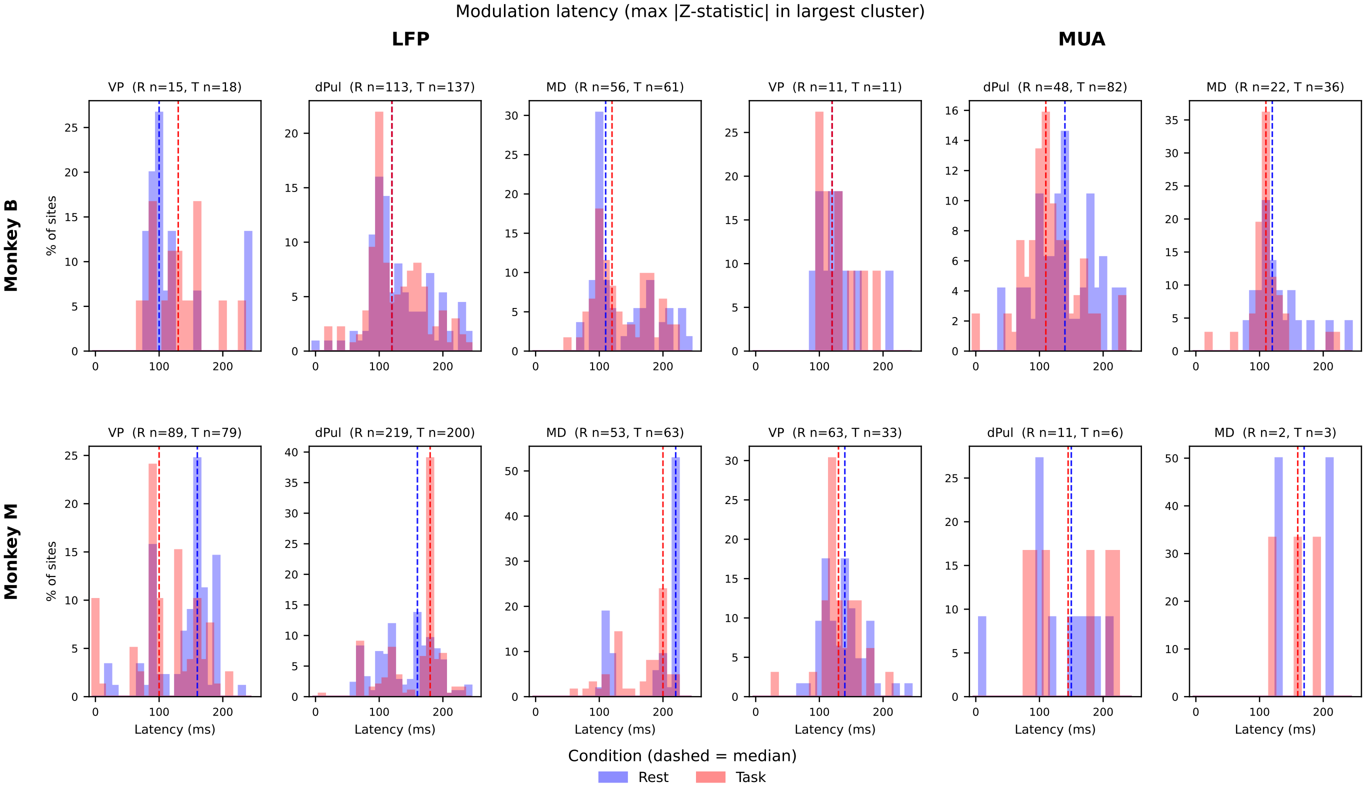


**Figure A7. Heartbeat-evoked modulation latency by nucleus and signal.** Distributions of heartbeat-evoked modulation latency for significantly modulated sites, defined as the time of the maximum absolute Z-test statistic within the largest significant cluster (ms relative to the R-peak). Layout as in Figure 4: monkey B (top) and monkey M (bottom); LFP (left three columns) and MUA (right three columns) for VP, dPul, and MD. Within each panel, Rest (blue) and Task (red) histograms show the percentage of modulated sites in 10-ms bins; dashed vertical lines mark condition medians. Panel titles give Rest (R) and Task (T) sample sizes. Full descriptive and omnibus statistics are in Table A3.

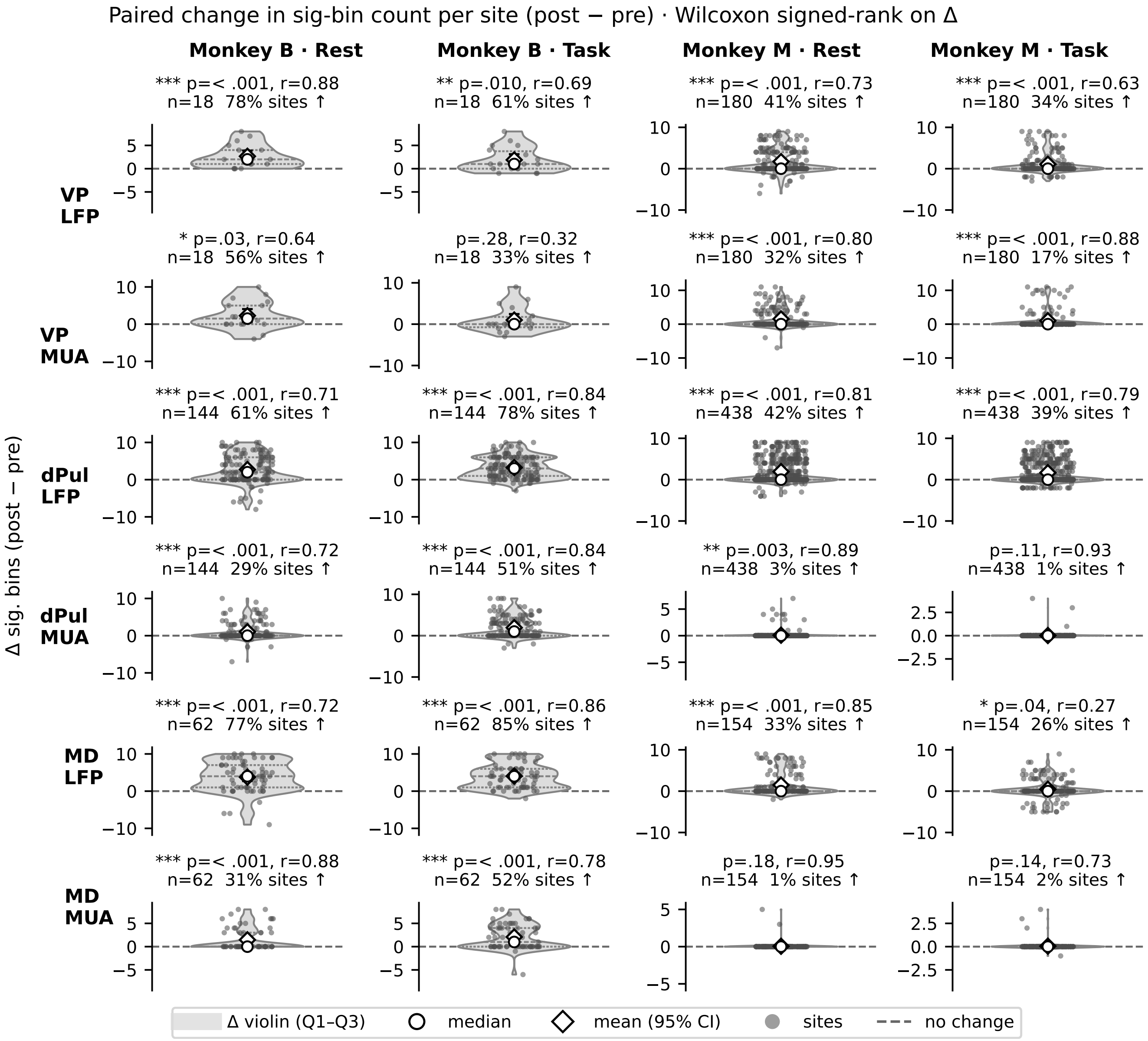


**Figure A8. Site-level change in cluster-corrected significant time-bin counts of evoked LFP and MUA around R-peak.** Paired change in the number of 10-ms time bins belonging to a cluster-corrected significant cluster of evoked LFP or MUA, per thalamic recording site, between the pre-R and post-R epochs. For each site, we counted significant time bins in the pre-R window (−100 to 0 ms relative to R-peak) and the post-R window (+100 to +200 ms), separately during Rest and Task. Analyses were stratified by monkey (B, $n = 224$ sites; M, $n = 772$ sites), thalamic target (VP, dPul, MD), and signal type. The grid is six rows (VP, dPul, and MD × LFP and MUA) and four columns (B · Rest, B · Task, M · Rest, M · Task). Each panel shows the paired difference Δ = post-R − pre-R bin count. Violin plots summarize the distribution of Δ (quartiles shown); open circles mark individual sites; the filled circle marks the median and the diamond the mean with a 95% bootstrap confidence interval; the horizontal dashed line indicates no change ($\Delta = 0$). Panel titles report the Wilcoxon signed-rank test (p, uncorrected), matched-pairs effect size r, site count n, and the percentage of sites with Post-R > Pre-R. Asterisks denote uncorrected significance (* $p < .05$, ** $p < .01$, *** $p < .001$). Site counts per nucleus: B — VP 18, dPul 144, MD 62; M — VP 180, dPul 438, MD 154. Inferential statistics are in Table A4.

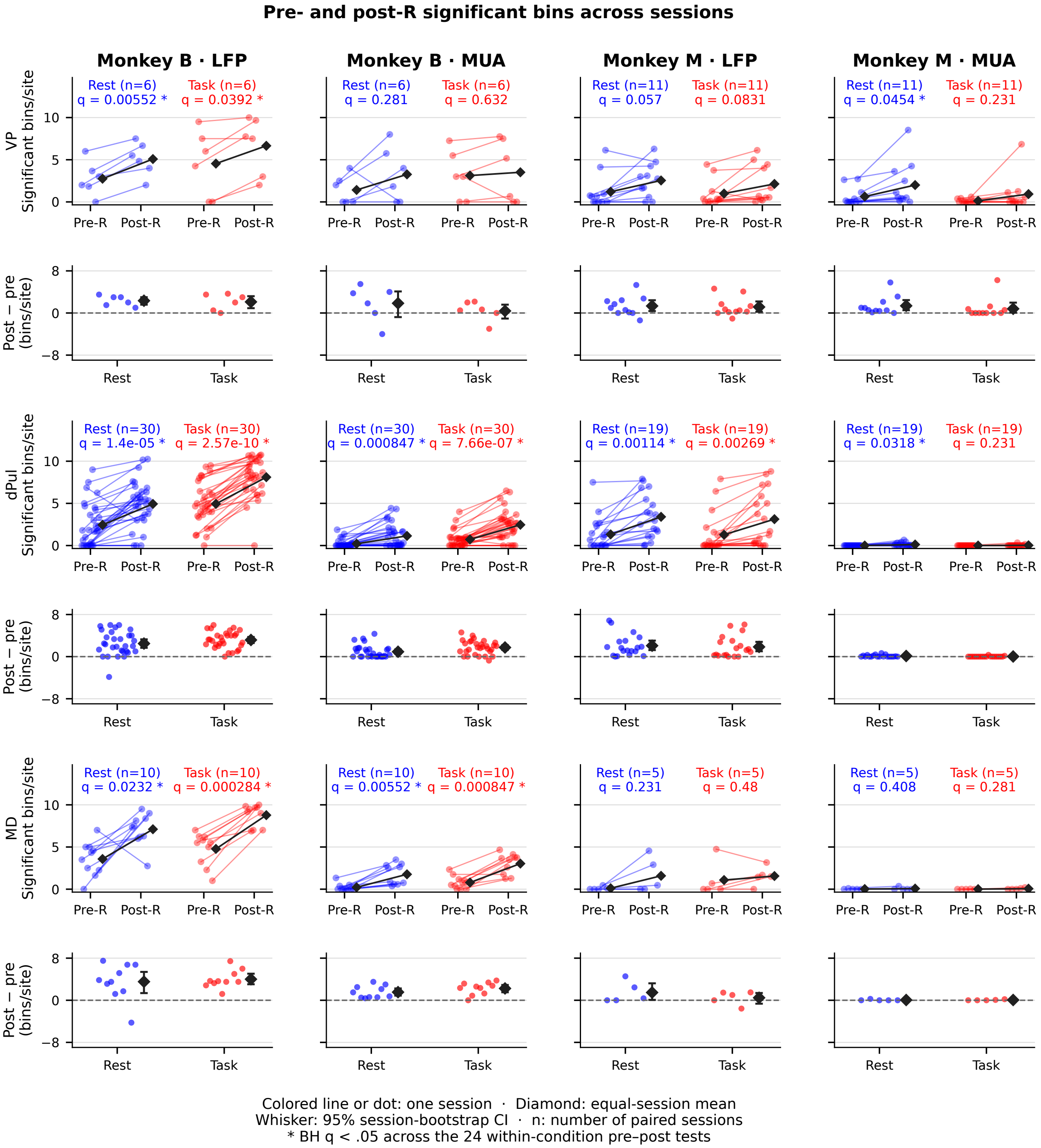


**Figure A9. Pre–post changes in the number of significant bins by recording session.** Panels are grouped by monkey, nucleus, and signal. In the upper panels, each line connects the pre-R and post-R mean counts of significant bins per site for the same sites in one session, in Rest (blue) or Task (red). In the lower panels, each dot shows one session's post-R minus pre-R change in significant bins per site for the indicated condition. Diamonds show equal-session means; whiskers show 95% percentile bootstrap confidence intervals from 10,000 resamples of recording sessions. Labels above each pre–post pair give the number of paired sessions and the Benjamini–Hochberg-adjusted q-value for a two-sided paired t-test across sessions. Stars mark $q < .05$ across the 24 within-condition pre–post tests.

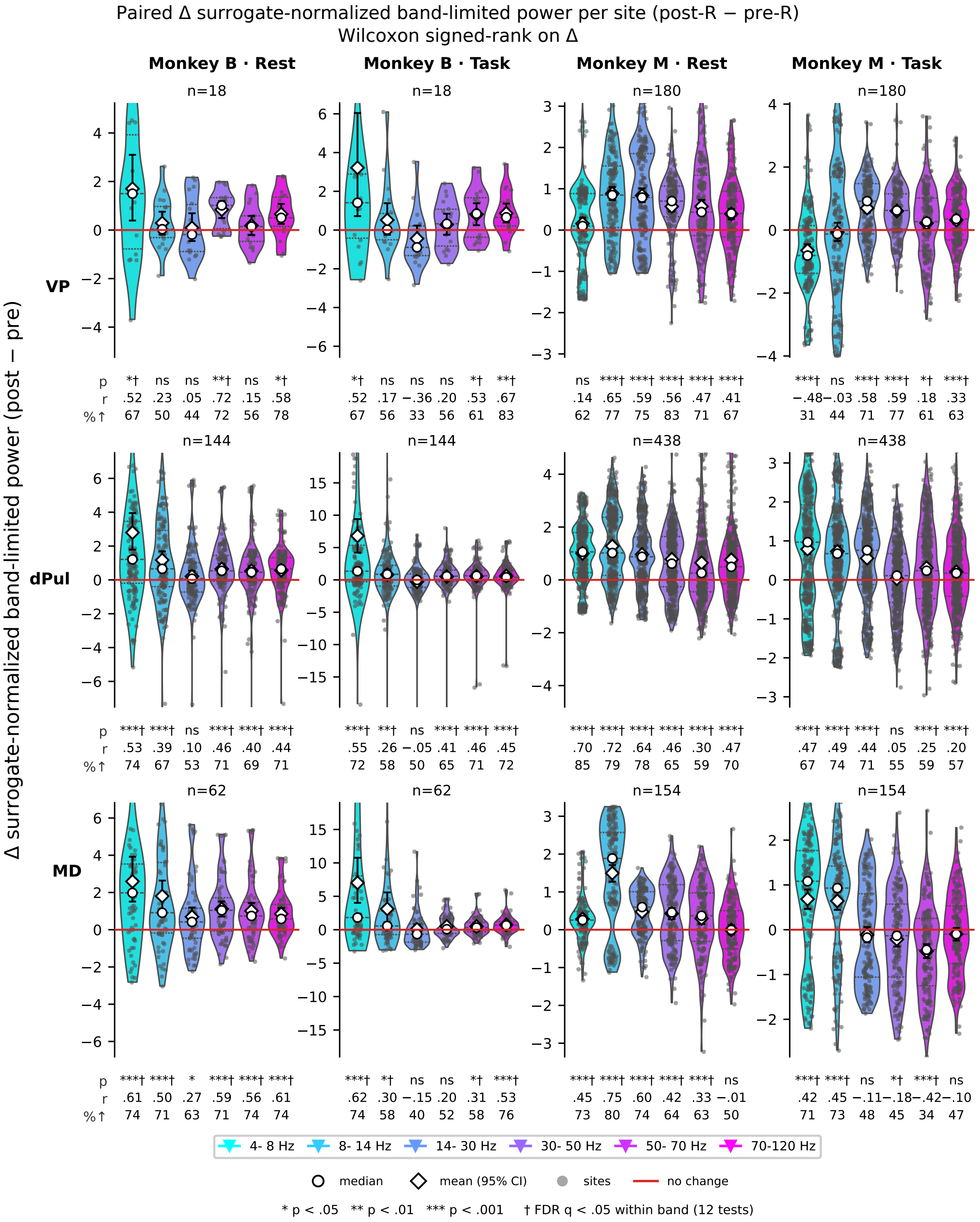


**Figure A10. Pre-R versus post-R band-limited power across frequency bands.** Paired change (post-R − pre-R) in surrogate-normalized band-limited power at each thalamic site. Rows: VP, dPul, MD. Columns: monkey × Rest/Task. Within each panel the six frequency bands (4–8 through 70–120 Hz) are plotted side by side. Violins show the Δ distribution (inner bars: quartiles); points are individual sites; circle = median; diamond = mean with 95% bootstrap CI. Below each band: Wilcoxon stars (* $p < .05$, ** $p < .01$, *** $p < .001$), Rosenthal’s effect size $r$, and % of sites with post-R > pre-R. Dagger = Benjamini–Hochberg FDR $q < .05$ within that band (12 tests). Inferential statistics are in Table A5.

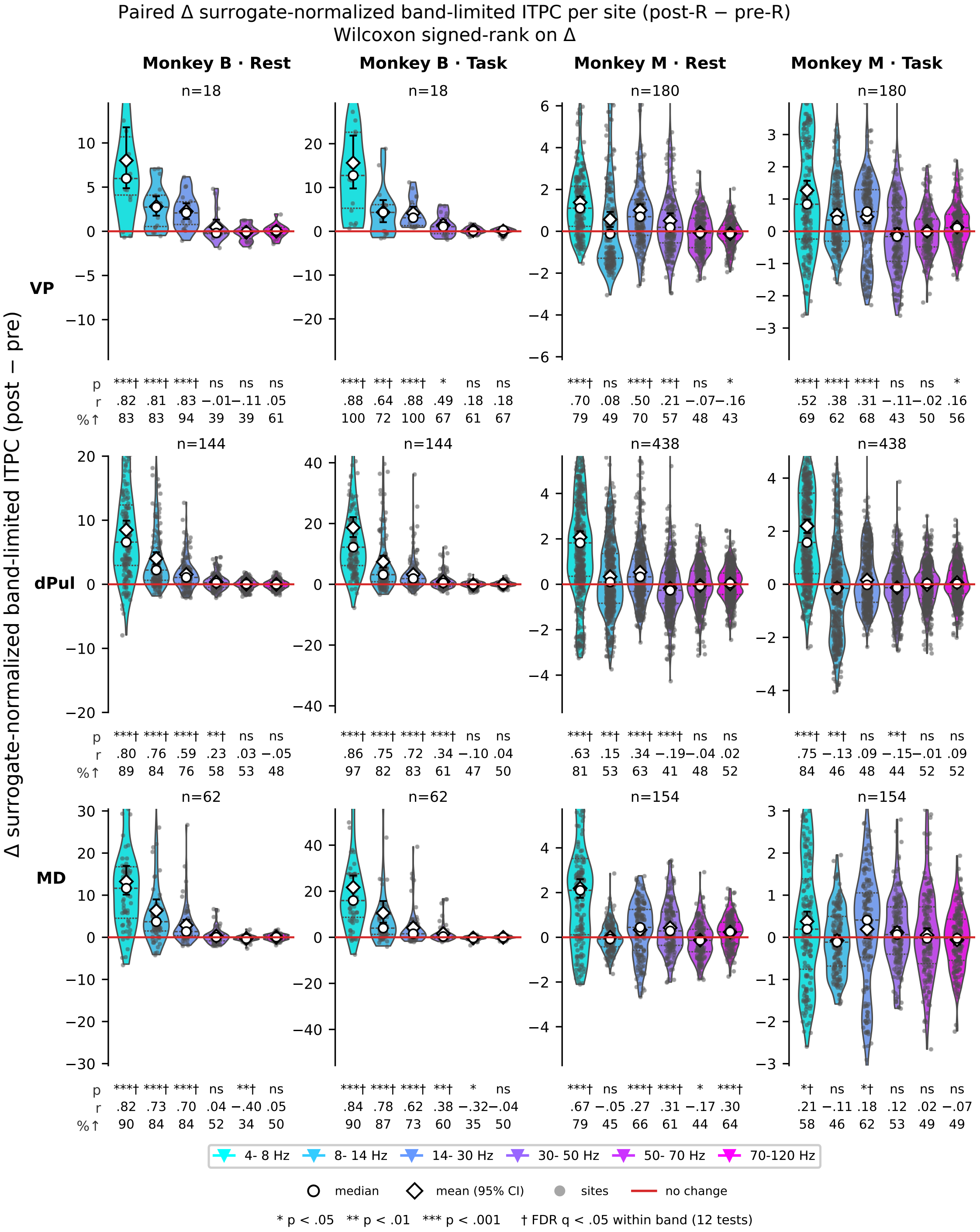


**Figure A11. Pre-R versus post-R band-limited ITPC across frequency bands.** Paired change (post-R − pre-R) in surrogate-normalized band-limited inter-trial phase coherence (ITPC) at each thalamic site. Rows: VP, dPul, MD. Columns: monkey × Rest/Task. Within each panel the six frequency bands (4–8 through 70–120 Hz) are plotted side by side. Violins show the Δ distribution (inner bars: quartiles); points are individual sites; circle = median; diamond = mean with 95% bootstrap CI. Below each band: Wilcoxon stars (* $p < .05$, ** $p < .01$, *** $p < .001$), Rosenthal’s effect size $r$, and % of sites with post-R > pre-R. Dagger = Benjamini–Hochberg FDR $q < .05$ within that band (12 tests). Inferential statistics are in Table A7.

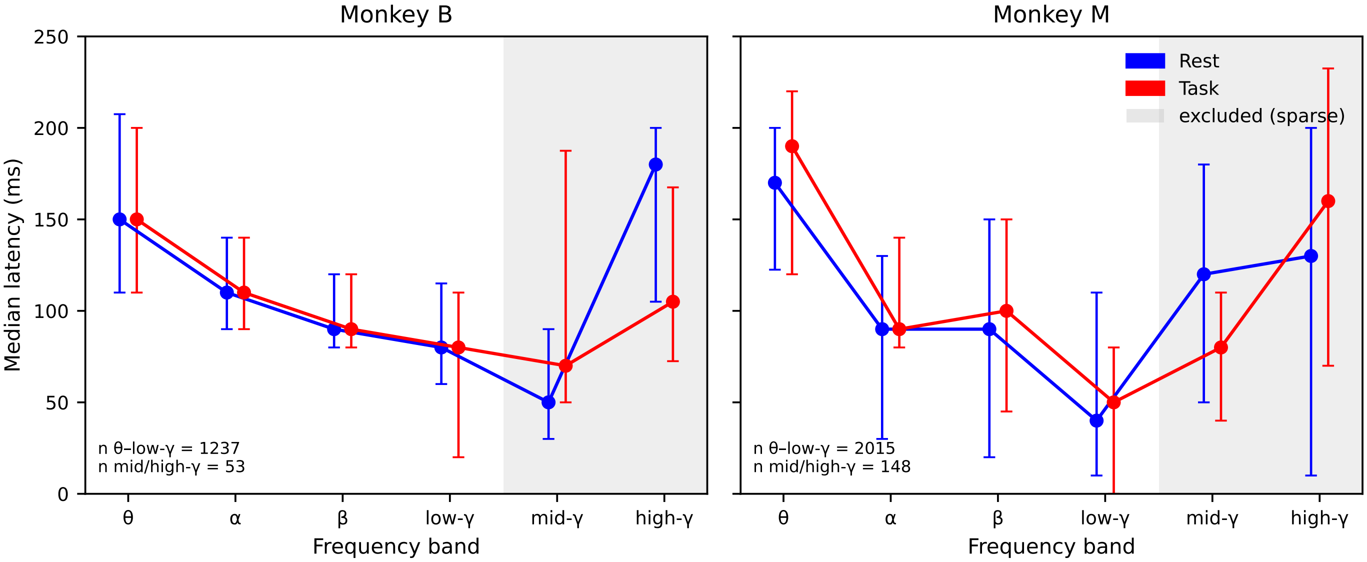


**Figure A12. ITPC modulation latency as a function of frequency band.** Median (circle) and interquartile range (error bars, Q1–Q3) of site-level ITPC modulation latency (time of the maximum absolute test statistic within the largest significant cluster) versus frequency band. Left, monkey B; right, monkey M. Rest and Task are plotted with a small horizontal offset. Shaded region: mid-$\gamma$ and high-$\gamma$, excluded from the primary $\theta$–low-$\gamma$ slope because of sparse significant-cluster counts. n in each panel is the number of site × Rest/Task latencies in $\theta$–low-$\gamma$ versus mid/high-$\gamma$. Inferential statistics are in Table A9.

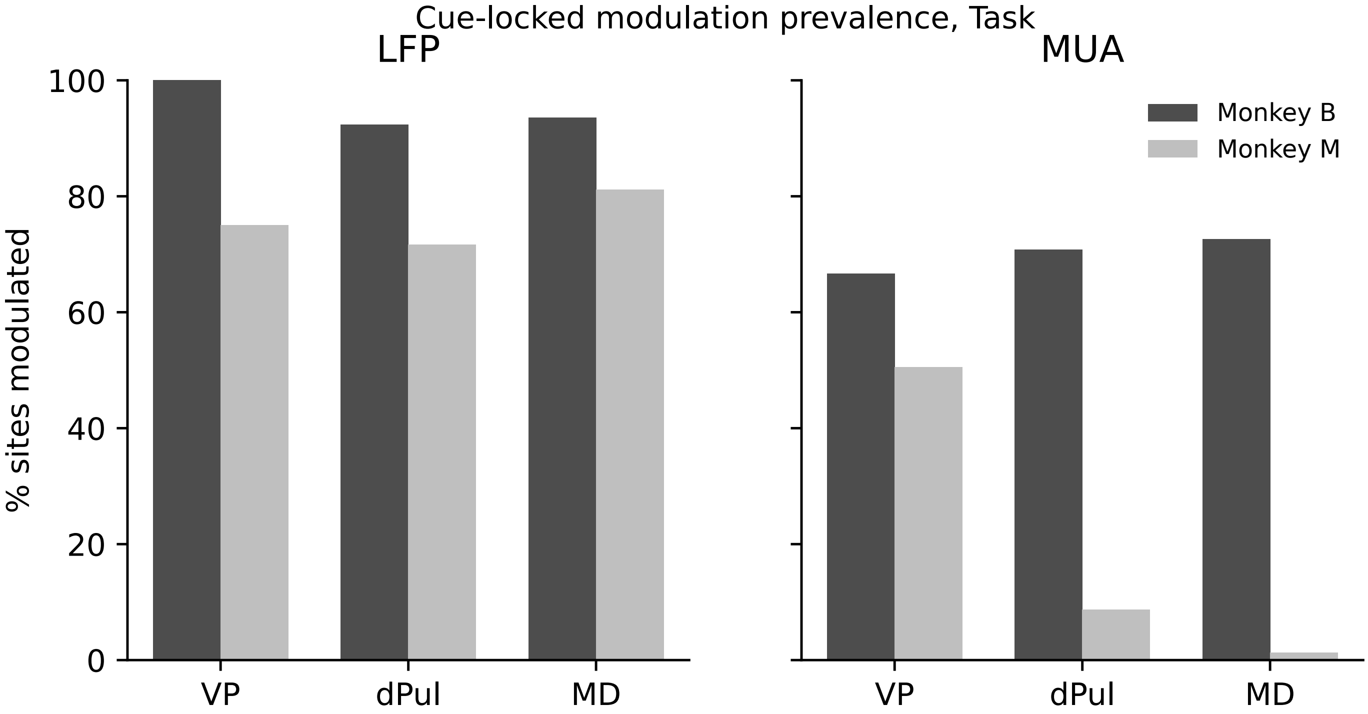



**Figure A13. Prevalence of cue-locked modulation.** Percentage of sites with significant cue-locked modulation of the evoked LFP (left) and MUA (right) during Task, in each nucleus (VP, dPul, MD), for monkey B (dark grey) and monkey M (light grey). Significance was determined at the single-site level with the same cluster-corrected surrogate test used for R-peak-locked responses, applied to activity aligned to cue onset, within 0–400 ms after cue onset.

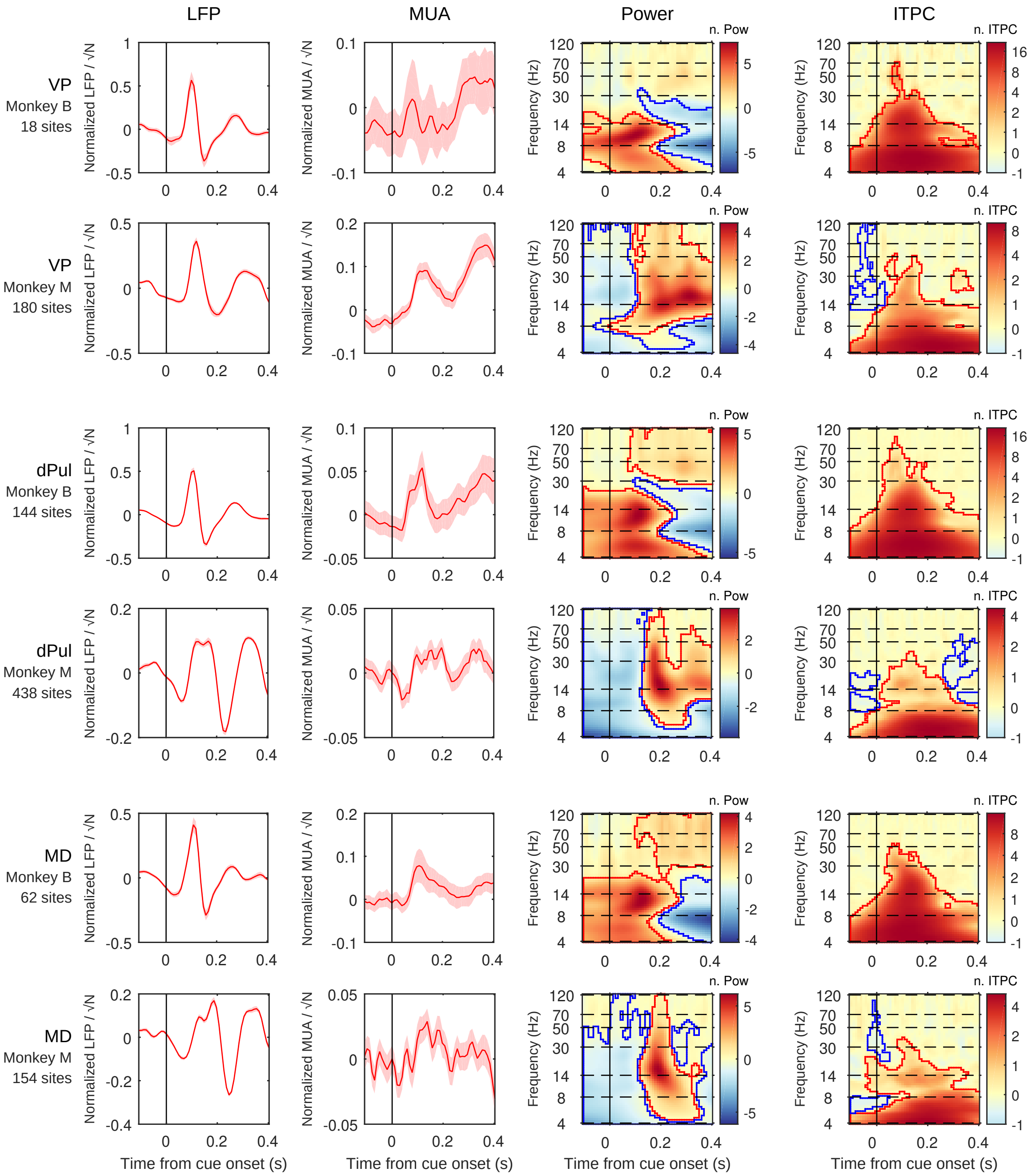


**Figure A14. Cue-locked responses during Task.** Population averages aligned to cue onset (vertical line) for each nucleus and monkey (rows; number of sites indicated). Columns show the evoked LFP, MUA, LFP power, and ITPC. LFP and MUA: grand averages across sites; shaded areas show 95% confidence intervals across sites. Y-axis as in Figure A4 (surrogate-normalized response divided by $\sqrt{N}$), with N the number of cue onsets per site. Power and ITPC: time–frequency maps of surrogate-normalized values averaged across sites; warm colours indicate increases and cool colours decreases relative to surrogate data. Red and blue contours mark significant positive and negative clusters across sites. Dashed horizontal lines mark the frequency band boundaries (4, 8, 14, 30, 50, 70, and 120 Hz). In a large fraction of trials, a saccade followed cue onset after the saccadic reaction time, so later components include saccade-related activity.

**Table A1. LFP–MUA co-modulation association statistics.**

| Monkey | Condition | Target | n | Both | LFP only | MUA only | Neither | % both | % LFP only | % MUA only | % neither | Jaccard | $\kappa$ | OR | OR (Haldane) | $\varphi$ | $\chi^2$ | $\chi^2$ df | $\chi^2$ p | $\chi^2$ FDR q | Fisher p | Fisher FDR q | McNemar p |
|---|---|---|---|---|---|---|---|---|---|---|---|---|---|---|---|---|---|---|---|---|---|---|---|
| Monkey B | Rest | All | 224 | 70 | 114 | 11 | 29 | 31.2 | 50.9 | 4.9 | 12.9 | 0.359 | 0.053 | 1.62 | 1.58 | 0.084 | 1.58 | 1 | .21 | — | .28 | — | < .001 |
| Monkey B | Rest | VP | 18 | 9 | 6 | 2 | 1 | 50.0 | 33.3 | 11.1 | 5.6 | 0.529 | -0.043 | 0.75 | 0.88 | 0.051 | 0.05 | 1 | .83 | .91 | 1.00 | 1.00 | .29 |
| Monkey B | Rest | dPul | 144 | 41 | 72 | 7 | 24 | 28.5 | 50.0 | 4.9 | 16.7 | 0.342 | 0.078 | 1.95 | 1.87 | 0.119 | 2.06 | 1 | .15 | .33 | .20 | .48 | < .001 |
| Monkey B | Rest | MD | 62 | 20 | 36 | 2 | 4 | 32.3 | 58.1 | 3.2 | 6.5 | 0.345 | 0.007 | 1.11 | 1.01 | 0.015 | 0.01 | 1 | .91 | .91 | 1.00 | 1.00 | < .001 |
| Monkey B | Task | All | 224 | 127 | 89 | 2 | 6 | 56.7 | 39.7 | 0.9 | 2.7 | 0.583 | 0.054 | 4.28 | 3.70 | 0.127 | 3.61 | 1 | .06 | — | .07 | — | < .001 |
| Monkey B | Task | VP | 18 | 11 | 7 | 0 | 0 | 61.1 | 38.9 | 0.0 | 0.0 | 0.611 | 0.000 | undefined | 1.53 | — | — | — | — | — | 1.00 | 1.00 | .02 |
| Monkey B | Task | dPul | 144 | 80 | 57 | 2 | 5 | 55.6 | 39.6 | 1.4 | 3.5 | 0.576 | 0.063 | 3.51 | 3.08 | 0.130 | 2.42 | 1 | .12 | .33 | .14 | .42 | < .001 |
| Monkey B | Task | MD | 62 | 36 | 25 | 0 | 1 | 58.1 | 40.3 | 0.0 | 1.6 | 0.590 | 0.044 | inf | 4.29 | 0.151 | 1.41 | 1 | .24 | .42 | .42 | .72 | < .001 |
| Monkey M | Rest | All | 772 | 55 | 306 | 21 | 390 | 7.1 | 39.6 | 2.7 | 50.5 | 0.144 | 0.106 | 3.34 | 3.29 | 0.170 | 22.20 | 1 | < .001 | — | < .001 | — | < .001 |
| Monkey M | Rest | VP | 180 | 45 | 44 | 18 | 73 | 25.0 | 24.4 | 10.0 | 40.6 | 0.421 | 0.309 | 4.15 | 4.06 | 0.323 | 18.74 | 1 | < .001 | < .001 | < .001 | < .001 | .001 |
| Monkey M | Rest | dPul | 438 | 10 | 209 | 1 | 218 | 2.3 | 47.7 | 0.2 | 49.8 | 0.045 | 0.041 | 10.43 | 7.30 | 0.131 | 7.55 | 1 | .006 | .02 | .01 | .04 | < .001 |
| Monkey M | Rest | MD | 154 | 0 | 53 | 2 | 99 | 0.0 | 34.4 | 1.3 | 64.3 | 0.000 | -0.026 | 0.00 | 0.37 | 0.083 | 1.06 | 1 | .30 | .42 | .55 | .76 | < .001 |
| Monkey M | Task | All | 772 | 28 | 314 | 14 | 416 | 3.6 | 40.7 | 1.8 | 53.9 | 0.079 | 0.054 | 2.65 | 2.60 | 0.108 | 9.00 | 1 | .003 | — | .004 | — | < .001 |
| Monkey M | Task | VP | 180 | 22 | 57 | 11 | 90 | 12.2 | 31.7 | 6.1 | 50.0 | 0.244 | 0.181 | 3.16 | 3.08 | 0.217 | 8.51 | 1 | .004 | .02 | .006 | .04 | < .001 |
| Monkey M | Task | dPul | 438 | 4 | 196 | 2 | 236 | 0.9 | 44.7 | 0.5 | 53.9 | 0.020 | 0.013 | 2.41 | 2.17 | 0.050 | 1.08 | 1 | .30 | .42 | .42 | .72 | < .001 |
| Monkey M | Task | MD | 154 | 2 | 61 | 1 | 90 | 1.3 | 39.6 | 0.6 | 58.4 | 0.031 | 0.024 | 2.95 | 2.45 | 0.074 | 0.84 | 1 | .36 | .44 | .57 | .76 | < .001 |

*Note. Site-level 2×2 contingency tables (modulated vs not) for LFP and MUA, analysed separately by monkey, condition (Rest/Task), and target (VP, dPul, MD, or All pooled). Fisher’s exact test (two-sided) is the primary association test; Pearson $\chi^2(1, N = n)$ without continuity correction when marginals permit. OR = (both × neither) / (LFP-only × MUA-only); Haldane–Anscombe OR adds 0.5 to all cells. Fisher and $\chi^2$ FDR q: BH correction across the 12 nucleus-specific tests (2 monkeys × 2 conditions × 3 nuclei). Pooled All rows reuse the same sites and are descriptive (FDR q not computed). McNemar exact test evaluates LFP-only vs MUA-only discordance.*

**Table A2. Between-nucleus differences in modulation prevalence.**

Panel A. Omnibus Pearson $\chi^2$ tests (nucleus × modulated).

| Monkey | Signal | Condition | n | VP | dPul | MD | $\chi^2$ | df | p |
| --- | --- | --- | --- | --- | --- | --- | --- | --- | --- |
| Monkey B | LFP | Rest | 224 | 15/18 (83.3%) | 113/144 (78.5%) | 56/62 (90.3%) | 4.17 | 2 | .12 |
| Monkey B | LFP | Task | 224 | 18/18 (100.0%) | 137/144 (95.1%) | 61/62 (98.4%) | 2.05 | 2 | .36 |
| Monkey B | MUA | Rest | 224 | 11/18 (61.1%) | 48/144 (33.3%) | 22/62 (35.5%) | 5.37 | 2 | .07 |
| Monkey B | MUA | Task | 224 | 11/18 (61.1%) | 82/144 (56.9%) | 36/62 (58.1%) | 0.12 | 2 | .94 |
| Monkey M | LFP | Rest | 772 | 89/180 (49.4%) | 219/438 (50.0%) | 53/154 (34.4%) | 11.79 | 2 | .003 |
| Monkey M | LFP | Task | 772 | 79/180 (43.9%) | 200/438 (45.7%) | 63/154 (40.9%) | 1.06 | 2 | .59 |
| Monkey M | MUA | Rest | 772 | 63/180 (35.0%) | 11/438 (2.5%) | 2/154 (1.3%) | 167.55 | 2 | < .001 |
| Monkey M | MUA | Task | 772 | 33/180 (18.3%) | 6/438 (1.4%) | 3/154 (1.9%) | 75.92 | 2 | < .001 |

Panel B. Planned pairwise Fisher exact tests (VP vs dPul, VP vs MD).

| Monkey | Signal | Condition | Contrast | VP | Other | OR | Fisher p | FDR q | FDR sig. |
| --- | --- | --- | --- | --- | --- | --- | --- | --- | --- |
| Monkey B | LFP | Rest | VP vs MD | 15/18 (83.3%) | 56/62 (90.3%) | 0.54 | .41 | .83 | No |
| Monkey B | LFP | Rest | VP vs dPul | 15/18 (83.3%) | 113/144 (78.5%) | 1.37 | .77 | 1.00 | No |
| Monkey B | LFP | Task | VP vs MD | 18/18 (100.0%) | 61/62 (98.4%) | — | 1.00 | 1.00 | No |
| Monkey B | LFP | Task | VP vs dPul | 18/18 (100.0%) | 137/144 (95.1%) | — | 1.00 | 1.00 | No |
| Monkey B | MUA | Rest | VP vs MD | 11/18 (61.1%) | 22/62 (35.5%) | 2.86 | .06 | .14 | No |
| Monkey B | MUA | Rest | VP vs dPul | 11/18 (61.1%) | 48/144 (33.3%) | 3.14 | .04 | .09 | No |
| Monkey B | MUA | Task | VP vs MD | 11/18 (61.1%) | 36/62 (58.1%) | 1.13 | 1.00 | 1.00 | No |
| Monkey B | MUA | Task | VP vs dPul | 11/18 (61.1%) | 82/144 (56.9%) | 1.19 | .80 | 1.00 | No |
| Monkey M | LFP | Rest | VP vs MD | 89/180 (49.4%) | 53/154 (34.4%) | 1.86 | .008 | .02 | Yes |
| Monkey M | LFP | Rest | VP vs dPul | 89/180 (49.4%) | 219/438 (50.0%) | 0.98 | .93 | 1.00 | No |
| Monkey M | LFP | Task | VP vs MD | 79/180 (43.9%) | 63/154 (40.9%) | 1.13 | .66 | 1.00 | No |
| Monkey M | LFP | Task | VP vs dPul | 79/180 (43.9%) | 200/438 (45.7%) | 0.93 | .72 | 1.00 | No |
| Monkey M | MUA | Rest | VP vs MD | 63/180 (35.0%) | 2/154 (1.3%) | 40.92 | < .001 | < .001 | Yes |
| Monkey M | MUA | Rest | VP vs dPul | 63/180 (35.0%) | 11/438 (2.5%) | 20.90 | < .001 | < .001 | Yes |
| Monkey M | MUA | Task | VP vs MD | 33/180 (18.3%) | 3/154 (1.9%) | 11.30 | < .001 | < .001 | Yes |
| Monkey M | MUA | Task | VP vs dPul | 33/180 (18.3%) | 6/438 (1.4%) | 16.16 | < .001 | < .001 | Yes |

*Note. For each monkey × condition × signal stratum, sites were classified in a 3 × 2 table (nucleus × modulated / not). Omnibus: Pearson $\chi^2(df = 2, N = n)$. Pairwise: two-sided Fisher exact tests of VP vs dPul and VP vs MD. OR > 1 = higher modulation prevalence in VP. FDR q: Benjamini–Hochberg correction across all 16 pairwise contrasts. Omnibus tests are uncorrected (8 strata).*

**Table A3. Heartbeat-evoked modulation latency (LFP and MUA).**

Panel A. Descriptives by monkey × nucleus × signal × condition.

| Monkey | Nucleus | Signal | Condition | n | M (ms) | Mdn (ms) | SD (ms) | SEM (ms) | Q1 (ms) | Q3 (ms) | Min (ms) | Max (ms) |
|---|---|---|---|---|---|---|---|---|---|---|---|---|
| Monkey B | VP | LFP | Rest | 15 | 121.3 | 100.0 | 52.1 | 13.4 | 90.0 | 120.0 | 80 | 240 |
| Monkey B | VP | LFP | Task | 18 | 137.8 | 130.0 | 50.2 | 11.8 | 95.0 | 160.0 | 70 | 250 |
| Monkey B | VP | MUA | Rest | 11 | 128.2 | 120.0 | 33.7 | 10.2 | 105.0 | 135.0 | 90 | 210 |
| Monkey B | VP | MUA | Task | 11 | 128.2 | 120.0 | 30.3 | 9.1 | 105.0 | 140.0 | 100 | 190 |
| Monkey B | dPul | LFP | Rest | 113 | 133.5 | 120.0 | 49.8 | 4.7 | 100.0 | 170.0 | 0 | 250 |
| Monkey B | dPul | LFP | Task | 137 | 127.7 | 120.0 | 46.2 | 3.9 | 100.0 | 160.0 | 20 | 250 |
| Monkey B | dPul | MUA | Rest | 48 | 140.0 | 140.0 | 47.7 | 6.9 | 107.5 | 180.0 | 40 | 230 |
| Monkey B | dPul | MUA | Task | 82 | 117.2 | 110.0 | 43.0 | 4.7 | 92.5 | 140.0 | 0 | 230 |
| Monkey B | MD | LFP | Rest | 56 | 138.2 | 110.0 | 49.6 | 6.6 | 100.0 | 180.0 | 70 | 250 |
| Monkey B | MD | LFP | Task | 61 | 135.6 | 120.0 | 43.6 | 5.6 | 100.0 | 170.0 | 50 | 220 |
| Monkey B | MD | MUA | Rest | 22 | 130.0 | 120.0 | 39.4 | 8.4 | 110.0 | 147.5 | 80 | 240 |
| Monkey B | MD | MUA | Task | 36 | 117.2 | 110.0 | 39.8 | 6.6 | 100.0 | 120.0 | 20 | 250 |
| Monkey M | VP | LFP | Rest | 89 | 140.0 | 160.0 | 44.5 | 4.7 | 100.0 | 170.0 | 20 | 230 |
| Monkey M | VP | LFP | Task | 79 | 109.7 | 100.0 | 53.9 | 6.1 | 90.0 | 155.0 | 0 | 210 |
| Monkey M | VP | MUA | Rest | 63 | 139.0 | 140.0 | 35.0 | 4.4 | 110.0 | 155.0 | 70 | 250 |
| Monkey M | VP | MUA | Task | 33 | 132.4 | 130.0 | 31.0 | 5.4 | 120.0 | 150.0 | 30 | 210 |
| Monkey M | dPul | LFP | Rest | 219 | 145.9 | 160.0 | 47.5 | 3.2 | 110.0 | 180.0 | 60 | 250 |
| Monkey M | dPul | LFP | Task | 200 | 166.3 | 180.0 | 48.9 | 3.5 | 130.0 | 190.0 | 10 | 250 |
| Monkey M | dPul | MUA | Rest | 11 | 135.5 | 150.0 | 56.8 | 17.1 | 100.0 | 175.0 | 10 | 210 |
| Monkey M | dPul | MUA | Task | 6 | 148.3 | 145.0 | 62.4 | 25.5 | 95.0 | 202.5 | 80 | 220 |
| Monkey M | MD | LFP | Rest | 53 | 183.8 | 220.0 | 48.2 | 6.6 | 120.0 | 220.0 | 100 | 220 |
| Monkey M | MD | LFP | Task | 63 | 181.6 | 200.0 | 49.9 | 6.3 | 130.0 | 210.0 | 60 | 250 |
| Monkey M | MD | MUA | Rest | 2 | 170.0 | 170.0 | 56.6 | 40.0 | 150.0 | 190.0 | 130 | 210 |
| Monkey M | MD | MUA | Task | 3 | 156.7 | 160.0 | 35.1 | 20.3 | 140.0 | 175.0 | 120 | 190 |

Panel B. Descriptives with nuclei pooled.

| Monkey | Signal | Condition | n | M (ms) | Mdn (ms) | SD (ms) | SEM (ms) | Q1 (ms) | Q3 (ms) | Min (ms) | Max (ms) |
|---|---|---|---|---|---|---|---|---|---|---|---|
| Monkey B | LFP | Rest | 184 | 133.9 | 110.0 | 49.8 | 3.7 | 100.0 | 170.0 | 0 | 250 |
| Monkey B | LFP | Task | 216 | 130.8 | 120.0 | 45.8 | 3.1 | 100.0 | 160.0 | 20 | 250 |
| Monkey B | MUA | Rest | 81 | 135.7 | 130.0 | 43.8 | 4.9 | 110.0 | 160.0 | 40 | 240 |
| Monkey B | MUA | Task | 129 | 118.1 | 110.0 | 41.0 | 3.6 | 100.0 | 130.0 | 0 | 250 |
| Monkey M | LFP | Rest | 361 | 150.0 | 160.0 | 48.9 | 2.6 | 110.0 | 190.0 | 20 | 250 |
| Monkey M | LFP | Task | 342 | 156.1 | 180.0 | 56.5 | 3.1 | 120.0 | 190.0 | 0 | 250 |
| Monkey M | MUA | Rest | 76 | 139.3 | 140.0 | 38.9 | 4.5 | 110.0 | 160.0 | 10 | 250 |
| Monkey M | MUA | Task | 42 | 136.4 | 130.0 | 36.7 | 5.7 | 120.0 | 160.0 | 30 | 220 |

Panel C. OLS Type II ANOVA (nucleus × condition × signal), per monkey.

| Monkey | Effect | n | df1 | df2 | F | p |
|---|---|---|---|---|---|---|
| Monkey B | Nucleus | 610 | 2 | 598 | 0.27 | .77 |
| Monkey B | Condition | 610 | 1 | 598 | 4.29 | .04 |
| Monkey B | Signal | 610 | 1 | 598 | 2.73 | .10 |
| Monkey B | Nucleus × Condition | 610 | 2 | 598 | 1.44 | .24 |
| Monkey B | Nucleus × Signal | 610 | 2 | 598 | 0.76 | .47 |
| Monkey B | Condition × Signal | 610 | 1 | 598 | 3.54 | .06 |
| Monkey B | Nucleus × Condition × Signal | 610 | 2 | 598 | 0.07 | .93 |
| Monkey M | Nucleus | 821 | 2 | 809 | 48.72 | < .001 |
| Monkey M | Condition | 821 | 1 | 809 | 1.07 | .30 |
| Monkey M | Signal | 821 | 1 | 809 | 0.18 | .67 |
| Monkey M | Nucleus × Condition | 821 | 2 | 809 | 16.98 | < .001 |
| Monkey M | Nucleus × Signal | 821 | 2 | 809 | 2.00 | .14 |
| Monkey M | Condition × Signal | 821 | 1 | 809 | 2.05 | .15 |
| Monkey M | Nucleus × Condition × Signal | 821 | 2 | 809 | 0.84 | .43 |

Panel D. Permutation Type II ANOVA (10,000 permutations), per monkey.

| Monkey | Effect | F | Permutation p |
|---|---|---|---|
| Monkey B | Nucleus | 0.27 | .77 |
| Monkey B | Condition | 4.29 | .04 |
| Monkey B | Signal | 2.73 | .10 |
| Monkey B | Nucleus × Condition | 1.44 | .23 |
| Monkey B | Nucleus × Signal | 0.76 | .47 |
| Monkey B | Condition × Signal | 3.54 | .06 |
| Monkey B | Nucleus × Condition × Signal | 0.07 | .93 |
| Monkey M | Nucleus | 48.72 | < .001 |
| Monkey M | Condition | 1.07 | .31 |
| Monkey M | Signal | 0.18 | .67 |
| Monkey M | Nucleus × Condition | 16.98 | < .001 |
| Monkey M | Nucleus × Signal | 2.00 | .14 |
| Monkey M | Condition × Signal | 2.05 | .15 |
| Monkey M | Nucleus × Condition × Signal | 0.84 | .43 |

Panel E. Gaussian GEE equal-weight marginal tests (site cluster), per monkey.

| Monkey | n | Nucleus $\chi^2$ | Nucleus df | Nucleus p | Condition $\chi^2$ | Condition df | Condition p | Signal $\chi^2$ | Signal df | Signal p |
|---|---|---|---|---|---|---|---|---|---|---|
| Monkey B | 610 | 0.01 | 2 | .99 | 1.13 | 1 | .29 | 1.26 | 1 | .26 |
| Monkey M | 821 | 27.33 | 2 | < .001 | 0.12 | 1 | .73 | 0.37 | 1 | .54 |

*Note. Latency = time (ms relative to R-peak) of the maximum absolute test statistic within the largest significant cluster. Only significantly modulated sites contribute; n is the number of such sites in that cell. No pairwise follow-up contrasts were performed. OLS ANOVA reports F(df1, df2), with df1 = effect df and df2 = residual df. GEE Wald tests are equal-weight averages across the other factors and report* $\chi^2(df)$*. M = mean; Mdn = median; SEM = standard error of the mean.*

**Table A4. Pre-R versus post-R significant time-bin counts in evoked LFP and MUA.**

Panel A. Omnibus generalized estimating equation (GEE) models.

| Monkey | Target | Signal | n | Epoch $\chi^2$ | Epoch df | Epoch p | Condition $\chi^2$ | Condition df | Condition p | Interaction $\chi^2$ | Interaction df | Interaction p | IRR (Post/Pre) [95% CI] | Note |
|---|---|---|---|---|---|---|---|---|---|---|---|---|---|---|
| Monkey B | VP | LFP | 18 | 30.61 | 1 | < .001 | 6.62 | 1 | .01 | 4.81 | 1 | .03 | 1.64 [1.38, 1.95] | |
| Monkey B | dPul | LFP | 144 | 106.29 | 1 | < .001 | 58.41 | 1 | < .001 | 3.97 | 1 | .05 | 1.86 [1.65, 2.09] | |
| Monkey B | MD | LFP | 62 | 63.81 | 1 | < .001 | 11.78 | 1 | < .001 | 0.88 | 1 | .35 | 1.96 [1.66, 2.32] | |
| Monkey B | All | LFP | 224 | 187.93 | 1 | < .001 | 75.52 | 1 | < .001 | 6.70 | 1 | .010 | 1.87 [1.71, 2.04] | |
| Monkey B | VP | MUA | 18 | 4.77 | 1 | .03 | 7.67 | 1 | .006 | 3.41 | 1 | .06 | 2.10 [1.08, 4.09] | |
| Monkey B | dPul | MUA | 144 | 50.80 | 1 | < .001 | 14.43 | 1 | < .001 | 0.15 | 1 | .70 | 3.81 [2.64, 5.51] | |
| Monkey B | MD | MUA | 62 | 25.98 | 1 | < .001 | 15.42 | 1 | < .001 | 3.10 | 1 | .08 | 4.99 [2.69, 9.27] | |
| Monkey B | All | MUA | 224 | 74.32 | 1 | < .001 | 34.41 | 1 | < .001 | 2.89 | 1 | .09 | 3.63 [2.71, 4.86] | |
| Monkey M | VP | LFP | 180 | 63.13 | 1 | < .001 | 4.94 | 1 | .03 | 0.46 | 1 | .50 | 2.46 [1.97, 3.07] | |
| Monkey M | dPul | LFP | 438 | 272.51 | 1 | < .001 | 0.02 | 1 | .89 | 1.78 | 1 | .18 | 2.65 [2.36, 2.97] | |
| Monkey M | MD | LFP | 154 | 42.67 | 1 | < .001 | 26.18 | 1 | < .001 | 27.04 | 1 | < .001 | 4.54 [2.88, 7.14] | |
| Monkey M | All | LFP | 772 | 368.67 | 1 | < .001 | 0.27 | 1 | .60 | 13.23 | 1 | < .001 | 2.61 [2.37, 2.88] | |
| Monkey M | VP | MUA | 180 | 61.66 | 1 | < .001 | 19.72 | 1 | < .001 | 4.15 | 1 | .04 | 5.32 [3.51, 8.08] | |
| Monkey M | dPul | MUA | 438 | — | — | — | — | — | — | — | — | — | — | not estimable (sparse zeros) |
| Monkey M | MD | MUA | 154 | 8.11 | 1 | .004 | 0.38 | 1 | .54 | 0.54 | 1 | .46 | 5.74 [1.73, 19.13] | |
| Monkey M | All | MUA | 772 | 70.15 | 1 | < .001 | 21.47 | 1 | < .001 | 3.85 | 1 | .05 | 5.69 [3.79, 8.55] | |

Panel B. Permutation-based omnibus tests (10,000 permutations).

| Monkey | Target | Signal | n | Perm. epoch p | Perm. condition p | Perm. interaction p |
|---|---|---|---|---|---|---|
| Monkey B | VP | LFP | 18 | < .001 | .02 | .37 |
| Monkey B | dPul | LFP | 144 | < .001 | < .001 | .17 |
| Monkey B | MD | LFP | 62 | < .001 | < .001 | .67 |
| Monkey B | All | LFP | 224 | < .001 | < .001 | .25 |
| Monkey B | VP | MUA | 18 | .02 | .04 | .21 |
| Monkey B | dPul | MUA | 144 | < .001 | < .001 | < .001 |
| Monkey B | MD | MUA | 62 | < .001 | < .001 | .07 |
| Monkey B | All | MUA | 224 | < .001 | < .001 | .002 |
| Monkey M | VP | LFP | 180 | < .001 | .007 | .003 |
| Monkey M | dPul | LFP | 438 | < .001 | .81 | .19 |
| Monkey M | MD | LFP | 154 | < .001 | .002 | < .001 |
| Monkey M | All | LFP | 772 | < .001 | .58 | < .001 |
| Monkey M | VP | MUA | 180 | < .001 | < .001 | < .001 |
| Monkey M | dPul | MUA | 438 | < .001 | .02 | .02 |
| Monkey M | MD | MUA | 154 | .06 | .91 | 1.00 |
| Monkey M | All | MUA | 772 | < .001 | < .001 | < .001 |

Panel C. Planned Wilcoxon signed-rank tests (Post-R vs Pre-R).

| Monkey | Target | Signal | Condition | n | n (Δ > 0) | n (Δ < 0) | n (tie) | Mdn Pre-R | Mdn Post-R | Mdn Δ | M Pre-R | M Post-R | % increased | W | Z | p | r | FDR q | FDR sig. |
|---|---|---|---|---|---|---|---|---|---|---|---|---|---|---|---|---|---|---|---|
| Monkey B | VP | LFP | Rest | 18 | 14 | 0 | 4 | 2.00 | 6.50 | 2.00 | 2.67 | 5.33 | 77.8 | 0 | 3.31 | < .001 | 0.88 | .001 | Yes |
| Monkey B | VP | LFP | Task | 18 | 11 | 3 | 4 | 6.00 | 9.50 | 1.00 | 5.50 | 7.39 | 61.1 | 12 | 2.58 | .010 | 0.69 | .01 | Yes |
| Monkey B | dPul | LFP | Rest | 144 | 88 | 11 | 45 | 0.00 | 6.00 | 2.00 | 2.59 | 5.31 | 61.1 | 462 | 7.04 | < .001 | 0.71 | < .001 | Yes |
| Monkey B | dPul | LFP | Task | 144 | 112 | 6 | 26 | 4.00 | 10.00 | 3.00 | 4.78 | 8.03 | 77.8 | 112 | 9.15 | < .001 | 0.84 | < .001 | Yes |
| Monkey B | MD | LFP | Rest | 62 | 48 | 4 | 10 | 3.00 | 9.00 | 4.00 | 3.45 | 7.23 | 77.4 | 118 | 5.21 | < .001 | 0.72 | < .001 | Yes |
| Monkey B | MD | LFP | Task | 62 | 53 | 1 | 8 | 5.00 | 10.00 | 4.00 | 4.82 | 8.87 | 85.5 | 14 | 6.29 | < .001 | 0.86 | < .001 | Yes |
| Monkey B | VP | MUA | Rest | 18 | 10 | 2 | 6 | 0.00 | 2.00 | 1.50 | 0.94 | 3.22 | 55.6 | 11 | 2.20 | .03 | 0.64 | .04 | Yes |
| Monkey B | VP | MUA | Task | 18 | 6 | 5 | 7 | 1.50 | 5.00 | 0.00 | 3.39 | 4.39 | 33.3 | 21 | 1.07 | .28 | 0.32 | .28 | No |
| Monkey B | dPul | MUA | Rest | 144 | 42 | 6 | 96 | 0.00 | 0.00 | 0.00 | 0.34 | 1.39 | 29.2 | 102 | 5.00 | < .001 | 0.72 | < .001 | Yes |
| Monkey B | dPul | MUA | Task | 144 | 73 | 3 | 68 | 0.00 | 1.50 | 1.00 | 0.76 | 2.69 | 50.7 | 59 | 7.30 | < .001 | 0.84 | < .001 | Yes |
| Monkey B | MD | MUA | Rest | 62 | 19 | 0 | 43 | 0.00 | 0.00 | 0.00 | 0.24 | 1.71 | 30.6 | 0 | 3.85 | < .001 | 0.88 | < .001 | Yes |
| Monkey B | MD | MUA | Task | 62 | 32 | 2 | 28 | 0.00 | 2.00 | 1.00 | 0.82 | 2.90 | 51.6 | 31 | 4.57 | < .001 | 0.78 | < .001 | Yes |
| Monkey M | VP | LFP | Rest | 180 | 74 | 12 | 94 | 0.00 | 0.00 | 0.00 | 1.07 | 2.77 | 41.1 | 299 | 6.79 | < .001 | 0.73 | < .001 | Yes |
| Monkey M | VP | LFP | Task | 180 | 62 | 11 | 107 | 0.00 | 0.00 | 0.00 | 0.81 | 1.89 | 34.4 | 379 | 5.37 | < .001 | 0.63 | < .001 | Yes |
| Monkey M | dPul | LFP | Rest | 438 | 184 | 14 | 240 | 0.00 | 0.00 | 0.00 | 1.06 | 3.00 | 42.0 | 615 | 11.47 | < .001 | 0.81 | < .001 | Yes |
| Monkey M | dPul | LFP | Task | 438 | 172 | 24 | 242 | 0.00 | 0.00 | 0.00 | 1.15 | 2.83 | 39.3 | 931 | 10.99 | < .001 | 0.79 | < .001 | Yes |
| Monkey M | MD | LFP | Rest | 154 | 51 | 1 | 102 | 0.00 | 0.00 | 0.00 | 0.11 | 1.59 | 33.1 | 17 | 6.15 | < .001 | 0.85 | < .001 | Yes |
| Monkey M | MD | LFP | Task | 154 | 40 | 20 | 94 | 0.00 | 0.00 | 0.00 | 1.09 | 1.56 | 26.0 | 633 | 2.09 | .04 | 0.27 | .04 | Yes |
| Monkey M | VP | MUA | Rest | 180 | 57 | 3 | 120 | 0.00 | 0.00 | 0.00 | 0.63 | 2.18 | 31.7 | 73 | 6.21 | < .001 | 0.80 | < .001 | Yes |
| Monkey M | VP | MUA | Task | 180 | 31 | 0 | 149 | 0.00 | 0.00 | 0.00 | 0.14 | 1.14 | 17.2 | 0 | 4.88 | < .001 | 0.88 | < .001 | Yes |
| Monkey M | dPul | MUA | Rest | 438 | 11 | 0 | 427 | 0.00 | 0.00 | 0.00 | 0.00 | 0.09 | 2.5 | 0 | 2.96 | .003 | 0.89 | .004 | Yes |
| Monkey M | dPul | MUA | Task | 438 | 3 | 0 | 435 | 0.00 | 0.00 | 0.00 | 0.00 | 0.02 | 0.7 | 0 | 1.60 | .11 | 0.93 | .12 | No |
| Monkey M | MD | MUA | Rest | 154 | 2 | 0 | 152 | 0.00 | 0.00 | 0.00 | 0.02 | 0.07 | 1.3 | 0 | 1.34 | .18 | 0.95 | .19 | No |
| Monkey M | MD | MUA | Task | 154 | 3 | 1 | 150 | 0.00 | 0.00 | 0.00 | 0.01 | 0.06 | 1.9 | 1 | 1.46 | .14 | 0.73 | .16 | No |

*Note. Outcome: number of 10-ms time bins belonging to a cluster-corrected significant cluster of evoked LFP or MUA (not a time–frequency spectrogram). Pre-R window: −100 to 0 ms; Post-R window: +100 to +200 ms relative to R-peak (at most 10 bins per window). Omnibus models: negative-binomial GEE with exchangeable within-site correlation (n = sites). The epoch test is the average of the Rest and Task post-R versus pre-R effects. The condition test is the average of the Task versus Rest effects in the pre-R and post-R windows. IRR is the exponent of that average epoch effect. GEE Wald tests are $\chi^2(1)$. Em dashes: NB-GEE not estimable (monkey M dPul MUA; near-zero bin counts; Wald statistics were numerically degenerate). Permutation and Wilcoxon tests for that family remain valid. Wilcoxon tests: two-sided paired signed-rank tests (SciPy); zero-difference pairs excluded. $r = Z / \sqrt{n\_nonzero}$. FDR q: Benjamini–Hochberg correction across 24 panel contrasts.*

**Table A5. Pre-R versus post-R band-limited LFP power.**
Panel A. Omnibus generalized estimating equation (GEE) models.

| Monkey | Band | Target | n | Epoch $\chi^2$ | Epoch df | Epoch p | Epoch FDR q | Condition $\chi^2$ | Condition df | Condition p | Interaction $\chi^2$ | Interaction df | Interaction p | $\beta$ (Post − Pre) [95% CI] |
|---|---|---|---|---|---|---|---|---|---|---|---|---|---|---|
| Monkey B | 4–8 Hz (θ) | VP | 18 | 8.40 | 1 | .004 | .005 | 1.94 | 1 | .16 | 1.04 | 1 | .31 | 2.46 [0.80, 4.12] |
| Monkey B | 4–8 Hz (θ) | dPul | 144 | 33.98 | 1 | < .001 | < .001 | 5.97 | 1 | .01 | 9.66 | 1 | .002 | 4.80 [3.19, 6.41] |
| Monkey B | 4–8 Hz (θ) | MD | 62 | 25.05 | 1 | < .001 | < .001 | 12.17 | 1 | < .001 | 6.68 | 1 | .010 | 4.81 [2.92, 6.69] |
| Monkey B | 8–14 Hz (α) | VP | 18 | 2.41 | 1 | .12 | .13 | 0.35 | 1 | .55 | 0.24 | 1 | .62 | 0.40 [-0.11, 0.91] |
| Monkey B | 8–14 Hz (α) | dPul | 144 | 12.86 | 1 | < .001 | < .001 | 9.62 | 1 | .002 | 0.82 | 1 | .37 | 0.99 [0.45, 1.53] |
| Monkey B | 8–14 Hz (α) | MD | 62 | 12.62 | 1 | < .001 | < .001 | 0.86 | 1 | .35 | 1.66 | 1 | .20 | 2.46 [1.10, 3.82] |
| Monkey B | 14–30 Hz (β) | VP | 18 | 0.68 | 1 | .41 | .42 | 0.83 | 1 | .36 | 1.34 | 1 | .25 | -0.18 [-0.59, 0.24] |
| Monkey B | 14–30 Hz (β) | dPul | 144 | 0.01 | 1 | .91 | .91 | 4.70 | 1 | .03 | 4.44 | 1 | .04 | -0.03 [-0.45, 0.40] |
| Monkey B | 14–30 Hz (β) | MD | 62 | 2.45 | 1 | .12 | .13 | 0.05 | 1 | .83 | 3.67 | 1 | .06 | 0.38 [-0.10, 0.87] |
| Monkey B | 30–50 Hz (low-γ) | VP | 18 | 11.55 | 1 | < .001 | < .001 | 10.41 | 1 | .001 | 2.74 | 1 | .10 | 0.56 [0.24, 0.89] |
| Monkey B | 30–50 Hz (low-γ) | dPul | 144 | 10.32 | 1 | .001 | .002 | 2.09 | 1 | .15 | 0.40 | 1 | .53 | 0.58 [0.23, 0.94] |
| Monkey B | 30–50 Hz (low-γ) | MD | 62 | 25.61 | 1 | < .001 | < .001 | 1.44 | 1 | .23 | 5.19 | 1 | .02 | 0.81 [0.50, 1.12] |
| Monkey B | 50–70 Hz (mid-γ) | VP | 18 | 6.71 | 1 | .010 | .01 | 0.22 | 1 | .64 | 3.36 | 1 | .07 | 0.50 [0.12, 0.87] |
| Monkey B | 50–70 Hz (mid-γ) | dPul | 144 | 12.23 | 1 | < .001 | < .001 | 2.18 | 1 | .14 | 0.06 | 1 | .80 | 0.55 [0.24, 0.86] |
| Monkey B | 50–70 Hz (mid-γ) | MD | 62 | 27.84 | 1 | < .001 | < .001 | 0.93 | 1 | .34 | 4.05 | 1 | .04 | 0.76 [0.47, 1.04] |
| Monkey B | 70–120 Hz (high-γ) | VP | 18 | 19.64 | 1 | < .001 | < .001 | 0.03 | 1 | .87 | 0.39 | 1 | .53 | 0.76 [0.42, 1.10] |
| Monkey B | 70–120 Hz (high-γ) | dPul | 144 | 19.05 | 1 | < .001 | < .001 | 2.65 | 1 | .10 | 0.06 | 1 | .80 | 0.59 [0.32, 0.85] |
| Monkey B | 70–120 Hz (high-γ) | MD | 62 | 40.47 | 1 | < .001 | < .001 | 1.08 | 1 | .30 | 0.29 | 1 | .59 | 0.79 [0.55, 1.04] |

### Table A5, Panel A (continued)

| Monkey | Band | Target | n | Epoch $\chi^2$ | Epoch df | Epoch p | Epoch FDR q | Condition $\chi^2$ | Condition df | Condition p | Interaction $\chi^2$ | Interaction df | Interaction p | $\beta$ (Post − Pre) [95% CI] |
|---|---|---|---|---|---|---|---|---|---|---|---|---|---|---|
| Monkey M | 4–8 Hz ($\theta$) | VP | 180 | 17.71 | 1 | < .001 | < .001 | 4.68 | 1 | .03 | 36.26 | 1 | < .001 | -0.24 [-0.36, -0.13] |
| Monkey M | 4–8 Hz ($\theta$) | dPul | 438 | 410.64 | 1 | < .001 | < .001 | 78.66 | 1 | < .001 | 7.04 | 1 | .008 | 0.89 [0.81, 0.98] |
| Monkey M | 4–8 Hz ($\theta$) | MD | 154 | 108.37 | 1 | < .001 | < .001 | 0.97 | 1 | .32 | 7.30 | 1 | .007 | 0.48 [0.39, 0.58] |
| Monkey M | 8–14 Hz ($\alpha$) | VP | 180 | 24.76 | 1 | < .001 | < .001 | 27.50 | 1 | < .001 | 28.86 | 1 | < .001 | 0.41 [0.25, 0.57] |
| Monkey M | 8–14 Hz ($\alpha$) | dPul | 438 | 464.14 | 1 | < .001 | < .001 | 35.51 | 1 | < .001 | 34.93 | 1 | < .001 | 1.01 [0.91, 1.10] |
| Monkey M | 8–14 Hz ($\alpha$) | MD | 154 | 172.61 | 1 | < .001 | < .001 | 62.42 | 1 | < .001 | 41.55 | 1 | < .001 | 1.07 [0.91, 1.23] |
| Monkey M | 14–30 Hz ($\beta$) | VP | 180 | 326.13 | 1 | < .001 | < .001 | 8.04 | 1 | .005 | 1.13 | 1 | .29 | 0.77 [0.68, 0.85] |
| Monkey M | 14–30 Hz ($\beta$) | dPul | 438 | 344.69 | 1 | < .001 | < .001 | 0.33 | 1 | .57 | 30.45 | 1 | < .001 | 0.76 [0.68, 0.84] |
| Monkey M | 14–30 Hz ($\beta$) | MD | 154 | 13.71 | 1 | < .001 | < .001 | 26.71 | 1 | < .001 | 30.44 | 1 | < .001 | 0.18 [0.09, 0.28] |
| Monkey M | 30–50 Hz (low-$\gamma$) | VP | 180 | 147.28 | 1 | < .001 | < .001 | 0.28 | 1 | .60 | 0.19 | 1 | .66 | 0.59 [0.49, 0.68] |
| Monkey M | 30–50 Hz (low-$\gamma$) | dPul | 438 | 123.94 | 1 | < .001 | < .001 | 15.78 | 1 | < .001 | 65.28 | 1 | < .001 | 0.41 [0.33, 0.48] |
| Monkey M | 30–50 Hz (low-$\gamma$) | MD | 154 | 2.89 | 1 | .09 | .10 | 9.90 | 1 | .002 | 43.69 | 1 | < .001 | 0.11 [-0.02, 0.23] |
| Monkey M | 50–70 Hz (mid-$\gamma$) | VP | 180 | 34.06 | 1 | < .001 | < .001 | 25.86 | 1 | < .001 | 13.02 | 1 | < .001 | 0.40 [0.26, 0.53] |
| Monkey M | 50–70 Hz (mid-$\gamma$) | dPul | 438 | 92.55 | 1 | < .001 | < .001 | 0.06 | 1 | .81 | 13.81 | 1 | < .001 | 0.48 [0.38, 0.58] |
| Monkey M | 50–70 Hz (mid-$\gamma$) | MD | 154 | 3.38 | 1 | .07 | .08 | 10.07 | 1 | .002 | 38.67 | 1 | < .001 | -0.09 [-0.19, 0.01] |
| Monkey M | 70–120 Hz (high-$\gamma$) | VP | 180 | 44.36 | 1 | < .001 | < .001 | 13.06 | 1 | < .001 | 0.85 | 1 | .36 | 0.35 [0.25, 0.46] |
| Monkey M | 70–120 Hz (high-$\gamma$) | dPul | 438 | 117.33 | 1 | < .001 | < .001 | 4.35 | 1 | .04 | 48.40 | 1 | < .001 | 0.48 [0.40, 0.57] |
| Monkey M | 70–120 Hz (high-$\gamma$) | MD | 154 | 1.14 | 1 | .29 | .30 | 0.06 | 1 | .81 | 1.02 | 1 | .31 | -0.05 [-0.15, 0.04] |

Panel B. Permutation-based omnibus tests (10,000 permutations).

| Monkey | Band | Target | n | Perm. epoch p | Perm. condition p | Perm. interaction p |
|---|---|---|---|---|---|---|
| Monkey B | 4–8 Hz (θ) | VP | 18 | .005 | .19 | .35 |
| Monkey B | 4–8 Hz (θ) | dPul | 144 | < .001 | .01 | < .001 |
| Monkey B | 4–8 Hz (θ) | MD | 62 | < .001 | < .001 | .005 |
| Monkey B | 8–14 Hz (α) | VP | 18 | .15 | .57 | .66 |
| Monkey B | 8–14 Hz (α) | dPul | 144 | < .001 | .003 | .39 |
| Monkey B | 8–14 Hz (α) | MD | 62 | < .001 | .37 | .22 |
| Monkey B | 14–30 Hz (β) | VP | 18 | .43 | .38 | .28 |
| Monkey B | 14–30 Hz (β) | dPul | 144 | .92 | .03 | .02 |
| Monkey B | 14–30 Hz (β) | MD | 62 | .13 | .83 | .06 |
| Monkey B | 30–50 Hz (low-γ) | VP | 18 | .006 | .007 | .13 |
| Monkey B | 30–50 Hz (low-γ) | dPul | 144 | < .001 | .15 | .55 |
| Monkey B | 30–50 Hz (low-γ) | MD | 62 | < .001 | .24 | .03 |
| Monkey B | 50–70 Hz (mid-γ) | VP | 18 | .02 | .66 | .09 |
| Monkey B | 50–70 Hz (mid-γ) | dPul | 144 | < .001 | .15 | .81 |
| Monkey B | 50–70 Hz (mid-γ) | MD | 62 | < .001 | .34 | .05 |
| Monkey B | 70–120 Hz (high-γ) | VP | 18 | < .001 | .88 | .56 |
| Monkey B | 70–120 Hz (high-γ) | dPul | 144 | < .001 | .11 | .80 |
| Monkey B | 70–120 Hz (high-γ) | MD | 62 | < .001 | .30 | .59 |
| Monkey M | 4–8 Hz (θ) | VP | 180 | < .001 | .03 | < .001 |
| Monkey M | 4–8 Hz (θ) | dPul | 438 | < .001 | < .001 | .008 |
| Monkey M | 4–8 Hz (θ) | MD | 154 | < .001 | .33 | .007 |
| Monkey M | 8–14 Hz (α) | VP | 180 | < .001 | < .001 | < .001 |
| Monkey M | 8–14 Hz (α) | dPul | 438 | < .001 | < .001 | < .001 |
| Monkey M | 8–14 Hz (α) | MD | 154 | < .001 | < .001 | < .001 |
| Monkey M | 14–30 Hz (β) | VP | 180 | < .001 | .006 | .30 |
| Monkey M | 14–30 Hz (β) | dPul | 438 | < .001 | .57 | < .001 |
| Monkey M | 14–30 Hz (β) | MD | 154 | < .001 | < .001 | < .001 |
| Monkey M | 30–50 Hz (low-γ) | VP | 180 | < .001 | .61 | .66 |
| Monkey M | 30–50 Hz (low-γ) | dPul | 438 | < .001 | < .001 | < .001 |
| Monkey M | 30–50 Hz (low-γ) | MD | 154 | .09 | .003 | < .001 |
| Monkey M | 50–70 Hz (mid-γ) | VP | 180 | < .001 | < .001 | < .001 |
| Monkey M | 50–70 Hz (mid-γ) | dPul | 438 | < .001 | .82 | < .001 |
| Monkey M | 50–70 Hz (mid-γ) | MD | 154 | .07 | .002 | < .001 |
| Monkey M | 70–120 Hz (high-γ) | VP | 180 | < .001 | < .001 | .37 |
| Monkey M | 70–120 Hz (high-γ) | dPul | 438 | < .001 | .04 | < .001 |
| Monkey M | 70–120 Hz (high-γ) | MD | 154 | .30 | .81 | .32 |

Panel C. Planned Wilcoxon signed-rank tests (Post-R vs Pre-R).

| Monkey | Band | Target | Condition | n | n (Δ > 0) | n (Δ < 0) | n (tie) | Mdn Pre-R | Mdn Post-R | Mdn Δ | M Pre-R | M Post-R | % increased | W | Z | p | r | FDR q | FDR sig. |
|---|---|---|---|---|---|---|---|---|---|---|---|---|---|---|---|---|---|---|---|
| Monkey B | 4–8 Hz (θ) | VP | Rest | 18 | 12 | 6 | 0 | -0.65 | 0.89 | 1.50 | -0.76 | 0.94 | 66.7 | 35 | 2.20 | .03 | 0.52 | .03 | Yes |
| Monkey B | 4–8 Hz (θ) | VP | Task | 18 | 12 | 6 | 0 | -0.76 | 0.50 | 1.41 | -1.72 | 1.50 | 66.7 | 35 | 2.20 | .03 | 0.52 | .03 | Yes |
| Monkey B | 4–8 Hz (θ) | dPul | Rest | 144 | 107 | 37 | 0 | -0.58 | 0.61 | 1.21 | -1.22 | 1.57 | 74.3 | 2035 | 6.35 | < .001 | 0.53 | < .001 | Yes |
| Monkey B | 4–8 Hz (θ) | dPul | Task | 144 | 103 | 41 | 0 | -0.65 | 1.00 | 1.35 | -3.06 | 3.75 | 71.5 | 1901 | 6.62 | < .001 | 0.55 | < .001 | Yes |
| Monkey B | 4–8 Hz (θ) | MD | Rest | 62 | 46 | 16 | 0 | -0.61 | 1.09 | 1.98 | -1.11 | 1.48 | 74.2 | 296 | 4.77 | < .001 | 0.61 | < .001 | Yes |
| Monkey B | 4–8 Hz (θ) | MD | Task | 62 | 46 | 16 | 0 | -1.06 | 1.33 | 1.82 | -3.15 | 3.87 | 74.2 | 282 | 4.87 | < .001 | 0.62 | < .001 | Yes |
| Monkey B | 8–14 Hz (α) | VP | Rest | 18 | 9 | 9 | 0 | -0.19 | 0.08 | 0.04 | -0.11 | 0.18 | 50.0 | 63 | 0.98 | .35 | 0.23 | .42 | No |
| Monkey B | 8–14 Hz (α) | VP | Task | 18 | 10 | 8 | 0 | 0.01 | 0.14 | 0.02 | -0.14 | 0.37 | 55.6 | 69 | 0.72 | .50 | 0.17 | .54 | No |
| Monkey B | 8–14 Hz (α) | dPul | Rest | 144 | 96 | 48 | 0 | -0.35 | 0.39 | 0.65 | -0.41 | 0.76 | 66.7 | 2899 | 4.63 | < .001 | 0.39 | < .001 | Yes |
| Monkey B | 8–14 Hz (α) | dPul | Task | 144 | 84 | 60 | 0 | -0.13 | 0.45 | 0.87 | -0.09 | 0.71 | 58.3 | 3646 | 3.14 | .002 | 0.26 | .003 | Yes |
| Monkey B | 8–14 Hz (α) | MD | Rest | 62 | 44 | 18 | 0 | -0.22 | 0.68 | 0.91 | -0.55 | 1.26 | 71.0 | 412 | 3.96 | < .001 | 0.50 | < .001 | Yes |
| Monkey B | 8–14 Hz (α) | MD | Task | 62 | 36 | 26 | 0 | 0.07 | 0.65 | 0.56 | -1.12 | 2.00 | 58.1 | 634 | 2.40 | .02 | 0.30 | .02 | Yes |
| Monkey B | 14–30 Hz (β) | VP | Rest | 18 | 8 | 10 | 0 | -0.01 | -0.12 | -0.19 | -0.15 | -0.06 | 44.4 | 81 | 0.20 | .87 | 0.05 | .87 | No |
| Monkey B | 14–30 Hz (β) | VP | Task | 18 | 6 | 12 | 0 | 0.24 | -0.41 | -0.89 | 0.25 | -0.19 | 33.3 | 50 | -1.55 | .13 | -0.36 | .22 | No |
| Monkey B | 14–30 Hz (β) | dPul | Rest | 144 | 77 | 67 | 0 | -0.04 | -0.00 | 0.07 | 0.03 | 0.24 | 53.5 | 4629 | 1.18 | .24 | 0.10 | .29 | No |
| Monkey B | 14–30 Hz (β) | dPul | Task | 144 | 72 | 72 | 0 | 0.16 | 0.00 | -0.00 | 0.37 | 0.11 | 50.0 | 4917 | -0.60 | .55 | -0.05 | .60 | No |
| Monkey B | 14–30 Hz (β) | MD | Rest | 62 | 39 | 23 | 0 | -0.20 | 0.28 | 0.42 | -0.27 | 0.43 | 62.9 | 670 | 2.15 | .03 | 0.27 | .06 | No |
| Monkey B | 14–30 Hz (β) | MD | Task | 62 | 25 | 37 | 0 | 0.23 | -0.10 | -0.66 | 0.03 | 0.10 | 40.3 | 809 | -1.17 | .24 | -0.15 | .29 | No |

### Table A5, Panel C (continued)

| Monkey | Band | Target | Condition | n | n (Δ > 0) | n (Δ < 0) | n (tie) | Mdn Pre-R | Mdn Post-R | Mdn Δ | M Pre-R | M Post-R | % increased | W | Z | p | r | FDR q | FDR sig. |
|---|---|---|---|---|---|---|---|---|---|---|---|---|---|---|---|---|---|---|---|
| Monkey B | 30–50 Hz (low-γ) | VP | Rest | 18 | 13 | 5 | 0 | -0.15 | 0.63 | 1.02 | -0.23 | 0.61 | 72.2 | 15 | 3.07 | .001 | 0.72 | .002 | Yes |
| Monkey B | 30–50 Hz (low-γ) | VP | Task | 18 | 10 | 8 | 0 | -0.57 | 0.04 | 0.32 | -0.22 | 0.07 | 55.6 | 66 | 0.85 | .42 | 0.20 | .42 | No |
| Monkey B | 30–50 Hz (low-γ) | dPul | Rest | 144 | 102 | 42 | 0 | -0.33 | 0.38 | 0.54 | -0.17 | 0.48 | 70.8 | 2427 | 5.57 | < .001 | 0.46 | < .001 | Yes |
| Monkey B | 30–50 Hz (low-γ) | dPul | Task | 144 | 93 | 51 | 0 | -0.30 | 0.39 | 0.58 | -0.04 | 0.48 | 64.6 | 2731 | 4.96 | < .001 | 0.41 | < .001 | Yes |
| Monkey B | 30–50 Hz (low-γ) | MD | Rest | 62 | 44 | 18 | 0 | -0.57 | 0.41 | 1.04 | -0.51 | 0.60 | 71.0 | 319 | 4.61 | < .001 | 0.59 | < .001 | Yes |
| Monkey B | 30–50 Hz (low-γ) | MD | Task | 62 | 32 | 30 | 0 | -0.05 | 0.26 | 0.07 | -0.11 | 0.39 | 51.6 | 747 | 1.61 | .11 | 0.20 | .13 | No |
| Monkey B | 50–70 Hz (mid-γ) | VP | Rest | 18 | 10 | 8 | 0 | -0.09 | 0.04 | 0.15 | -0.05 | 0.14 | 55.6 | 71 | 0.63 | .55 | 0.15 | .55 | No |
| Monkey B | 50–70 Hz (mid-γ) | VP | Task | 18 | 11 | 7 | 0 | -0.31 | 0.24 | 0.84 | -0.41 | 0.40 | 61.1 | 34 | 2.24 | .02 | 0.53 | .03 | Yes |
| Monkey B | 50–70 Hz (mid-γ) | dPul | Rest | 144 | 99 | 45 | 0 | -0.33 | 0.18 | 0.45 | -0.17 | 0.36 | 68.8 | 2804 | 4.82 | < .001 | 0.40 | < .001 | Yes |
| Monkey B | 50–70 Hz (mid-γ) | dPul | Task | 144 | 102 | 42 | 0 | -0.34 | 0.44 | 0.64 | -0.12 | 0.45 | 70.8 | 2480 | 5.46 | < .001 | 0.46 | < .001 | Yes |
| Monkey B | 50–70 Hz (mid-γ) | MD | Rest | 62 | 46 | 16 | 0 | -0.47 | 0.25 | 0.74 | -0.41 | 0.60 | 74.2 | 348 | 4.41 | < .001 | 0.56 | < .001 | Yes |
| Monkey B | 50–70 Hz (mid-γ) | MD | Task | 62 | 36 | 26 | 0 | 0.01 | 0.29 | 0.33 | -0.09 | 0.41 | 58.1 | 624 | 2.47 | .01 | 0.31 | .02 | Yes |
| Monkey B | 70–120 Hz (high-γ) | VP | Rest | 18 | 14 | 4 | 0 | -0.24 | 0.34 | 0.50 | -0.19 | 0.47 | 77.8 | 29 | 2.46 | .01 | 0.58 | .01 | Yes |
| Monkey B | 70–120 Hz (high-γ) | VP | Task | 18 | 15 | 3 | 0 | -0.28 | 0.46 | 0.66 | -0.31 | 0.55 | 83.3 | 20 | 2.85 | .003 | 0.67 | .004 | Yes |
| Monkey B | 70–120 Hz (high-γ) | dPul | Rest | 144 | 102 | 42 | 0 | -0.35 | 0.32 | 0.64 | -0.18 | 0.39 | 70.8 | 2577 | 5.27 | < .001 | 0.44 | < .001 | Yes |

| Monkey | Band | Target | Condition | n | n ($\Delta > 0$) | n ($\Delta < 0$) | n (tie) | Mdn Pre-R | Mdn Post-R | Mdn $\Delta$ | M Pre-R | M Post-R | % increased | W | Z | p | r | FDR q | FDR sig. |
| --- | --- | --- | --- | --- | --- | --- | --- | --- | --- | --- | --- | --- | --- | --- | --- | --- | --- | --- | --- |
| Monkey B | 70–120 Hz (high-$\gamma$) | dPul | Task | 144 | 103 | 41 | 0 | -0.30 | 0.27 | 0.40 | -0.13 | 0.48 | 71.5 | 2519 | 5.39 | < .001 | 0.45 | < .001 | Yes |
| Monkey B | 70–120 Hz (high-$\gamma$) | MD | Rest | 62 | 46 | 16 | 0 | -0.42 | 0.30 | 0.58 | -0.40 | 0.46 | 74.2 | 291 | 4.81 | < .001 | 0.61 | < .001 | Yes |
| Monkey B | 70–120 Hz (high-$\gamma$) | MD | Task | 62 | 47 | 15 | 0 | -0.34 | 0.35 | 0.66 | -0.27 | 0.47 | 75.8 | 386 | 4.14 | < .001 | 0.53 | < .001 | Yes |

#### Table A5, Panel C (continued)

| Monkey | Band | Target | Condition | n | n (Δ > 0) | n (Δ < 0) | n (tie) | Mdn Pre-R | Mdn Post-R | Mdn Δ | M Pre-R | M Post-R | % increased | W | Z | p | r | FDR q | FDR sig. |
|---|---|---|---|---|---|---|---|---|---|---|---|---|---|---|---|---|---|---|---|
| Monkey M | 4–8 Hz (θ) | VP | Rest | 180 | 111 | 69 | 0 | -0.03 | 0.19 | 0.10 | -0.03 | 0.13 | 61.7 | 6819 | 1.89 | .06 | 0.14 | .06 | No |
| Monkey M | 4–8 Hz (θ) | VP | Task | 180 | 56 | 124 | 0 | 0.41 | -0.40 | -0.81 | 0.34 | -0.31 | 31.1 | 3680 | -6.38 | < .001 | -0.48 | < .001 | Yes |
| Monkey M | 4–8 Hz (θ) | dPul | Rest | 438 | 371 | 67 | 0 | -0.63 | 0.42 | 1.06 | -0.56 | 0.44 | 84.7 | 9045 | 14.72 | < .001 | 0.70 | < .001 | Yes |
| Monkey M | 4–8 Hz (θ) | dPul | Task | 438 | 293 | 145 | 0 | -0.42 | 0.56 | 0.97 | -0.35 | 0.44 | 66.9 | 21745 | 9.93 | < .001 | 0.47 | < .001 | Yes |
| Monkey M | 4–8 Hz (θ) | MD | Rest | 154 | 113 | 41 | 0 | -0.09 | 0.11 | 0.25 | -0.20 | 0.08 | 73.4 | 2884 | 5.56 | < .001 | 0.45 | < .001 | Yes |
| Monkey M | 4–8 Hz (θ) | MD | Task | 154 | 110 | 44 | 0 | -0.65 | 0.30 | 1.08 | -0.36 | 0.32 | 71.4 | 3084 | 5.20 | < .001 | 0.42 | < .001 | Yes |
| Monkey M | 8–14 Hz (α) | VP | Rest | 180 | 139 | 41 | 0 | -0.39 | 0.50 | 0.85 | -0.35 | 0.54 | 77.2 | 2050 | 8.71 | < .001 | 0.65 | < .001 | Yes |
| Monkey M | 8–14 Hz (α) | VP | Task | 180 | 79 | 101 | 0 | -0.11 | -0.29 | -0.13 | -0.00 | -0.07 | 43.9 | 7830 | -0.45 | .65 | -0.03 | .65 | No |
| Monkey M | 8–14 Hz (α) | dPul | Rest | 438 | 347 | 91 | 0 | -0.46 | 0.64 | 1.02 | -0.59 | 0.68 | 79.2 | 8367 | 14.98 | < .001 | 0.72 | < .001 | Yes |
| Monkey M | 8–14 Hz (α) | dPul | Task | 438 | 326 | 112 | 0 | -0.54 | 0.24 | 0.67 | -0.43 | 0.30 | 74.4 | 21008 | 10.21 | < .001 | 0.49 | < .001 | Yes |
| Monkey M | 8–14 Hz (α) | MD | Rest | 154 | 123 | 31 | 0 | -0.66 | 0.87 | 1.88 | -0.67 | 0.82 | 79.9 | 821 | 9.28 | < .001 | 0.75 | < .001 | Yes |
| Monkey M | 8–14 Hz (α) | MD | Task | 154 | 113 | 41 | 0 | -0.70 | 0.10 | 0.93 | -0.52 | 0.13 | 73.4 | 2843 | 5.64 | < .001 | 0.45 | < .001 | Yes |
| Monkey M | 14–30 Hz (β) | VP | Rest | 180 | 135 | 45 | 0 | -0.14 | 0.72 | 0.79 | -0.26 | 0.57 | 75.0 | 2608 | 7.91 | < .001 | 0.59 | < .001 | Yes |
| Monkey M | 14–30 Hz (β) | VP | Task | 180 | 127 | 53 | 0 | -0.19 | 0.57 | 0.92 | -0.27 | 0.42 | 70.6 | 2739 | 7.72 | < .001 | 0.58 | < .001 | Yes |
| Monkey M | 14–30 Hz (β) | dPul | Rest | 438 | 343 | 95 | 0 | -0.61 | 0.54 | 0.87 | -0.44 | 0.53 | 78.3 | 12425 | 13.45 | < .001 | 0.64 | < .001 | Yes |
| Monkey M | 14–30 Hz (β) | dPul | Task | 438 | 312 | 126 | 0 | -0.27 | 0.43 | 0.76 | -0.21 | 0.34 | 71.2 | 23471 | 9.28 | < .001 | 0.44 | < .001 | Yes |
| Monkey M | 14–30 Hz (β) | MD | Rest | 154 | 114 | 40 | 0 | -0.08 | 0.41 | 0.60 | -0.03 | 0.45 | 74.0 | 1807 | 7.50 | < .001 | 0.60 | < .001 | Yes |
| Monkey M | 14–30 Hz (β) | MD | Task | 154 | 74 | 80 | 0 | -0.14 | -0.39 | -0.18 | -0.05 | -0.16 | 48.1 | 5224 | -1.34 | .18 | -0.11 | .27 | No |

### Table A5, Panel C (continued)

| Monkey | Band | Target | Condition | n | n (Δ > 0) | n (Δ < 0) | n (tie) | Mdn Pre-R | Mdn Post-R | Mdn Δ | M Pre-R | M Post-R | % increased | W | Z | p | r | FDR q | FDR sig. |
|---|---|---|---|---|---|---|---|---|---|---|---|---|---|---|---|---|---|---|---|
| Monkey M | 30–50 Hz (low-γ) | VP | Rest | 180 | 150 | 30 | 0 | -0.22 | 0.34 | 0.70 | -0.20 | 0.37 | 83.3 | 2892 | 7.50 | < .001 | 0.56 | < .001 | Yes |
| Monkey M | 30–50 Hz (low-γ) | VP | Task | 180 | 139 | 41 | 0 | -0.24 | 0.41 | 0.62 | -0.20 | 0.41 | 77.2 | 2574 | 7.96 | < .001 | 0.59 | < .001 | Yes |
| Monkey M | 30–50 Hz (low-γ) | dPul | Rest | 438 | 284 | 154 | 0 | -0.37 | 0.20 | 0.61 | -0.38 | 0.41 | 64.8 | 22290 | 9.73 | < .001 | 0.46 | < .001 | Yes |
| Monkey M | 30–50 Hz (low-γ) | dPul | Task | 438 | 241 | 197 | 0 | 0.06 | 0.08 | 0.11 | 0.08 | 0.11 | 55.0 | 45300 | 1.05 | .30 | 0.05 | .32 | No |
| Monkey M | 30–50 Hz (low-γ) | MD | Rest | 154 | 99 | 55 | 0 | 0.07 | 0.32 | 0.46 | -0.13 | 0.30 | 64.3 | 3082 | 5.21 | < .001 | 0.42 | < .001 | Yes |
| Monkey M | 30–50 Hz (low-γ) | MD | Task | 154 | 69 | 85 | 0 | -0.02 | -0.16 | -0.13 | 0.07 | -0.15 | 44.8 | 4708 | -2.27 | .02 | -0.18 | .03 | Yes |
| Monkey M | 50–70 Hz (mid-γ) | VP | Rest | 180 | 127 | 53 | 0 | -0.36 | 0.11 | 0.44 | -0.39 | 0.19 | 70.6 | 3751 | 6.28 | < .001 | 0.47 | < .001 | Yes |
| Monkey M | 50–70 Hz (mid-γ) | VP | Task | 180 | 110 | 70 | 0 | -0.11 | 0.17 | 0.27 | -0.04 | 0.18 | 61.1 | 6416 | 2.47 | .01 | 0.18 | .02 | Yes |
| Monkey M | 50–70 Hz (mid-γ) | dPul | Rest | 438 | 258 | 180 | 0 | -0.09 | 0.24 | 0.26 | -0.24 | 0.41 | 58.9 | 31527 | 6.24 | < .001 | 0.30 | < .001 | Yes |
| Monkey M | 50–70 Hz (mid-γ) | dPul | Task | 438 | 257 | 181 | 0 | -0.04 | 0.24 | 0.24 | -0.07 | 0.24 | 58.7 | 34052 | 5.29 | < .001 | 0.25 | < .001 | Yes |
| Monkey M | 50–70 Hz (mid-γ) | MD | Rest | 154 | 97 | 57 | 0 | -0.12 | 0.34 | 0.37 | -0.04 | 0.26 | 63.0 | 3688 | 4.11 | < .001 | 0.33 | < .001 | Yes |
| Monkey M | 50–70 Hz (mid-γ) | MD | Task | 154 | 53 | 101 | 0 | 0.19 | -0.28 | -0.45 | 0.23 | -0.25 | 34.4 | 3096 | -5.18 | < .001 | -0.42 | < .001 | Yes |
| Monkey M | 70–120 Hz (high-γ) | VP | Rest | 180 | 120 | 60 | 0 | -0.24 | 0.02 | 0.40 | -0.24 | 0.15 | 66.7 | 4304 | 5.49 | < .001 | 0.41 | < .001 | Yes |
| Monkey M | 70–120 Hz (high-γ) | VP | Task | 180 | 113 | 67 | 0 | -0.09 | 0.24 | 0.35 | -0.11 | 0.20 | 62.8 | 5003 | 4.49 | < .001 | 0.33 | < .001 | Yes |
| Monkey M | 70–120 Hz (high-γ) | dPul | Rest | 438 | 305 | 133 | 0 | -0.26 | 0.27 | 0.49 | -0.32 | 0.45 | 69.6 | 21834 | 9.90 | < .001 | 0.47 | < .001 | Yes |

| Monkey | Band | Target | Condition | n | n ($\Delta > 0$) | n ($\Delta < 0$) | n (tie) | Mdn Pre-R | Mdn Post-R | Mdn $\Delta$ | M Pre-R | M Post-R | % increased | W | Z | p | r | FDR q | FDR sig. |
|---|---|---|---|---|---|---|---|---|---|---|---|---|---|---|---|---|---|---|---|
| Monkey M | 70–120 Hz (high-$\gamma$) | dPul | Task | 438 | 250 | 188 | 0 | -0.07 | 0.13 | 0.17 | -0.08 | 0.13 | 57.1 | 37194 | 4.10 | < .001 | 0.20 | < .001 | Yes |
| Monkey M | 70–120 Hz (high-$\gamma$) | MD | Rest | 154 | 77 | 77 | 0 | 0.07 | 0.01 | -0.00 | 0.04 | 0.04 | 50.0 | 5901 | -0.12 | .90 | -0.01 | .90 | No |
| Monkey M | 70–120 Hz (high-$\gamma$) | MD | Task | 154 | 73 | 81 | 0 | 0.01 | -0.01 | -0.10 | 0.10 | -0.00 | 47.4 | 5257 | -1.28 | .20 | -0.10 | .22 | No |

*Note. Outcomes are surrogate-normalized band-limited power. Omnibus: Gaussian GEE, Wald $\chi^2(1)$. Epoch and $\beta$ are the average of the Rest and Task post-R − pre-R differences. Condition is the average of the Task − Rest differences in the two windows. Epoch FDR q: BH correction across 36 omnibus families (6 bands × 2 monkeys × 3 targets). Wilcoxon FDR q: BH correction within each frequency band (12 tests per band).*

**Table A6. Band-limited LFP power modulation latency.**

Panel A. Significantly modulated sites by nucleus and condition (n and median latency).

| Monkey | Band | Nucleus | Rest n | Rest Mdn (ms) | Task n | Task Mdn (ms) |
|---|---|---|---|---|---|---|
| Monkey B | 4–8 Hz (θ) | VP | 6 | 90 | 5 | 130 |
| Monkey B | 4–8 Hz (θ) | dPul | 37 | 130 | 58 | 120 |
| Monkey B | 4–8 Hz (θ) | MD | 20 | 115 | 38 | 120 |
| Monkey B | 8–14 Hz (α) | VP | 2 | 45 | 4 | 80 |
| Monkey B | 8–14 Hz (α) | dPul | 38 | 120 | 55 | 100 |
| Monkey B | 8–14 Hz (α) | MD | 25 | 100 | 33 | 80 |
| Monkey B | 14–30 Hz (β) | VP | 4 | 55 | 7 | 180 |
| Monkey B | 14–30 Hz (β) | dPul | 38 | 80 | 62 | 120 |
| Monkey B | 14–30 Hz (β) | MD | 32 | 95 | 39 | 100 |
| Monkey B | 30–50 Hz (low-γ) | VP | 2 | 40 | 2 | 55 |
| Monkey B | 30–50 Hz (low-γ) | dPul | 34 | 130 | 38 | 115 |
| Monkey B | 30–50 Hz (low-γ) | MD | 22 | 135 | 21 | 90 |
| Monkey B | 50–70 Hz (mid-γ) | VP | 2 | 30 | 5 | 150 |
| Monkey B | 50–70 Hz (mid-γ) | dPul | 28 | 115 | 30 | 110 |
| Monkey B | 50–70 Hz (mid-γ) | MD | 19 | 130 | 17 | 80 |
| Monkey B | 70–120 Hz (high-γ) | VP | 5 | 150 | 6 | 120 |
| Monkey B | 70–120 Hz (high-γ) | dPul | 28 | 120 | 29 | 110 |
| Monkey B | 70–120 Hz (high-γ) | MD | 17 | 80 | 16 | 70 |
| Monkey M | 4–8 Hz (θ) | VP | 2 | 75 | 4 | 95 |
| Monkey M | 4–8 Hz (θ) | dPul | 0 | — | 1 | 0 |
| Monkey M | 4–8 Hz (θ) | MD | 0 | — | 0 | — |
| Monkey M | 8–14 Hz (α) | VP | 15 | 250 | 7 | 150 |
| Monkey M | 8–14 Hz (α) | dPul | 37 | 100 | 18 | 160 |
| Monkey M | 8–14 Hz (α) | MD | 0 | — | 0 | — |
| Monkey M | 14–30 Hz (β) | VP | 8 | 150 | 3 | 100 |
| Monkey M | 14–30 Hz (β) | dPul | 36 | 250 | 31 | 150 |
| Monkey M | 14–30 Hz (β) | MD | 0 | — | 23 | 230 |
| Monkey M | 30–50 Hz (low-γ) | VP | 21 | 70 | 21 | 110 |
| Monkey M | 30–50 Hz (low-γ) | dPul | 57 | 130 | 11 | 130 |
| Monkey M | 30–50 Hz (low-γ) | MD | 0 | — | 7 | 90 |
| Monkey M | 50–70 Hz (mid-γ) | VP | 22 | 70 | 12 | 110 |
| Monkey M | 50–70 Hz (mid-γ) | dPul | 72 | 120 | 34 | 120 |
| Monkey M | 50–70 Hz (mid-γ) | MD | 5 | 200 | 6 | 135 |
| Monkey M | 70–120 Hz (high-γ) | VP | 27 | 80 | 13 | 100 |
| Monkey M | 70–120 Hz (high-γ) | dPul | 86 | 120 | 16 | 115 |
| Monkey M | 70–120 Hz (high-γ) | MD | 10 | 80 | 6 | 95 |

Panel B. Cross-band summary (nuclei-pooled medians).

| Band | n | B Rest Mdn (n) | B Task Mdn (n) | M Rest Mdn (n) | M Task Mdn (n) | Omnibus notes |
| --- | --- | --- | --- | --- | --- | --- |
| 4–8 Hz (θ) | 171 | 120 (n=63) | 120 (n=101) | 75 (n=2) | 90 (n=5) | Monkey B: Condition; Monkey M: skipped (n=7) |
| 8–14 Hz (α) | 234 | 110 (n=65) | 100 (n=92) | 100 (n=52) | 160 (n=25) | Monkey B: Nucleus; Monkey M: Nucleus+Condition+Nucleus × Condition |
| 14–30 Hz (β) | 283 | 90 (n=74) | 120 (n=108) | 250 (n=44) | 230 (n=57) | Monkey B: Condition; Monkey M: Nucleus+Condition |
| 30–50 Hz (low-γ) | 236 | 125 (n=58) | 100 (n=61) | 120 (n=78) | 110 (n=39) | Monkey B: ns; Monkey M: Nucleus |
| 50–70 Hz (mid-γ) | 252 | 90 (n=49) | 110 (n=52) | 120 (n=99) | 120 (n=52) | Monkey B: ns; Monkey M: Nucleus |
| 70–120 Hz (high-γ) | 259 | 120 (n=50) | 100 (n=51) | 120 (n=123) | 110 (n=35) | Monkey B: Condition; Monkey M: ns |

#### Panel C. OLS Type II ANOVA.

| Band | Monkey | Effect | n | df1 | df2 | F | p |
|---|---|---|---|---|---|---|---|
| 4–8 Hz (θ) | Monkey B | Condition | 164 | 1 | 158 | 4.18 | .04 |
| 4–8 Hz (θ) | Monkey B | Nucleus | 164 | 2 | 158 | 2.54 | .08 |
| 4–8 Hz (θ) | Monkey B | Nucleus × Condition | 164 | 2 | 158 | 0.53 | .59 |
| 4–8 Hz (θ) | Monkey M | Skipped | 7 | — | — | — | — |
| 8–14 Hz (α) | Monkey B | Condition | 157 | 1 | 151 | 1.06 | .31 |
| 8–14 Hz (α) | Monkey B | Nucleus | 157 | 2 | 151 | 5.36 | .006 |
| 8–14 Hz (α) | Monkey B | Nucleus × Condition | 157 | 2 | 151 | 0.69 | .50 |
| 8–14 Hz (α) | Monkey M | Condition | 77 | 1 | 73 | 20.59 | < .001 |
| 8–14 Hz (α) | Monkey M | Nucleus | 77 | 1 | 73 | 73.34 | < .001 |
| 8–14 Hz (α) | Monkey M | Nucleus × Condition | 77 | 1 | 73 | 54.98 | < .001 |
| 14–30 Hz (β) | Monkey B | Condition | 182 | 1 | 176 | 5.61 | .02 |
| 14–30 Hz (β) | Monkey B | Nucleus | 182 | 2 | 176 | 0.36 | .70 |
| 14–30 Hz (β) | Monkey B | Nucleus × Condition | 182 | 2 | 176 | 1.49 | .23 |
| 14–30 Hz (β) | Monkey M | Condition | 78 | 1 | 74 | 16.06 | < .001 |
| 14–30 Hz (β) | Monkey M | Nucleus | 78 | 1 | 74 | 5.06 | .03 |
| 14–30 Hz (β) | Monkey M | Nucleus × Condition | 78 | 1 | 74 | 2.13 | .15 |
| 30–50 Hz (low-γ) | Monkey B | Condition | 119 | 1 | 113 | 1.49 | .23 |
| 30–50 Hz (low-γ) | Monkey B | Nucleus | 119 | 2 | 113 | 2.93 | .06 |
| 30–50 Hz (low-γ) | Monkey B | Nucleus × Condition | 119 | 2 | 113 | 1.09 | .34 |
| 30–50 Hz (low-γ) | Monkey M | Condition | 110 | 1 | 106 | 3.76 | .06 |
| 30–50 Hz (low-γ) | Monkey M | Nucleus | 110 | 1 | 106 | 14.94 | < .001 |
| 30–50 Hz (low-γ) | Monkey M | Nucleus × Condition | 110 | 1 | 106 | 1.04 | .31 |
| 50–70 Hz (mid-γ) | Monkey B | Condition | 101 | 1 | 95 | 0.16 | .69 |
| 50–70 Hz (mid-γ) | Monkey B | Nucleus | 101 | 2 | 95 | 1.40 | .25 |
| 50–70 Hz (mid-γ) | Monkey B | Nucleus × Condition | 101 | 2 | 95 | 2.18 | .12 |
| 50–70 Hz (mid-γ) | Monkey M | Condition | 151 | 1 | 145 | 0.23 | .64 |
| 50–70 Hz (mid-γ) | Monkey M | Nucleus | 151 | 2 | 145 | 5.78 | .004 |
| 50–70 Hz (mid-γ) | Monkey M | Nucleus × Condition | 151 | 2 | 145 | 2.25 | .11 |
| 70–120 Hz (high-γ) | Monkey B | Condition | 101 | 1 | 95 | 5.09 | .03 |
| 70–120 Hz (high-γ) | Monkey B | Nucleus | 101 | 2 | 95 | 2.43 | .09 |
| 70–120 Hz (high-γ) | Monkey B | Nucleus × Condition | 101 | 2 | 95 | 0.25 | .78 |
| 70–120 Hz (high-γ) | Monkey M | Condition | 158 | 1 | 152 | 0.53 | .47 |
| 70–120 Hz (high-γ) | Monkey M | Nucleus | 158 | 2 | 152 | 1.57 | .21 |
| 70–120 Hz (high-γ) | Monkey M | Nucleus × Condition | 158 | 2 | 152 | 0.64 | .53 |

Panel D. Permutation Type II ANOVA (10,000 permutations).

| Band | Monkey | Effect | F | Permutation p |
|---|---|---|---|---|
| 4–8 Hz (θ) | Monkey B | Condition | 4.18 | .04 |
| 4–8 Hz (θ) | Monkey B | Nucleus | 2.54 | .08 |
| 4–8 Hz (θ) | Monkey B | Nucleus × Condition | 0.53 | .59 |
| 4–8 Hz (θ) | Monkey M | Skipped | — | — |
| 8–14 Hz (α) | Monkey B | Condition | 1.06 | .30 |
| 8–14 Hz (α) | Monkey B | Nucleus | 5.36 | .006 |
| 8–14 Hz (α) | Monkey B | Nucleus × Condition | 0.69 | .50 |
| 8–14 Hz (α) | Monkey M | Condition | 20.59 | < .001 |
| 8–14 Hz (α) | Monkey M | Nucleus | 73.34 | < .001 |
| 8–14 Hz (α) | Monkey M | Nucleus × Condition | 54.98 | < .001 |
| 14–30 Hz (β) | Monkey B | Condition | 5.61 | .02 |
| 14–30 Hz (β) | Monkey B | Nucleus | 0.36 | .70 |
| 14–30 Hz (β) | Monkey B | Nucleus × Condition | 1.49 | .23 |
| 14–30 Hz (β) | Monkey M | Condition | 16.06 | < .001 |
| 14–30 Hz (β) | Monkey M | Nucleus | 5.06 | .03 |
| 14–30 Hz (β) | Monkey M | Nucleus × Condition | 2.13 | .15 |
| 30–50 Hz (low-γ) | Monkey B | Condition | 1.49 | .22 |
| 30–50 Hz (low-γ) | Monkey B | Nucleus | 2.93 | .05 |
| 30–50 Hz (low-γ) | Monkey B | Nucleus × Condition | 1.09 | .35 |
| 30–50 Hz (low-γ) | Monkey M | Condition | 3.76 | .05 |
| 30–50 Hz (low-γ) | Monkey M | Nucleus | 14.94 | < .001 |
| 30–50 Hz (low-γ) | Monkey M | Nucleus × Condition | 1.04 | .31 |
| 50–70 Hz (mid-γ) | Monkey B | Condition | 0.16 | .69 |
| 50–70 Hz (mid-γ) | Monkey B | Nucleus | 1.40 | .26 |
| 50–70 Hz (mid-γ) | Monkey B | Nucleus × Condition | 2.18 | .11 |
| 50–70 Hz (mid-γ) | Monkey M | Condition | 0.23 | .63 |
| 50–70 Hz (mid-γ) | Monkey M | Nucleus | 5.78 | .004 |
| 50–70 Hz (mid-γ) | Monkey M | Nucleus × Condition | 2.25 | .11 |
| 70–120 Hz (high-γ) | Monkey B | Condition | 5.09 | .03 |
| 70–120 Hz (high-γ) | Monkey B | Nucleus | 2.43 | .09 |
| 70–120 Hz (high-γ) | Monkey B | Nucleus × Condition | 0.25 | .79 |
| 70–120 Hz (high-γ) | Monkey M | Condition | 0.53 | .47 |
| 70–120 Hz (high-γ) | Monkey M | Nucleus | 1.57 | .21 |
| 70–120 Hz (high-γ) | Monkey M | Nucleus × Condition | 0.64 | .54 |

Panel E. Gaussian GEE equal-weight marginal tests (site cluster).

| Band | Monkey | n | Nucleus $\chi^2$ | Nucleus df | Nucleus p | Condition $\chi^2$ | Condition df | Condition p | Note |
|---|---|---|---|---|---|---|---|---|---|
| 4–8 Hz (θ) | Monkey B | 164 | 3.52 | 2 | .17 | 0.33 | 1 | .57 | |
| 4–8 Hz (θ) | Monkey M | 7 | — | — | — | — | — | — | skipped n=7 |
| 8–14 Hz (α) | Monkey B | 157 | 14.88 | 2 | < .001 | 0.54 | 1 | .46 | |
| 8–14 Hz (α) | Monkey M | 77 | 74.89 | 1 | < .001 | 2.65 | 1 | .10 | |
| 14–30 Hz (β) | Monkey B | 182 | 0.43 | 2 | .80 | 7.16 | 1 | .007 | |
| 14–30 Hz (β) | Monkey M | 78 | 3.50 | 1 | .06 | 4.15 | 1 | .04 | |
| 30–50 Hz (low-γ) | Monkey B | 119 | 120.09 | 2 | < .001 | 0.92 | 1 | .34 | |
| 30–50 Hz (low-γ) | Monkey M | 110 | 4.69 | 1 | .03 | 3.61 | 1 | .06 | |
| 50–70 Hz (mid-γ) | Monkey B | 101 | 1.52 | 2 | .47 | 0.26 | 1 | .61 | |
| 50–70 Hz (mid-γ) | Monkey M | 151 | 8.38 | 2 | .02 | 0.08 | 1 | .77 | |
| 70–120 Hz (high-γ) | Monkey B | 101 | 4.03 | 2 | .13 | 5.30 | 1 | .02 | |
| 70–120 Hz (high-γ) | Monkey M | 158 | 1.52 | 2 | .47 | 0.73 | 1 | .39 | |

*Note. Latency = time (ms relative to R-peak) of the maximum absolute test statistic within the largest significant cluster. Panel A: n is the number of significantly modulated sites in that monkey × band × nucleus × Rest/Task cell; Mdn is the median latency (ms). Panel B pools nuclei within monkey × band × condition. No pairwise follow-up contrasts were performed. OLS ANOVA reports $F(df1, df2)$. GEE Wald tests are equal-weight averages across the other factor and report $\chi^2(df)$. Omnibus models were not fitted for monkey × band combinations with too few latencies (see Methods). Monkey M, α: MD contributed no latencies, so the ANOVA is VP and dPul ($n = 77$). Monkey M, β and low-γ: MD was absent from Rest, so those sites were omitted (β $n = 78$; low-γ $n = 110$).*

**Table A7. Pre-R versus post-R band-limited LFP inter-trial phase coherence (ITPC).**

Panel A. Omnibus generalized estimating equation (GEE) models.

| Monkey | Band | Target | n | Epoch $\chi^2$ | Epoch df | Epoch p | Epoch FDR q | Condition $\chi^2$ | Condition df | Condition p | Interaction $\chi^2$ | Interaction df | Interaction p | β (Post − Pre) [95% CI] |
|---|---|---|---|---|---|---|---|---|---|---|---|---|---|---|
| Monkey B | 4–8 Hz (θ) | VP | 18 | 49.00 | 1 | < .001 | < .001 | 5.87 | 1 | .02 | 4.66 | 1 | .03 | 11.81 [8.51, 15.12] |
| Monkey B | 4–8 Hz (θ) | dPul | 144 | 157.44 | 1 | < .001 | < .001 | 42.03 | 1 | < .001 | 52.18 | 1 | < .001 | 13.56 [11.44, 15.68] |
| Monkey B | 4–8 Hz (θ) | MD | 62 | 76.96 | 1 | < .001 | < .001 | 17.06 | 1 | < .001 | 23.81 | 1 | < .001 | 17.46 [13.56, 21.36] |
| Monkey B | 8–14 Hz (α) | VP | 18 | 23.26 | 1 | < .001 | < .001 | 4.74 | 1 | .03 | 1.41 | 1 | .24 | 3.58 [2.12, 5.03] |
| Monkey B | 8–14 Hz (α) | dPul | 144 | 71.15 | 1 | < .001 | < .001 | 20.71 | 1 | < .001 | 20.85 | 1 | < .001 | 5.71 [4.39, 7.04] |
| Monkey B | 8–14 Hz (α) | MD | 62 | 21.47 | 1 | < .001 | < .001 | 10.53 | 1 | .001 | 10.59 | 1 | .001 | 8.45 [4.87, 12.02] |
| Monkey B | 14–30 Hz (β) | VP | 18 | 40.35 | 1 | < .001 | < .001 | 1.40 | 1 | .24 | 6.48 | 1 | .01 | 3.18 [2.20, 4.16] |
| Monkey B | 14–30 Hz (β) | dPul | 144 | 65.85 | 1 | < .001 | < .001 | 22.12 | 1 | < .001 | 27.85 | 1 | < .001 | 2.37 [1.80, 2.94] |
| Monkey B | 14–30 Hz (β) | MD | 62 | 20.93 | 1 | < .001 | < .001 | 11.45 | 1 | < .001 | 5.24 | 1 | .02 | 3.51 [2.00, 5.01] |
| Monkey B | 30–50 Hz (low-γ) | VP | 18 | 7.87 | 1 | .005 | .009 | 9.96 | 1 | .002 | 1.82 | 1 | .18 | 0.94 [0.28, 1.59] |
| Monkey B | 30–50 Hz (low-γ) | dPul | 144 | 25.56 | 1 | < .001 | < .001 | 38.79 | 1 | < .001 | 9.53 | 1 | .002 | 0.63 [0.39, 0.88] |
| Monkey B | 30–50 Hz (low-γ) | MD | 62 | 7.64 | 1 | .006 | .009 | 26.43 | 1 | < .001 | 13.10 | 1 | < .001 | 0.93 [0.27, 1.59] |
| Monkey B | 50–70 Hz (mid-γ) | VP | 18 | 0.04 | 1 | .83 | .89 | 0.76 | 1 | .38 | 1.18 | 1 | .28 | 0.03 [-0.26, 0.32] |
| Monkey B | 50–70 Hz (mid-γ) | dPul | 144 | 1.30 | 1 | .25 | .33 | 1.49 | 1 | .22 | 1.89 | 1 | .17 | -0.06 [-0.16, 0.04] |
| Monkey B | 50–70 Hz (mid-γ) | MD | 62 | 21.57 | 1 | < .001 | < .001 | 6.41 | 1 | .01 | 0.03 | 1 | .85 | -0.28 [-0.40, -0.16] |
| Monkey B | 70–120 Hz (high-γ) | VP | 18 | 0.14 | 1 | .70 | .79 | 0.06 | 1 | .81 | 0.04 | 1 | .84 | 0.04 [-0.17, 0.25] |
| Monkey B | 70–120 Hz (high-γ) | dPul | 144 | 0.03 | 1 | .86 | .89 | 2.14 | 1 | .14 | 0.46 | 1 | .50 | 0.01 [-0.08, 0.10] |
| Monkey B | 70–120 Hz (high-γ) | MD | 62 | 0.01 | 1 | .94 | .94 | 0.60 | 1 | .44 | 0.45 | 1 | .50 | 0.00 [-0.12, 0.13] |

### Table A7, Panel A (continued)

| Monkey | Band | Target | n | Epoch $\chi^2$ | Epoch df | Epoch p | Epoch FDR q | Condition $\chi^2$ | Condition df | Condition p | Interaction $\chi^2$ | Interaction df | Interaction p | $\beta$ (Post − Pre) [95% CI] |
|---|---|---|---|---|---|---|---|---|---|---|---|---|---|---|
| Monkey M | 4–8 Hz ($\theta$) | VP | 180 | 120.72 | 1 | < .001 | < .001 | 5.26 | 1 | .02 | 0.51 | 1 | .47 | 1.32 [1.09, 1.56] |
| Monkey M | 4–8 Hz ($\theta$) | dPul | 438 | 398.01 | 1 | < .001 | < .001 | 0.04 | 1 | .84 | 0.60 | 1 | .44 | 2.13 [1.92, 2.34] |
| Monkey M | 4–8 Hz ($\theta$) | MD | 154 | 157.17 | 1 | < .001 | < .001 | 3.43 | 1 | .06 | 43.61 | 1 | < .001 | 1.28 [1.08, 1.48] |
| Monkey M | 8–14 Hz ($\alpha$) | VP | 180 | 21.23 | 1 | < .001 | < .001 | 38.01 | 1 | < .001 | 0.14 | 1 | .71 | 0.54 [0.31, 0.77] |
| Monkey M | 8–14 Hz ($\alpha$) | dPul | 438 | 2.36 | 1 | .12 | .17 | 0.54 | 1 | .46 | 15.04 | 1 | < .001 | 0.10 [-0.03, 0.23] |
| Monkey M | 8–14 Hz ($\alpha$) | MD | 154 | 0.83 | 1 | .36 | .45 | 0.45 | 1 | .50 | 0.98 | 1 | .32 | -0.04 [-0.12, 0.04] |
| Monkey M | 14–30 Hz ($\beta$) | VP | 180 | 54.62 | 1 | < .001 | < .001 | 29.31 | 1 | < .001 | 15.69 | 1 | < .001 | 0.73 [0.54, 0.92] |
| Monkey M | 14–30 Hz ($\beta$) | dPul | 438 | 49.99 | 1 | < .001 | < .001 | 160.56 | 1 | < .001 | 26.96 | 1 | < .001 | 0.35 [0.25, 0.44] |
| Monkey M | 14–30 Hz ($\beta$) | MD | 154 | 8.44 | 1 | .004 | .007 | 3.58 | 1 | .06 | 1.90 | 1 | .17 | 0.26 [0.09, 0.44] |
| Monkey M | 30–50 Hz (low-$\gamma$) | VP | 180 | 3.08 | 1 | .08 | .12 | 39.39 | 1 | < .001 | 16.77 | 1 | < .001 | 0.21 [-0.02, 0.44] |
| Monkey M | 30–50 Hz (low-$\gamma$) | dPul | 438 | 14.97 | 1 | < .001 | < .001 | 14.53 | 1 | < .001 | 0.38 | 1 | .54 | -0.15 [-0.22, -0.07] |
| Monkey M | 30–50 Hz (low-$\gamma$) | MD | 154 | 21.62 | 1 | < .001 | < .001 | 40.64 | 1 | < .001 | 7.62 | 1 | .006 | 0.27 [0.15, 0.38] |
| Monkey M | 50–70 Hz (mid-$\gamma$) | VP | 180 | 0.57 | 1 | .45 | .54 | 25.04 | 1 | < .001 | 0.43 | 1 | .51 | -0.03 [-0.11, 0.05] |
| Monkey M | 50–70 Hz (mid-$\gamma$) | dPul | 438 | 1.29 | 1 | .26 | .33 | 0.00 | 1 | .99 | 0.41 | 1 | .52 | -0.03 [-0.09, 0.02] |
| Monkey M | 50–70 Hz (mid-$\gamma$) | MD | 154 | 0.53 | 1 | .47 | .54 | 0.59 | 1 | .44 | 2.69 | 1 | .10 | -0.04 [-0.14, 0.07] |
| Monkey M | 70–120 Hz (high-$\gamma$) | VP | 180 | 0.03 | 1 | .87 | .89 | 1.15 | 1 | .28 | 15.63 | 1 | < .001 | 0.01 [-0.07, 0.08] |
| Monkey M | 70–120 Hz (high-$\gamma$) | dPul | 438 | 2.60 | 1 | .11 | .15 | 0.31 | 1 | .58 | 1.02 | 1 | .31 | 0.04 [-0.01, 0.09] |
| Monkey M | 70–120 Hz (high-$\gamma$) | MD | 154 | 4.75 | 1 | .03 | .05 | 0.97 | 1 | .33 | 12.57 | 1 | < .001 | 0.09 [0.01, 0.16] |

Panel B. Permutation-based omnibus tests (10,000 permutations).

| Monkey | Band | Target | n | Perm. epoch p | Perm. condition p | Perm. interaction p |
|---|---|---|---|---|---|---|
| Monkey B | 4–8 Hz (θ) | VP | 18 | < .001 | .02 | .05 |
| Monkey B | 4–8 Hz (θ) | dPul | 144 | < .001 | < .001 | < .001 |
| Monkey B | 4–8 Hz (θ) | MD | 62 | < .001 | < .001 | < .001 |
| Monkey B | 8–14 Hz (α) | VP | 18 | < .001 | .04 | .27 |
| Monkey B | 8–14 Hz (α) | dPul | 144 | < .001 | < .001 | < .001 |
| Monkey B | 8–14 Hz (α) | MD | 62 | < .001 | < .001 | < .001 |
| Monkey B | 14–30 Hz (β) | VP | 18 | < .001 | .27 | .02 |
| Monkey B | 14–30 Hz (β) | dPul | 144 | < .001 | < .001 | < .001 |
| Monkey B | 14–30 Hz (β) | MD | 62 | < .001 | < .001 | .02 |
| Monkey B | 30–50 Hz (low-γ) | VP | 18 | .02 | .005 | .21 |
| Monkey B | 30–50 Hz (low-γ) | dPul | 144 | < .001 | < .001 | .002 |
| Monkey B | 30–50 Hz (low-γ) | MD | 62 | .003 | < .001 | < .001 |
| Monkey B | 50–70 Hz (mid-γ) | VP | 18 | .84 | .40 | .31 |
| Monkey B | 50–70 Hz (mid-γ) | dPul | 144 | .26 | .23 | .17 |
| Monkey B | 50–70 Hz (mid-γ) | MD | 62 | < .001 | .02 | .86 |
| Monkey B | 70–120 Hz (high-γ) | VP | 18 | .71 | .81 | .85 |
| Monkey B | 70–120 Hz (high-γ) | dPul | 144 | .86 | .15 | .50 |
| Monkey B | 70–120 Hz (high-γ) | MD | 62 | .93 | .45 | .51 |
| Monkey M | 4–8 Hz (θ) | VP | 180 | < .001 | .02 | .48 |
| Monkey M | 4–8 Hz (θ) | dPul | 438 | < .001 | .84 | .44 |
| Monkey M | 4–8 Hz (θ) | MD | 154 | < .001 | .07 | < .001 |
| Monkey M | 8–14 Hz (α) | VP | 180 | < .001 | < .001 | .71 |
| Monkey M | 8–14 Hz (α) | dPul | 438 | .13 | .46 | < .001 |
| Monkey M | 8–14 Hz (α) | MD | 154 | .37 | .51 | .33 |
| Monkey M | 14–30 Hz (β) | VP | 180 | < .001 | < .001 | < .001 |
| Monkey M | 14–30 Hz (β) | dPul | 438 | < .001 | < .001 | < .001 |
| Monkey M | 14–30 Hz (β) | MD | 154 | .005 | .06 | .17 |
| Monkey M | 30–50 Hz (low-γ) | VP | 180 | .07 | < .001 | < .001 |
| Monkey M | 30–50 Hz (low-γ) | dPul | 438 | < .001 | < .001 | .54 |
| Monkey M | 30–50 Hz (low-γ) | MD | 154 | < .001 | < .001 | .005 |
| Monkey M | 50–70 Hz (mid-γ) | VP | 180 | .45 | < .001 | .51 |
| Monkey M | 50–70 Hz (mid-γ) | dPul | 438 | .25 | .99 | .52 |
| Monkey M | 50–70 Hz (mid-γ) | MD | 154 | .46 | .44 | .11 |
| Monkey M | 70–120 Hz (high-γ) | VP | 180 | .87 | .28 | < .001 |
| Monkey M | 70–120 Hz (high-γ) | dPul | 438 | .11 | .58 | .31 |
| Monkey M | 70–120 Hz (high-γ) | MD | 154 | .03 | .32 | < .001 |

Panel C. Planned Wilcoxon signed-rank tests (Post-R vs Pre-R).

| Monkey | Band | Target | Condition | n | n ($\Delta > 0$) | n ($\Delta < 0$) | n (tie) | Mdn Pre-R | Mdn Post-R | Mdn $\Delta$ | M Pre-R | M Post-R | % increased | W | Z | p | r | FDR q | FDR sig. |
|---|---|---|---|---|---|---|---|---|---|---|---|---|---|---|---|---|---|---|---|
| Monkey B | 4–8 Hz ($\theta$) | VP | Rest | 18 | 15 | 3 | 0 | 4.37 | 9.24 | 5.97 | 5.60 | 13.61 | 83.3 | 6 | 3.46 | < .001 | 0.82 | < .001 | Yes |
| Monkey B | 4–8 Hz ($\theta$) | VP | Task | 18 | 18 | 0 | 0 | 7.82 | 26.24 | 12.74 | 11.18 | 26.79 | 100.0 | 0 | 3.72 | < .001 | 0.88 | < .001 | Yes |
| Monkey B | 4–8 Hz ($\theta$) | dPul | Rest | 144 | 128 | 16 | 0 | 3.66 | 9.07 | 6.58 | 7.69 | 16.17 | 88.9 | 407 | 9.60 | < .001 | 0.80 | < .001 | Yes |
| Monkey B | 4–8 Hz ($\theta$) | dPul | Task | 144 | 140 | 4 | 0 | 6.16 | 19.70 | 12.22 | 12.70 | 31.34 | 97.2 | 72 | 10.27 | < .001 | 0.86 | < .001 | Yes |
| Monkey B | 4–8 Hz ($\theta$) | MD | Rest | 62 | 56 | 6 | 0 | 4.66 | 16.58 | 11.64 | 8.05 | 21.30 | 90.3 | 60 | 6.43 | < .001 | 0.82 | < .001 | Yes |
| Monkey B | 4–8 Hz ($\theta$) | MD | Task | 62 | 56 | 6 | 0 | 6.02 | 22.70 | 15.95 | 12.14 | 33.82 | 90.3 | 29 | 6.64 | < .001 | 0.84 | < .001 | Yes |
| Monkey B | 8–14 Hz ($\alpha$) | VP | Rest | 18 | 15 | 3 | 0 | 0.24 | 3.46 | 2.73 | 0.59 | 3.40 | 83.3 | 7 | 3.42 | < .001 | 0.81 | < .001 | Yes |
| Monkey B | 8–14 Hz ($\alpha$) | VP | Task | 18 | 13 | 5 | 0 | 1.67 | 5.61 | 4.31 | 1.85 | 6.19 | 72.2 | 23 | 2.72 | .005 | 0.64 | .007 | Yes |
| Monkey B | 8–14 Hz ($\alpha$) | dPul | Rest | 144 | 121 | 23 | 0 | 0.36 | 2.03 | 2.22 | 0.95 | 4.98 | 84.0 | 623 | 9.17 | < .001 | 0.76 | < .001 | Yes |
| Monkey B | 8–14 Hz ($\alpha$) | dPul | Task | 144 | 118 | 26 | 0 | 1.25 | 4.15 | 3.18 | 2.11 | 9.51 | 81.9 | 736 | 8.94 | < .001 | 0.75 | < .001 | Yes |
| Monkey B | 8–14 Hz ($\alpha$) | MD | Rest | 62 | 52 | 10 | 0 | 0.86 | 3.76 | 3.70 | 1.57 | 7.90 | 83.9 | 152 | 5.78 | < .001 | 0.73 | < .001 | Yes |
| Monkey B | 8–14 Hz ($\alpha$) | MD | Task | 62 | 54 | 8 | 0 | 1.52 | 5.17 | 3.98 | 2.32 | 12.88 | 87.1 | 100 | 6.15 | < .001 | 0.78 | < .001 | Yes |
| Monkey B | 14–30 Hz ($\beta$) | VP | Rest | 18 | 17 | 1 | 0 | 0.76 | 3.00 | 2.08 | 0.74 | 2.99 | 94.4 | 5 | 3.51 | < .001 | 0.83 | < .001 | Yes |
| Monkey B | 14–30 Hz ($\beta$) | VP | Task | 18 | 18 | 0 | 0 | 0.19 | 3.62 | 3.09 | 0.38 | 4.49 | 100.0 | 0 | 3.72 | < .001 | 0.88 | < .001 | Yes |
| Monkey B | 14–30 Hz ($\beta$) | dPul | Rest | 144 | 110 | 34 | 0 | 0.38 | 1.35 | 1.07 | 0.51 | 2.05 | 76.4 | 1650 | 7.12 | < .001 | 0.59 | < .001 | Yes |
| Monkey B | 14–30 Hz ($\beta$) | dPul | Task | 144 | 119 | 25 | 0 | 0.53 | 2.54 | 1.88 | 0.64 | 3.84 | 82.6 | 888 | 8.64 | < .001 | 0.72 | < .001 | Yes |
| Monkey B | 14–30 Hz ($\beta$) | MD | Rest | 62 | 52 | 10 | 0 | 0.06 | 1.45 | 1.35 | 0.31 | 3.18 | 83.9 | 192 | 5.50 | < .001 | 0.70 | < .001 | Yes |
| Monkey B | 14–30 Hz ($\beta$) | MD | Task | 62 | 45 | 17 | 0 | 0.42 | 1.94 | 1.52 | 0.68 | 4.82 | 72.6 | 278 | 4.90 | < .001 | 0.62 | < .001 | Yes |

### Table A7, Panel C (continued)

| Monkey | Band | Target | Condition | n | n (Δ > 0) | n (Δ < 0) | n (tie) | Mdn Pre-R | Mdn Post-R | Mdn Δ | M Pre-R | M Post-R | % increased | W | Z | p | r | FDR q | FDR sig. |
|---|---|---|---|---|---|---|---|---|---|---|---|---|---|---|---|---|---|---|---|
| Monkey B | 30–50 Hz (low-γ) | VP | Rest | 18 | 7 | 11 | 0 | 0.21 | 0.24 | -0.20 | 0.29 | 0.75 | 38.9 | 85 | -0.02 | 1.00 | -0.01 | 1.00 | No |
| Monkey B | 30–50 Hz (low-γ) | VP | Task | 18 | 12 | 6 | 0 | 0.77 | 1.72 | 1.05 | 0.64 | 2.05 | 66.7 | 38 | 2.07 | .04 | 0.49 | .06 | No |
| Monkey B | 30–50 Hz (low-γ) | dPul | Rest | 144 | 83 | 61 | 0 | 0.07 | 0.18 | 0.22 | 0.09 | 0.45 | 57.6 | 3853 | 2.73 | .006 | 0.23 | .01 | Yes |
| Monkey B | 30–50 Hz (low-γ) | dPul | Task | 144 | 88 | 56 | 0 | 0.30 | 0.73 | 0.46 | 0.40 | 1.31 | 61.1 | 3177 | 4.07 | < .001 | 0.34 | < .001 | Yes |
| Monkey B | 30–50 Hz (low-γ) | MD | Rest | 62 | 32 | 30 | 0 | 0.32 | 0.26 | 0.03 | 0.42 | 0.71 | 51.6 | 932 | 0.31 | .76 | 0.04 | .82 | No |
| Monkey B | 30–50 Hz (low-γ) | MD | Task | 62 | 37 | 25 | 0 | 0.57 | 0.78 | 0.34 | 0.76 | 2.33 | 59.7 | 555 | 2.96 | .003 | 0.38 | .007 | Yes |
| Monkey B | 50–70 Hz (mid-γ) | VP | Rest | 18 | 7 | 11 | 0 | 0.02 | 0.00 | -0.06 | 0.26 | 0.15 | 38.9 | 75 | -0.46 | .67 | -0.11 | .82 | No |
| Monkey B | 50–70 Hz (mid-γ) | VP | Task | 18 | 11 | 7 | 0 | -0.15 | -0.01 | 0.09 | -0.00 | 0.17 | 61.1 | 68 | 0.76 | .47 | 0.18 | .80 | No |
| Monkey B | 50–70 Hz (mid-γ) | dPul | Rest | 144 | 76 | 68 | 0 | -0.03 | 0.02 | 0.03 | -0.00 | 0.01 | 52.8 | 5068 | 0.30 | .76 | 0.03 | .82 | No |
| Monkey B | 50–70 Hz (mid-γ) | dPul | Task | 144 | 67 | 77 | 0 | 0.02 | -0.06 | -0.07 | 0.13 | 0.01 | 46.5 | 4599 | -1.24 | .22 | -0.10 | .65 | No |
| Monkey B | 50–70 Hz (mid-γ) | MD | Rest | 62 | 21 | 41 | 0 | 0.15 | -0.18 | -0.32 | 0.13 | -0.14 | 33.9 | 522 | -3.19 | .001 | -0.40 | .02 | Yes |
| Monkey B | 50–70 Hz (mid-γ) | MD | Task | 62 | 22 | 40 | 0 | 0.32 | -0.14 | -0.29 | 0.33 | 0.03 | 35.5 | 614 | -2.54 | .01 | -0.32 | .07 | No |
| Monkey B | 70–120 Hz (high-γ) | VP | Rest | 18 | 11 | 7 | 0 | 0.13 | 0.00 | 0.06 | 0.10 | 0.12 | 61.1 | 81 | 0.20 | .87 | 0.05 | .87 | No |
| Monkey B | 70–120 Hz (high-γ) | VP | Task | 18 | 12 | 6 | 0 | 0.01 | 0.19 | 0.23 | 0.05 | 0.11 | 66.7 | 68 | 0.76 | .47 | 0.18 | .79 | No |
| Monkey B | 70–120 Hz (high-γ) | dPul | Rest | 144 | 69 | 75 | 0 | -0.10 | -0.10 | -0.02 | -0.04 | -0.06 | 47.9 | 4895 | -0.65 | .52 | -0.05 | .79 | No |
| Monkey B | 70–120 Hz (high-γ) | dPul | Task | 144 | 72 | 72 | 0 | -0.06 | -0.04 | 0.00 | -0.01 | 0.03 | 50.0 | 4984 | 0.47 | .64 | 0.04 | .79 | No |
| Monkey B | 70–120 Hz (high-γ) | MD | Rest | 62 | 31 | 31 | 0 | -0.09 | -0.03 | 0.04 | -0.03 | 0.01 | 50.0 | 919 | 0.40 | .69 | 0.05 | .79 | No |
| Monkey B | 70–120 Hz (high-γ) | MD | Task | 62 | 31 | 31 | 0 | -0.08 | -0.13 | -0.02 | -0.04 | -0.08 | 50.0 | 926 | -0.35 | .72 | -0.04 | .79 | No |

### Table A7, Panel C (continued)

| Monkey | Band | Target | Condition | n | n (Δ > 0) | n (Δ < 0) | n (tie) | Mdn Pre-R | Mdn Post-R | Mdn Δ | M Pre-R | M Post-R | % increased | W | Z | p | r | FDR q | FDR sig. |
|---|---|---|---|---|---|---|---|---|---|---|---|---|---|---|---|---|---|---|---|
| Monkey M | 4–8 Hz (θ) | VP | Rest | 180 | 143 | 37 | 0 | 0.51 | 1.81 | 1.10 | 1.32 | 2.71 | 79.4 | 1617 | 9.33 | < .001 | 0.70 | < .001 | Yes |
| Monkey M | 4–8 Hz (θ) | VP | Task | 180 | 124 | 56 | 0 | 0.90 | 1.24 | 0.84 | 1.10 | 2.36 | 68.9 | 3219 | 7.04 | < .001 | 0.52 | < .001 | Yes |
| Monkey M | 4–8 Hz (θ) | dPul | Rest | 438 | 356 | 82 | 0 | 0.59 | 2.42 | 1.82 | 1.03 | 3.10 | 81.3 | 13080 | 13.20 | < .001 | 0.63 | < .001 | Yes |
| Monkey M | 4–8 Hz (θ) | dPul | Task | 438 | 369 | 69 | 0 | 0.03 | 1.93 | 1.58 | 0.99 | 3.18 | 84.2 | 6582 | 15.65 | < .001 | 0.75 | < .001 | Yes |
| Monkey M | 4–8 Hz (θ) | MD | Rest | 154 | 121 | 33 | 0 | 0.31 | 2.05 | 2.10 | 0.57 | 2.76 | 78.6 | 1346 | 8.34 | < .001 | 0.67 | < .001 | Yes |
| Monkey M | 4–8 Hz (θ) | MD | Task | 154 | 89 | 65 | 0 | 1.26 | 1.56 | 0.19 | 1.73 | 2.11 | 57.8 | 4541 | 2.57 | .01 | 0.21 | .01 | Yes |
| Monkey M | 8–14 Hz (α) | VP | Rest | 180 | 88 | 92 | 0 | 0.50 | 0.87 | -0.12 | 0.60 | 1.17 | 48.9 | 7409 | 1.05 | .29 | 0.08 | .32 | No |
| Monkey M | 8–14 Hz (α) | VP | Task | 180 | 111 | 69 | 0 | -0.19 | 0.26 | 0.35 | 0.02 | 0.53 | 61.7 | 4537 | 5.15 | < .001 | 0.38 | < .001 | Yes |
| Monkey M | 8–14 Hz (α) | dPul | Rest | 438 | 232 | 206 | 0 | 0.02 | 0.21 | 0.10 | 0.25 | 0.58 | 53.0 | 39962 | 3.06 | .002 | 0.15 | .004 | Yes |
| Monkey M | 8–14 Hz (α) | dPul | Task | 438 | 200 | 238 | 0 | 0.32 | -0.18 | -0.15 | 0.45 | 0.32 | 45.7 | 41055 | -2.65 | .008 | -0.13 | .01 | Yes |
| Monkey M | 8–14 Hz (α) | MD | Rest | 154 | 69 | 85 | 0 | -0.09 | -0.19 | -0.08 | 0.05 | 0.05 | 44.8 | 5647 | -0.58 | .56 | -0.05 | .56 | No |
| Monkey M | 8–14 Hz (α) | MD | Task | 154 | 71 | 83 | 0 | -0.06 | -0.34 | -0.12 | 0.16 | 0.08 | 46.1 | 5185 | -1.41 | .16 | -0.11 | .19 | No |
| Monkey M | 14–30 Hz (β) | VP | Rest | 180 | 126 | 54 | 0 | 0.42 | 0.82 | 0.70 | 0.39 | 1.39 | 70.0 | 3435 | 6.73 | < .001 | 0.50 | < .001 | Yes |
| Monkey M | 14–30 Hz (β) | VP | Task | 180 | 122 | 58 | 0 | 0.12 | 0.56 | 0.61 | 0.25 | 0.70 | 67.8 | 5188 | 4.22 | < .001 | 0.31 | < .001 | Yes |
| Monkey M | 14–30 Hz (β) | dPul | Rest | 438 | 274 | 164 | 0 | 0.53 | 0.84 | 0.33 | 0.54 | 1.07 | 62.6 | 29302 | 7.08 | < .001 | 0.34 | < .001 | Yes |
| Monkey M | 14–30 Hz (β) | dPul | Task | 438 | 211 | 227 | 0 | 0.11 | 0.17 | -0.02 | 0.21 | 0.37 | 48.2 | 43248 | 1.82 | .07 | 0.09 | .07 | No |
| Monkey M | 14–30 Hz (β) | MD | Rest | 154 | 102 | 52 | 0 | -0.26 | 0.18 | 0.44 | -0.06 | 0.27 | 66.2 | 4114 | 3.34 | < .001 | 0.27 | < .001 | Yes |
| Monkey M | 14–30 Hz (β) | MD | Task | 154 | 95 | 59 | 0 | 0.01 | 0.11 | 0.41 | 0.12 | 0.31 | 61.7 | 4743 | 2.21 | .03 | 0.18 | .03 | Yes |

### Table A7, Panel C (continued)

| Monkey | Band | Target | Condition | n | n (Δ > 0) | n (Δ < 0) | n (tie) | Mdn Pre-R | Mdn Post-R | Mdn Δ | M Pre-R | M Post-R | % increased | W | Z | p | r | FDR q | FDR sig. |
|---|---|---|---|---|---|---|---|---|---|---|---|---|---|---|---|---|---|---|---|
| Monkey M | 30–50 Hz (low-γ) | VP | Rest | 180 | 103 | 77 | 0 | 0.45 | 0.67 | 0.19 | 0.52 | 1.03 | 57.2 | 6218 | 2.75 | .006 | 0.21 | .01 | Yes |
| Monkey M | 30–50 Hz (low-γ) | VP | Task | 180 | 77 | 103 | 0 | 0.30 | 0.09 | -0.16 | 0.43 | 0.34 | 42.8 | 7115 | -1.47 | .14 | -0.11 | .17 | No |
| Monkey M | 30–50 Hz (low-γ) | dPul | Rest | 438 | 178 | 260 | 0 | 0.47 | 0.21 | -0.26 | 0.54 | 0.37 | 40.6 | 37532 | -3.98 | < .001 | -0.19 | < .001 | Yes |
| Monkey M | 30–50 Hz (low-γ) | dPul | Task | 438 | 193 | 245 | 0 | 0.28 | 0.18 | -0.13 | 0.38 | 0.25 | 44.1 | 39653 | -3.18 | .001 | -0.15 | .004 | Yes |
| Monkey M | 30–50 Hz (low-γ) | MD | Rest | 154 | 94 | 60 | 0 | 0.14 | 0.58 | 0.28 | 0.17 | 0.60 | 61.0 | 3801 | 3.91 | < .001 | 0.31 | < .001 | Yes |
| Monkey M | 30–50 Hz (low-γ) | MD | Task | 154 | 82 | 72 | 0 | -0.03 | 0.14 | 0.06 | 0.02 | 0.13 | 53.2 | 5134 | 1.50 | .13 | 0.12 | .17 | No |
| Monkey M | 50–70 Hz (mid-γ) | VP | Rest | 180 | 86 | 94 | 0 | 0.22 | 0.04 | -0.08 | 0.18 | 0.12 | 47.8 | 7446 | -1.00 | .32 | -0.07 | .76 | No |
| Monkey M | 50–70 Hz (mid-γ) | VP | Task | 180 | 90 | 90 | 0 | -0.18 | -0.08 | -0.02 | -0.07 | -0.07 | 50.0 | 7938 | -0.30 | .77 | -0.02 | .82 | No |
| Monkey M | 50–70 Hz (mid-γ) | dPul | Rest | 438 | 209 | 229 | 0 | 0.05 | 0.05 | -0.07 | 0.15 | 0.10 | 47.7 | 45743 | -0.88 | .38 | -0.04 | .76 | No |
| Monkey M | 50–70 Hz (mid-γ) | dPul | Task | 438 | 226 | 212 | 0 | 0.01 | 0.02 | 0.03 | 0.13 | 0.12 | 51.6 | 47402 | -0.25 | .80 | -0.01 | .82 | No |
| Monkey M | 50–70 Hz (mid-γ) | MD | Rest | 154 | 67 | 87 | 0 | 0.09 | -0.06 | -0.14 | 0.12 | -0.01 | 43.5 | 4777 | -2.15 | .03 | -0.17 | .13 | No |
| Monkey M | 50–70 Hz (mid-γ) | MD | Task | 154 | 75 | 79 | 0 | 0.03 | 0.03 | -0.03 | 0.07 | 0.12 | 48.7 | 5844 | 0.22 | .82 | 0.02 | .82 | No |
| Monkey M | 70–120 Hz (high-γ) | VP | Rest | 180 | 77 | 103 | 0 | -0.06 | -0.10 | -0.12 | 0.03 | -0.09 | 42.8 | 6622 | -2.18 | .03 | -0.16 | .12 | No |
| Monkey M | 70–120 Hz (high-γ) | VP | Task | 180 | 101 | 79 | 0 | -0.17 | -0.06 | 0.11 | -0.13 | -0.00 | 56.1 | 6619 | 2.18 | .03 | 0.16 | .12 | No |
| Monkey M | 70–120 Hz (high-γ) | dPul | Rest | 438 | 226 | 212 | 0 | -0.05 | 0.02 | 0.05 | 0.01 | 0.02 | 51.6 | 46862 | 0.46 | .65 | 0.02 | .79 | No |

| Monkey | Band | Target | Condition | n | n ($\Delta > 0$) | n ($\Delta < 0$) | n (tie) | Mdn Pre-R | Mdn Post-R | Mdn $\Delta$ | M Pre-R | M Post-R | % increased | W | Z | p | r | FDR q | FDR sig. |
| --- | --- | --- | --- | --- | --- | --- | --- | --- | --- | --- | --- | --- | --- | --- | --- | --- | --- | --- | --- |
| Monkey M | 70–120 Hz (high-$\gamma$) | dPul | Task | 438 | 226 | 212 | 0 | -0.04 | 0.02 | 0.02 | -0.00 | 0.06 | 51.6 | 43332 | 1.79 | .07 | 0.09 | .22 | No |
| Monkey M | 70–120 Hz (high-$\gamma$) | MD | Rest | 154 | 99 | 55 | 0 | -0.20 | 0.01 | 0.24 | -0.17 | 0.07 | 64.3 | 3892 | 3.74 | $< .001$ | 0.30 | .002 | Yes |
| Monkey M | 70–120 Hz (high-$\gamma$) | MD | Task | 154 | 76 | 78 | 0 | 0.03 | -0.06 | -0.03 | 0.02 | -0.04 | 49.4 | 5456 | -0.92 | .36 | -0.07 | .79 | No |

*Note. Same hierarchy and FDR structure as Table A5, applied to surrogate-normalized band-limited ITPC (Gaussian GEE Wald $\chi^2(1)$; epoch effect averaged across Rest and Task).*

**Table A8. Band-limited LFP ITPC modulation latency.**

Panel A. Significantly modulated sites by nucleus and condition (n and median latency).

| Monkey | Band | Nucleus | Rest n | Rest Mdn (ms) | Task n | Task Mdn (ms) |
|---|---|---|---|---|---|---|
| Monkey B | 4–8 Hz (θ) | VP | 18 | 140 | 18 | 130 |
| Monkey B | 4–8 Hz (θ) | dPul | 131 | 160 | 142 | 150 |
| Monkey B | 4–8 Hz (θ) | MD | 61 | 150 | 60 | 150 |
| Monkey B | 8–14 Hz (α) | VP | 12 | 105 | 14 | 110 |
| Monkey B | 8–14 Hz (α) | dPul | 76 | 115 | 100 | 110 |
| Monkey B | 8–14 Hz (α) | MD | 46 | 100 | 47 | 120 |
| Monkey B | 14–30 Hz (β) | VP | 16 | 140 | 16 | 130 |
| Monkey B | 14–30 Hz (β) | dPul | 86 | 90 | 107 | 100 |
| Monkey B | 14–30 Hz (β) | MD | 42 | 90 | 49 | 90 |
| Monkey B | 30–50 Hz (low-γ) | VP | 6 | 100 | 17 | 140 |
| Monkey B | 30–50 Hz (low-γ) | dPul | 38 | 85 | 70 | 80 |
| Monkey B | 30–50 Hz (low-γ) | MD | 23 | 70 | 42 | 70 |
| Monkey B | 50–70 Hz (mid-γ) | VP | 2 | 35 | 4 | 85 |
| Monkey B | 50–70 Hz (mid-γ) | dPul | 6 | 50 | 15 | 80 |
| Monkey B | 50–70 Hz (mid-γ) | MD | 1 | 250 | 9 | 70 |
| Monkey B | 70–120 Hz (high-γ) | VP | 2 | 205 | 0 | — |
| Monkey B | 70–120 Hz (high-γ) | dPul | 5 | 180 | 6 | 105 |
| Monkey B | 70–120 Hz (high-γ) | MD | 3 | 200 | 0 | — |
| Monkey M | 4–8 Hz (θ) | VP | 82 | 170 | 79 | 190 |
| Monkey M | 4–8 Hz (θ) | dPul | 241 | 150 | 238 | 190 |
| Monkey M | 4–8 Hz (θ) | MD | 91 | 230 | 70 | 205 |
| Monkey M | 8–14 Hz (α) | VP | 46 | 130 | 30 | 95 |
| Monkey M | 8–14 Hz (α) | dPul | 92 | 80 | 56 | 80 |
| Monkey M | 8–14 Hz (α) | MD | 4 | 165 | 11 | 100 |
| Monkey M | 14–30 Hz (β) | VP | 88 | 100 | 55 | 100 |
| Monkey M | 14–30 Hz (β) | dPul | 168 | 90 | 89 | 80 |
| Monkey M | 14–30 Hz (β) | MD | 14 | 65 | 15 | 160 |
| Monkey M | 30–50 Hz (low-γ) | VP | 94 | 70 | 49 | 40 |
| Monkey M | 30–50 Hz (low-γ) | dPul | 168 | 20 | 146 | 35 |
| Monkey M | 30–50 Hz (low-γ) | MD | 58 | 55 | 31 | 80 |
| Monkey M | 50–70 Hz (mid-γ) | VP | 5 | 70 | 5 | 30 |
| Monkey M | 50–70 Hz (mid-γ) | dPul | 19 | 120 | 50 | 80 |
| Monkey M | 50–70 Hz (mid-γ) | MD | 1 | 170 | 9 | 110 |
| Monkey M | 70–120 Hz (high-γ) | VP | 4 | 90 | 5 | 170 |
| Monkey M | 70–120 Hz (high-γ) | dPul | 20 | 130 | 17 | 150 |
| Monkey M | 70–120 Hz (high-γ) | MD | 3 | 130 | 10 | 150 |

Panel B. Cross-band summary (nuclei-pooled medians).

| Band | n | Monkey B Rest Mdn (n) | Monkey B Task Mdn (n) | Monkey M Rest Mdn (n) | Monkey M Task Mdn (n) | Omnibus notes |
|---|---|---|---|---|---|---|
| 4–8 Hz (θ) | 1231 | 150 (n=210) | 150 (n=220) | 170 (n=414) | 190 (n=387) | Monkey B: ns; Monkey M: Nucleus+Condition+Nucleus × Condition |
| 8–14 Hz (α) | 534 | 110 (n=134) | 110 (n=161) | 90 (n=142) | 90 (n=97) | Monkey B: ns; Monkey M: Nucleus+Nucleus × Condition |
| 14–30 Hz (β) | 745 | 90 (n=144) | 90 (n=172) | 90 (n=270) | 100 (n=159) | Monkey B: Nucleus; Monkey M: Nucleus+Nucleus × Condition |
| 30–50 Hz (low-γ) | 742 | 80 (n=67) | 80 (n=129) | 40 (n=320) | 50 (n=226) | Monkey B: Nucleus; Monkey M: Nucleus |
| 50–70 Hz (mid-γ) | 126 | 50 (n=9) | 70 (n=28) | 120 (n=25) | 80 (n=64) | Monkey B: ns; Monkey M: Condition |
| 70–120 Hz (high-γ) | 75 | 180 (n=10) | 105 (n=6) | 130 (n=27) | 160 (n=32) | Monkey B: skipped (n=16); Monkey M: ns |

#### Panel C. OLS Type II ANOVA.

| Band | Monkey | Effect | n | df1 | df2 | F | p |
|---|---|---|---|---|---|---|---|
| 4–8 Hz (θ) | Monkey B | Condition | 430 | 1 | 424 | 0.07 | .79 |
| 4–8 Hz (θ) | Monkey B | Nucleus | 430 | 2 | 424 | 0.23 | .79 |
| 4–8 Hz (θ) | Monkey B | Nucleus × Condition | 430 | 2 | 424 | 0.49 | .62 |
| 4–8 Hz (θ) | Monkey M | Condition | 801 | 1 | 795 | 8.37 | .004 |
| 4–8 Hz (θ) | Monkey M | Nucleus | 801 | 2 | 795 | 27.92 | < .001 |
| 4–8 Hz (θ) | Monkey M | Nucleus × Condition | 801 | 2 | 795 | 17.96 | < .001 |
| 8–14 Hz (α) | Monkey B | Condition | 295 | 1 | 289 | 0.04 | .85 |
| 8–14 Hz (α) | Monkey B | Nucleus | 295 | 2 | 289 | 0.37 | .69 |
| 8–14 Hz (α) | Monkey B | Nucleus × Condition | 295 | 2 | 289 | 2.90 | .06 |
| 8–14 Hz (α) | Monkey M | Condition | 239 | 1 | 233 | 3.26 | .07 |
| 8–14 Hz (α) | Monkey M | Nucleus | 239 | 2 | 233 | 9.52 | < .001 |
| 8–14 Hz (α) | Monkey M | Nucleus × Condition | 239 | 2 | 233 | 3.92 | .02 |
| 14–30 Hz (β) | Monkey B | Condition | 316 | 1 | 310 | 0.04 | .83 |
| 14–30 Hz (β) | Monkey B | Nucleus | 316 | 2 | 310 | 12.82 | < .001 |
| 14–30 Hz (β) | Monkey B | Nucleus × Condition | 316 | 2 | 310 | 0.45 | .64 |
| 14–30 Hz (β) | Monkey M | Condition | 429 | 1 | 423 | 1.25 | .26 |
| 14–30 Hz (β) | Monkey M | Nucleus | 429 | 2 | 423 | 3.37 | .04 |
| 14–30 Hz (β) | Monkey M | Nucleus × Condition | 429 | 2 | 423 | 5.91 | .003 |
| 30–50 Hz (low-γ) | Monkey B | Condition | 196 | 1 | 190 | 0.16 | .69 |
| 30–50 Hz (low-γ) | Monkey B | Nucleus | 196 | 2 | 190 | 5.37 | .005 |
| 30–50 Hz (low-γ) | Monkey B | Nucleus × Condition | 196 | 2 | 190 | 0.80 | .45 |
| 30–50 Hz (low-γ) | Monkey M | Condition | 546 | 1 | 540 | 0.01 | .93 |
| 30–50 Hz (low-γ) | Monkey M | Nucleus | 546 | 2 | 540 | 19.91 | < .001 |
| 30–50 Hz (low-γ) | Monkey M | Nucleus × Condition | 546 | 2 | 540 | 0.04 | .97 |
| 50–70 Hz (mid-γ) | Monkey B | Condition | 37 | 1 | 31 | 0.51 | .48 |
| 50–70 Hz (mid-γ) | Monkey B | Nucleus | 37 | 2 | 31 | 0.32 | .73 |
| 50–70 Hz (mid-γ) | Monkey B | Nucleus × Condition | 37 | 2 | 31 | 3.08 | .06 |
| 50–70 Hz (mid-γ) | Monkey M | Condition | 89 | 1 | 83 | 7.53 | .007 |
| 50–70 Hz (mid-γ) | Monkey M | Nucleus | 89 | 2 | 83 | 1.74 | .18 |
| 50–70 Hz (mid-γ) | Monkey M | Nucleus × Condition | 89 | 2 | 83 | 0.43 | .65 |
| 70–120 Hz (high-γ) | Monkey B | Skipped | 16 | — | — | — | — |
| 70–120 Hz (high-γ) | Monkey M | Condition | 59 | 1 | 53 | 1.86 | .18 |
| 70–120 Hz (high-γ) | Monkey M | Nucleus | 59 | 2 | 53 | 0.07 | .93 |
| 70–120 Hz (high-γ) | Monkey M | Nucleus × Condition | 59 | 2 | 53 | 0.84 | .44 |

Panel D. Permutation Type II ANOVA (10,000 permutations).

| Band | Monkey | Effect | F | Permutation p |
| --- | --- | --- | --- | --- |
| 4–8 Hz (θ) | Monkey B | Condition | 0.07 | .79 |
| 4–8 Hz (θ) | Monkey B | Nucleus | 0.23 | .79 |
| 4–8 Hz (θ) | Monkey B | Nucleus × Condition | 0.49 | .61 |
| 4–8 Hz (θ) | Monkey M | Condition | 8.37 | .004 |
| 4–8 Hz (θ) | Monkey M | Nucleus | 27.92 | < .001 |
| 4–8 Hz (θ) | Monkey M | Nucleus × Condition | 17.96 | < .001 |
| 8–14 Hz (α) | Monkey B | Condition | 0.04 | .85 |
| 8–14 Hz (α) | Monkey B | Nucleus | 0.37 | .68 |
| 8–14 Hz (α) | Monkey B | Nucleus × Condition | 2.90 | .06 |
| 8–14 Hz (α) | Monkey M | Condition | 3.26 | .07 |
| 8–14 Hz (α) | Monkey M | Nucleus | 9.52 | < .001 |
| 8–14 Hz (α) | Monkey M | Nucleus × Condition | 3.92 | .02 |
| 14–30 Hz (β) | Monkey B | Condition | 0.04 | .82 |
| 14–30 Hz (β) | Monkey B | Nucleus | 12.82 | < .001 |
| 14–30 Hz (β) | Monkey B | Nucleus × Condition | 0.45 | .64 |
| 14–30 Hz (β) | Monkey M | Condition | 1.25 | .27 |
| 14–30 Hz (β) | Monkey M | Nucleus | 3.37 | .03 |
| 14–30 Hz (β) | Monkey M | Nucleus × Condition | 5.91 | .002 |
| 30–50 Hz (low-γ) | Monkey B | Condition | 0.16 | .69 |
| 30–50 Hz (low-γ) | Monkey B | Nucleus | 5.37 | .006 |
| 30–50 Hz (low-γ) | Monkey B | Nucleus × Condition | 0.80 | .46 |
| 30–50 Hz (low-γ) | Monkey M | Condition | 0.01 | .93 |
| 30–50 Hz (low-γ) | Monkey M | Nucleus | 19.91 | < .001 |
| 30–50 Hz (low-γ) | Monkey M | Nucleus × Condition | 0.04 | .96 |
| 50–70 Hz (mid-γ) | Monkey B | Condition | 0.51 | .48 |
| 50–70 Hz (mid-γ) | Monkey B | Nucleus | 0.32 | .73 |
| 50–70 Hz (mid-γ) | Monkey B | Nucleus × Condition | 3.08 | .05 |
| 50–70 Hz (mid-γ) | Monkey M | Condition | 7.53 | .009 |
| 50–70 Hz (mid-γ) | Monkey M | Nucleus | 1.74 | .19 |
| 50–70 Hz (mid-γ) | Monkey M | Nucleus × Condition | 0.43 | .66 |
| 70–120 Hz (high-γ) | Monkey B | Skipped | — | — |
| 70–120 Hz (high-γ) | Monkey M | Condition | 1.86 | .18 |
| 70–120 Hz (high-γ) | Monkey M | Nucleus | 0.07 | .93 |
| 70–120 Hz (high-γ) | Monkey M | Nucleus × Condition | 0.84 | .43 |

Panel E. Gaussian GEE equal-weight marginal tests (site cluster).

| Band | Monkey | n | Nucleus $\chi^2$ | Nucleus df | Nucleus p | Condition $\chi^2$ | Condition df | Condition p | Note |
|---|---|---|---|---|---|---|---|---|---|
| 4–8 Hz (θ) | Monkey B | 430 | 0.42 | 2 | .81 | 0.04 | 1 | .84 | |
| 4–8 Hz (θ) | Monkey M | 801 | 30.84 | 2 | < .001 | 0.16 | 1 | .69 | |
| 8–14 Hz (α) | Monkey B | 295 | 0.70 | 2 | .71 | 0.41 | 1 | .52 | |
| 8–14 Hz (α) | Monkey M | 239 | 16.34 | 2 | < .001 | 0.71 | 1 | .40 | |
| 14–30 Hz (β) | Monkey B | 316 | 17.11 | 2 | < .001 | 0.98 | 1 | .32 | |
| 14–30 Hz (β) | Monkey M | 429 | 11.88 | 2 | .003 | 63.69 | 1 | < .001 | |
| 30–50 Hz (low-γ) | Monkey B | 196 | 9.55 | 2 | .008 | 0.63 | 1 | .43 | |
| 30–50 Hz (low-γ) | Monkey M | 546 | 29.64 | 2 | < .001 | 0.06 | 1 | .81 | |
| 50–70 Hz (mid-γ) | Monkey B | 37 | 20.67 | 2 | < .001 | 0.92 | 1 | .34 | |
| 50–70 Hz (mid-γ) | Monkey M | 89 | 22.00 | 2 | < .001 | 27.00 | 1 | < .001 | |
| 70–120 Hz (high-γ) | Monkey B | 16 | — | — | — | — | — | — | omitted VP, MD because that nucleus was missing from Rest or from Task |
| 70–120 Hz (high-γ) | Monkey M | 59 | 0.70 | 2 | .71 | 1.40 | 1 | .24 | |

*Note. Latency = time (ms relative to R-peak) of the maximum absolute test statistic within the largest significant cluster. Panel A: n is the number of significantly modulated sites in that monkey × band × nucleus × Rest/Task cell; Mdn is the median latency (ms). Panel B pools nuclei within monkey × band × condition. No pairwise follow-up contrasts were performed. OLS ANOVA reports* $F(df1, df2)$*. GEE Wald tests are equal-weight averages across the other factor and report* $\chi^2(df)$*. Omnibus models were not fitted for monkey × band combinations with too few latencies (see Methods). Monkey B, high-γ: VP and MD were each absent from one condition, leaving only dPul, so the ANOVA was not fit.*

**Table A9. lTPC modulation latency as a function of frequency.**

Panel A. Sample sizes by frequency band.

| Band | Included | n | % of latencies | B n | M n | Pooled Mdn (ms) |
|---|---|---|---|---|---|---|
| 4–8 Hz ($\theta$) | Primary | 1231 | 35.7 | 430 | 801 | 170 |
| 8–14 Hz ($\alpha$) | Primary | 534 | 15.5 | 295 | 239 | 100 |
| 14–30 Hz ($\beta$) | Primary | 745 | 21.6 | 316 | 429 | 90 |
| 30–50 Hz (low-$\gamma$) | Primary | 742 | 21.5 | 196 | 546 | 60 |
| 50–70 Hz (mid-$\gamma$) | Excluded | 126 | 3.6 | 37 | 89 | 80 |
| 70–120 Hz (high-$\gamma$) | Excluded | 75 | 2.2 | 16 | 59 | 150 |

Panel B. Gaussian GEE frequency slope (repeated latencies within recording site).

| Model | Monkey | Predictor | n | n sites | $\beta$ | SE | Wald $\chi^2$ | df | p | Perm. t | Perm. p |
|---|---|---|---|---|---|---|---|---|---|---|---|
| $\theta$–low-$\gamma$ (primary) | Monkey B | Band rank | 1237 | 224 | -23.2 | 1.8 | 164.86 | 1 | < .001 | -15.59 (1232) | < .001 |
| $\theta$–low-$\gamma$ (primary) | Monkey B | log10(f_center) | 1237 | 224 | -83.0 | 6.5 | 164.08 | 1 | < .001 | — | — |
| $\theta$–low-$\gamma$ (primary) | Monkey M | Band rank | 2015 | 696 | -34.3 | 1.2 | 763.52 | 1 | < .001 | -30.61 (2010) | < .001 |
| $\theta$–low-$\gamma$ (primary) | Monkey M | log10(f_center) | 2015 | 696 | -123.6 | 4.5 | 752.66 | 1 | < .001 | — | — |
| All six bands (sensitivity) | Monkey B | Band rank | 1290 | 224 | -17.9 | 1.8 | 99.36 | 1 | < .001 | — | — |
| All six bands (sensitivity) | Monkey M | Band rank | 2163 | 709 | -24.8 | 1.3 | 368.79 | 1 | < .001 | — | — |

Panel C. Within-site Spearman correlations ($\theta$–low-$\gamma$, $\geq 3$ bands).

| Monkey | n (site × condition) | n sites | M $\rho$ | Mdn $\rho$ | % $\rho < 0$ | Wilcoxon W | Wilcoxon p | Perm. p (mean $\rho$) |
|---|---|---|---|---|---|---|---|---|
| Monkey B | 277 | 179 | -0.40 | -0.50 | 71.5 | 6429.5 | < .001 | < .001 |
| Monkey M | 233 | 169 | -0.41 | -0.50 | 75.5 | 5017.0 | < .001 | < .001 |

*Note. Latency = time (ms relative to R-peak) of the maximum absolute test statistic within the largest significant cluster. Only significantly modulated sites contribute. Primary models are restricted to $\theta$–low-$\gamma$ (4–8 through 30–50 Hz) because mid-$\gamma$ and high-$\gamma$ together comprise <6% of latencies and are too sparse for a stable six-band slope. Gaussian GEE models estimate the frequency slope while allowing repeated band- and condition-specific latencies from the same recording site to be correlated (exchangeable working correlation; Rest/Task and nucleus as covariates). Wald tests of the slope are $\chi^2(1)$. Band rank = 1…4 ($\theta$, $\alpha$, $\beta$, low-$\gamma$) or 1…6 in the sensitivity model. Permutation p: within-site shuffle of band rank (OLS t; 10,000 permutations). Panel C: Spearman $\rho$(frequency, latency) within each site × condition with $\geq 3$ of the four primary bands; Wilcoxon signed-rank test of $\rho$ against 0 (one-sided, $\rho < 0$) and a within-site permutation test of the mean $\rho$. Within-site Spearman correlations (for sites with $\geq 3$ of the four bands) were predominantly negative (monkey B: Mdn $\rho = -0.50$, 72% negative, $n = 277$ site × condition pairs, Wilcoxon $W = 6429.5$, $p < .001$, permutation $p < .001$; monkey M: Mdn $\rho = -0.50$, 76% negative, $n = 233$, Wilcoxon $W = 5017.0$, $p < .001$, permutation $p < .001$).*

#### Table A10. Within-session association of band-limited ITPC and power.

| Monkey | Condition | Nucleus | Band | n sites | n sessions | n excluded sessions | r | p | q |
|---|---|---|---|---|---|---|---|---|---|
| Monkey B | Rest | VP | θ | 17 | 5 | 1 | 0.11 | .68 | .82 |
| Monkey B | Rest | VP | α | 17 | 5 | 1 | -0.12 | .62 | .77 |
| Monkey B | Rest | VP | β | 17 | 5 | 1 | 0.33 | .30 | .50 |
| Monkey B | Task | VP | θ | 17 | 5 | 1 | 0.64 | .12 | .26 |
| Monkey B | Task | VP | α | 17 | 5 | 1 | 0.14 | .54 | .70 |
| Monkey B | Task | VP | β | 17 | 5 | 1 | 0.10 | .24 | .47 |
| Monkey B | Rest | dPul | θ | 142 | 28 | 2 | **0.54** | < .001 | < .001 |
| Monkey B | Rest | dPul | α | 142 | 28 | 2 | 0.17 | .04 | .11 |
| Monkey B | Rest | dPul | β | 142 | 28 | 2 | -0.18 | .04 | .10 |
| Monkey B | Task | dPul | θ | 142 | 28 | 2 | **0.50** | < .001 | < .001 |
| Monkey B | Task | dPul | α | 142 | 28 | 2 | **0.28** | < .001 | < .001 |
| Monkey B | Task | dPul | β | 142 | 28 | 2 | 0.12 | .02 | .06 |
| Monkey B | Rest | MD | θ | 62 | 10 | 0 | 0.33 | .02 | .06 |
| Monkey B | Rest | MD | α | 62 | 10 | 0 | **0.41** | .001 | .006 |
| Monkey B | Rest | MD | β | 62 | 10 | 0 | -0.07 | .53 | .70 |
| Monkey B | Task | MD | θ | 62 | 10 | 0 | **0.61** | < .001 | < .001 |
| Monkey B | Task | MD | α | 62 | 10 | 0 | **0.64** | < .001 | .002 |
| Monkey B | Task | MD | β | 62 | 10 | 0 | -0.10 | .98 | .98 |
| Monkey M | Rest | VP | θ | 180 | 11 | 0 | -0.36 | .32 | .50 |
| Monkey M | Rest | VP | α | 180 | 11 | 0 | -0.08 | .75 | .86 |
| Monkey M | Rest | VP | β | 180 | 11 | 0 | -0.12 | .25 | .48 |
| Monkey M | Task | VP | θ | 180 | 11 | 0 | -0.20 | .54 | .70 |
| Monkey M | Task | VP | α | 180 | 11 | 0 | -0.15 | .48 | .69 |
| Monkey M | Task | VP | β | 180 | 11 | 0 | -0.16 | .30 | .50 |
| Monkey M | Rest | dPul | θ | 438 | 19 | 0 | 0.02 | .79 | .86 |
| Monkey M | Rest | dPul | α | 438 | 19 | 0 | 0.02 | .84 | .89 |
| Monkey M | Rest | dPul | β | 438 | 19 | 0 | 0.07 | .27 | .49 |
| Monkey M | Task | dPul | θ | 438 | 19 | 0 | **0.41** | < .001 | < .001 |
| Monkey M | Task | dPul | α | 438 | 19 | 0 | **-0.16** | .01 | .04 |
| Monkey M | Task | dPul | β | 438 | 19 | 0 | -0.11 | .07 | .16 |
| Monkey M | Rest | MD | θ | 154 | 5 | 0 | 0.01 | .89 | .91 |
| Monkey M | Rest | MD | α | 154 | 5 | 0 | 0.05 | .45 | .67 |
| Monkey M | Rest | MD | β | 154 | 5 | 0 | -0.12 | .11 | .25 |
| Monkey M | Task | MD | θ | 154 | 5 | 0 | **0.49** | < .001 | < .001 |
| Monkey M | Task | MD | α | 154 | 5 | 0 | **0.60** | < .001 | < .001 |
| Monkey M | Task | MD | β | 154 | 5 | 0 | 0.03 | .77 | .86 |

*Note. Each row is one monkey, condition, nucleus, and frequency band ($\theta$, 4–8 Hz; $\alpha$, 8–14 Hz; $\beta$, 14–30 Hz). ITPC is the observed inter-trial phase coherence minus its surrogate mean. Power is the observed power divided by its surrogate mean. Both are the site average over 100–200 ms after the R-peak. The value $r$ is a single Pearson correlation per row, computed across all included sites after subtracting the session mean of each measure. Sessions with at least two sites were included; n excluded sessions is the number of sessions with a single site; n sites and n sessions refer to the included sessions. The value $p$ is two-sided, from 10,000 reassignments of the power ratios across sites within each session, $p = (b + 1)/10,001$, where $b$ is the number of reassignments whose absolute correlation was at least as large as $|r|$; $q$ is the Benjamini–Hochberg false-discovery rate across the 36 tests. Bold $r$ marks $q < .05$. A positive $r$ indicates that, within sessions, sites with ITPC further above the surrogate mean had a higher power ratio.*
